# The B cell transcription factor OCT2 sustains CAR T cell function and durable tumor control

**DOI:** 10.64898/2026.12.23.776232

**Authors:** Jongwon Yoon, Jie Ern Sim, Matthew Shaw, Camilla Bove, Kwee Yong, Lydia Lee, Paul M. Maciocia

## Abstract

Chimeric antigen receptor (CAR) T cells can induce deep remissions in refractory B-cell malignancies, but poor persistence is a critical contributor to relapse. An in vivo CRISPR activation screen in immunocompetent mice identified OCT2, a B-cell transcription factor, as uniquely enriched at both peak expansion and long-term persistence. OCT2 co-expression improved leukemia, lymphoma and neuroblastoma control in vitro and in mice, without increasing toxic inflammatory cytokines. Responding mice controlled leukemia rechallenge at day 85 without re-infusion. RNA-sequencing showed enrichment of a program associated with highly potent progenitor-exhausted T cells. In patients, higher OCT2-induced program scores predicted later CAR T cell clonal re-detection, longer B-cell aplasia, and clinical response. OCT2 offers a potential solution to durable CAR-T which persist long-term in patients.

**One-sentence summary:** A B-cell transcription factor, OCT2, reprograms CAR T cells toward durable function and converts transient responses into lasting tumor control.

## Introduction

CD19-directed chimeric antigen receptor (CAR) T cells can induce deep remissions in patients with B-cell malignancies refractory to standard treatment. However, responses are often transient. In the ELIANA trial, 82% of children and young adults with relapsed or refractory B-cell acute lymphoblastic leukemia (B-ALL) treated with anti-CD19 CAR T cells achieved remission within 3 months, yet estimated relapse-free survival among responders was 52% at 3 years^1–2^. The most important cause of CAR T treatment failure in this and other B-ALL studies was the loss of functional CAR T cell persistence while tumor cells still express the target^3–5^. Early recovery of normal B cells, a marker of declining CD19-directed activity, is associated with relapse^6^. Loss of functional CAR T cell persistence has similarly been linked to relapse in large B-cell, follicular and mantle cell lymphoma, where relapse is predominantly CD19-positive^7–8^. Similarly, after BCMA-directed therapy in multiple myeloma, relapse usually occurs with the target still expressed^9–10^, and in solid tumors limited CAR T cell persistence constrains durable responses^11^. CAR T must not only be present but also functional, and a further mechanism of failure is loss of CAR T effector capacity due to exhaustion during repeated antigen exposure^12–13^.

Multiple strategies have been employed to sustain CAR T cell function, including cytokine support, lower-affinity antigen recognition, altered manufacturing conditions and targeted genome editing^11,13–19^. One promising engineering approach is the manipulation of transcription factors (TFs), as these offer a way to change expression of many genes at once. For example, increasing *FOXO1*, c-Jun or *BATF* expression can support memory, effector function or counter exhaustion^12,20–22^ in CAR T cells. However, these and other previous studies focused on known T cell regulators^23–25^, leaving open which other factors could sustain CAR T response after initial expansion.

We used an unbiased in vivo CRISPR activation (CRISPRa) screen to ask which of 1,610 transcription factors (TFs) sustains long-term CAR T cell efficacy in an immunocompetent syngeneic B-ALL model, reading out from peak expansion to late recovery.

The screen identified OCT2 (POU2F2) as enriched in murine CAR T cells from early expansion through to long-term persistence, and as the only TF selected at both time points. OCT2 is best known in B cells and is expressed at only low levels in T cells, so its selection here, over established T cell regulators, was unexpected. We tested the effects of OCT2 overexpression in human CAR T cells and showed sustained tumor control. Further, the OCT2 transcriptional program marked CAR T cell clones subsequently recovered in patients and was associated with durable response in independent datasets. To our knowledge, this is the first time an unbiased in vivo discovery screen, a defined mechanism and human clinical data have converged on one deployable factor that can extend the durability of CAR T cell responses.

## Results

### Selection beyond initial expansion

We introduced a pooled CRISPRa library (Synergistic Activation Mediator, SAM) targeting 1,610 TFs, with 5 designed single-guide RNAs (sgRNAs) per gene, into SAM mouse T cells expressing the 1D3-CD28ζ anti-CD19 CAR^26–27^. These cells were infused into immunocompetent mice bearing syngeneic E2A-PBX B-ALL (Fig. 1a,b). Two independent screens harvested blood, marrow and spleen at weeks 2 and 4 or weeks 4 and 8 after infusion. Gene rankings and guide trajectories were calculated relative to each screen’s pre-infusion input (Fig. 1a and Supplementary Fig. S1).

**Fig. 1.**
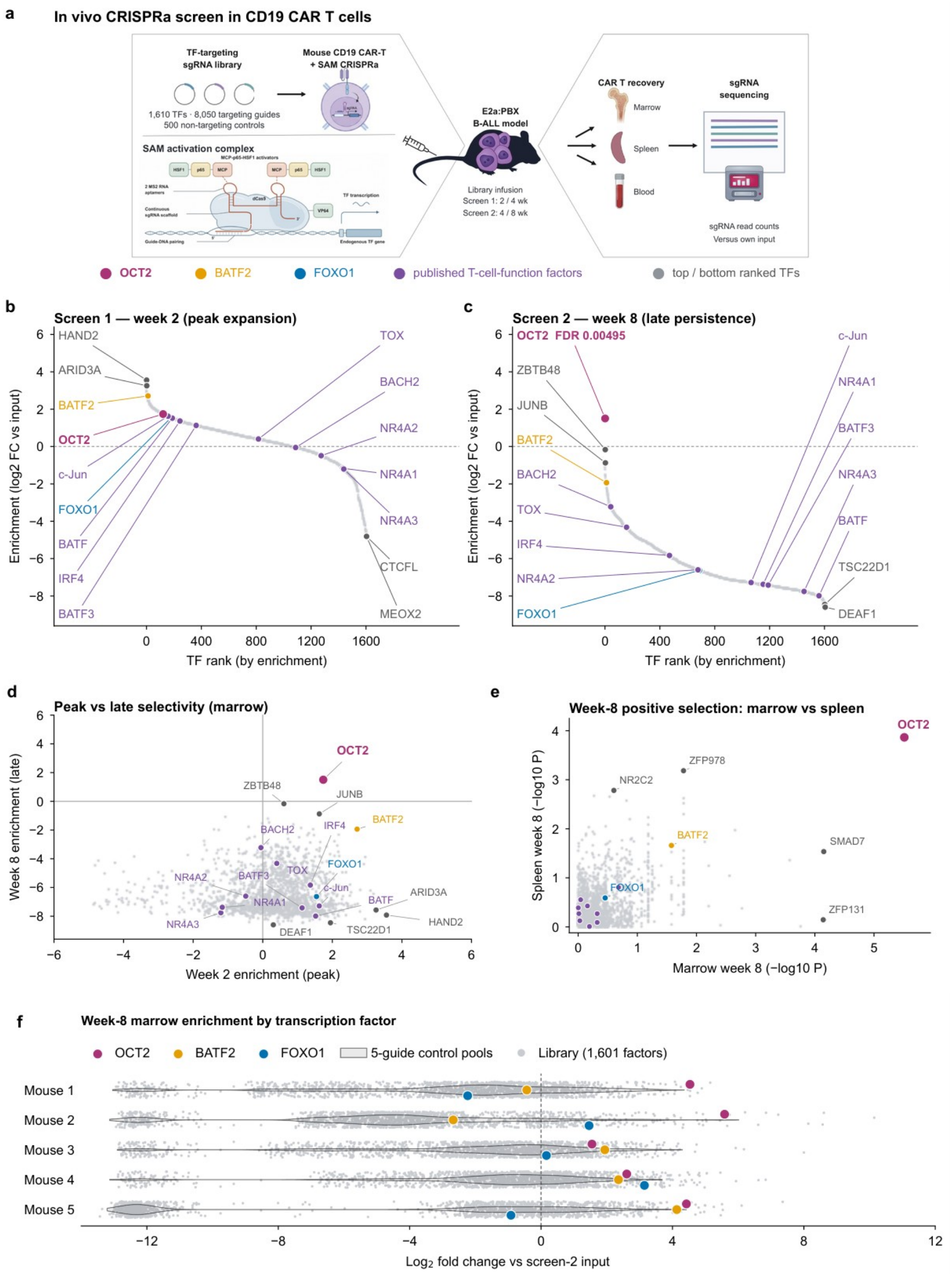
An immunocompetent in vivo CRISPR activation screen identified OCT2 as a predictor of persistent CAR T cells. (a) Screen workflow based on the SAM activation complex and a library targeting 1,610 transcription factors with 8,050 targeting and 500 non-targeting guides. Screens 1 and 2 sampled persistent CAR T cells at weeks 2 and 4 and weeks 4 and 8, respectively. (b,c) Marrow fold-change rankings at weeks 2 and 8. OCT2 was first for positive selection at week 8 (FDR = 0.00495). (d) Marrow log_2_ fold changes at weeks 2 and 8 versus their respective inputs. (e) Week 8 marrow and spleen positive-selection scores for 1,605 factors (MAGeCK positive-selection −log_10_ P). OCT2 ranked first in both tissues. (f) Marrow fold changes at 8 weeks for the 1,601 factors with input reads in each of the 5 mice, with OCT2, BATF2 and FOXO1 highlighted. Selected published genes are highlighted in purple and select top/ bottom ranked genes are labelled in grey. Violins show non-targeting guides in each mouse, demonstrating that OCT2 was above input in all animals. See supplementary methods for normalization.

We compared TF enrichment in bone marrow at early and late timepoints. At week 2, multiple TFs were enriched, including the established T cell engineering targets *FOXO1, JUN, BATF, BATF3* and *TCF7* (Fig. 1b). Enrichment of these TFs, consistent with their reported roles in early T cell persistence and memory, indicated that the screen was performing as expected. OCT2 (*POU2F2*) was also enriched during this early expansion phase (log_2_ fold change 1.74; Fig. 1d).

By week 8 the pattern had changed markedly. The established targets now had negative fold changes, whereas OCT2 ranked first for positive selection in marrow and was the only gene with both a positive fold change and an FDR < 0.10 (*P* = 3.08 × 10^−6^, FDR = 0.005; Fig. 1c). OCT2 also ranked first in week-8 spleen (FDR = 0.15). No other factor ranked in the top 10 of both tissues (Fig. 1e). OCT2 enrichment was highly reproducible, seen in week-8 marrow samples from all 5 mice, a consistency shared by only 3 of the other 1,601 transcription factors (Fig. 1f).

At the earlier week-4 timepoint, *BATF2* was the most strongly positively selected factor, enriched in both screens (directional FDR 0.025 and 0.095; Supplementary Fig. S1c–e).

### Sustained function through repeated challenge

We selected 9 TFs for functional testing based on enrichment across tissues and times, lack of prior evidence in CAR T cells, and coding-sequence size. These were OCT2, BATF2, ONECUT2, HNF1A, STAT6, IRF9, IRF4, JUNB and the established comparator FOXO1^20–21^. The screen enrichment and ranking behind each selection are shown in Fig. 1 and Supplementary Fig. S1. We co-expressed each TF with an FMC63-CD28ζ anti-CD19 CAR and repeatedly challenged the human CAR T cells with CD19-positive NALM6 or SupT1.CD19 cells (Fig. 2a–c and Supplementary Fig. S2a–e).

**Fig. 2.**
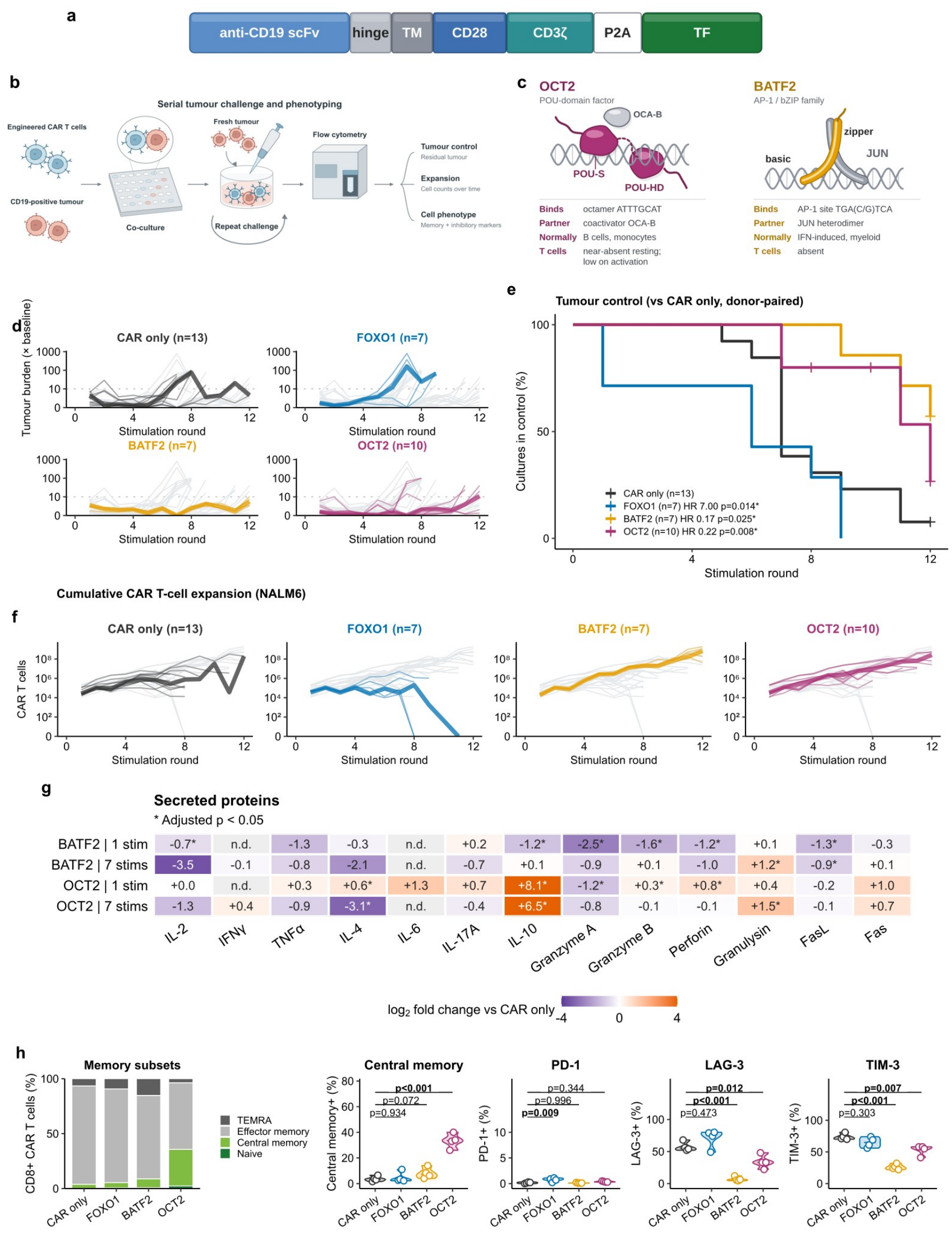
Human CAR T cell activity through repeated tumor challenge. (a) Plasmid design for CAR co-expressed with transcription-factor (OCT2, BATF2, FOXO1). (b) Outline of in vitro challenge assay. (c) OCT2 and BATF2 domains and functional overview. (d) Relative NALM6 burden over time with different constructs in a repetitive stimulation assay. (e) Time to loss of control of tumor in repetitive stimulation assay, donor-stratified log-rank test. (f) Cumulative CAR T cell counts over time in repetitive stimulation assay. (g) Secreted-protein differences relative to CAR-only cells after rounds 1 and 7 (3 matched donor-experiments per condition, Holm-adjusted paired tests within analyte and round). Some IL-10 values reached the upper quantification limit. n.d., no estimable paired test. (h) Memory subsets and inhibitory-receptor expression on CD8+ CAR T cells recovered after NALM6 challenge (4 donor-experiments per construct; violins with medians, points are donor-experiments). Each readout was analyzed by ANOVA with donor-experiment as a block and Dunnett adjustment across the 3 transcription-factor comparisons with CAR only. Percentages were log-transformed except for PD-1. Extended notes explain statistics and quantification limits. See fig. S2 for the other constructs, backbones and B7-H3 serial challenge.

OCT2 and BATF2 are structurally unrelated: OCT2 (POU2F2) is a POU-domain factor that binds octamer motifs with the coactivator OCA-B, a module best known in B cells, whereas BATF2 is a bZIP AP-1-family factor (Fig. 2c). OCT2 and BATF2 markedly delayed loss of tumor control relative to CAR-only cells (hazard ratios 0.22 and 0.17, respectively, donor-stratified log-rank *P* = 0.0082 and 0.025). FOXO1 cultures lost control earlier (hazard ratio 7.00, *P* = 0.014, Fig. 2d,e). OCT2- and BATF2-expressing cultures also maintained increasing CAR T cell numbers through successive stimulations (Fig. 2f). None of the remaining factors improved serial tumor control over CAR19 alone (Supplementary Fig. S2a–e).

This difference was accompanied by altered memory and exhaustion profiles. On CD8 CAR T cells, OCT2 increased the central-memory fraction (NALM6, 3.7% to 33.2%, adjusted *P* = 0.00011) and reduced LAG-3 (57.5% to 34.0%, adjusted *P* = 0.012) and TIM-3 (74.0% to 53.0%, adjusted *P* = 0.0065). OCT2 did not significantly alter PD-1 in NALM6 (Fig. 2h). With SupT1-CD19, OCT2 also increased central memory and reduced LAG-3 and TIM-3. PD-1 remained below 1% after challenge in both models, with a small increase with OCT2 in SupT1-CD19 (mean 0.18% to 0.48%, adjusted *P* = 0.00066, Supplementary Fig. S2j). The secreted-protein profile also changed: IL-10 was increased after both 1 and 7 stimulations with NALM6 cells (Holm-adjusted *P* = 0.0018 and 0.0092), whereas TNF and IL-2 did not show significant increases (Fig. 2g). The benefit of OCT2 extended beyond a CD28 co-stimulatory CAR, with prolonged serial-challenge control also seen using a 4-1BBζ CAR (Supplementary Fig. S2f).

To test whether the effect also extended beyond CD19, we repeatedly challenged human anti-B7-H3 CAR T cells from 4 donors with LAN-1 neuroblastoma cells to round 6. Three of 4 CAR-only cultures lost tumor control compared with 0 of 4 OCT2 cultures (unstratified log-rank *P* = 0.040). This was also associated with CAR T expansion relative to CAR-only (Supplementary Fig. S2o–q).

OCT2 did not drive tumor-independent proliferation. CD19 CAR T cells cultured without tumor or added IL-2 contracted below their starting count throughout, and were almost undetectable by day 21 in either the OCT2 or CAR-only condition (Supplementary Fig. S2m,n).

### Durable control and recall in vivo

We tested TF-engineered CAR T in vivo in xenograft models, first in NSG-SGM3-DKO-IL15 hosts. Mice were engrafted with NALM6-Fluc cells then received a single infusion of CAR-only, BATF2 or OCT2 CAR T, alongside mock/PBS controls (Fig. 3a).

**Fig. 3.**
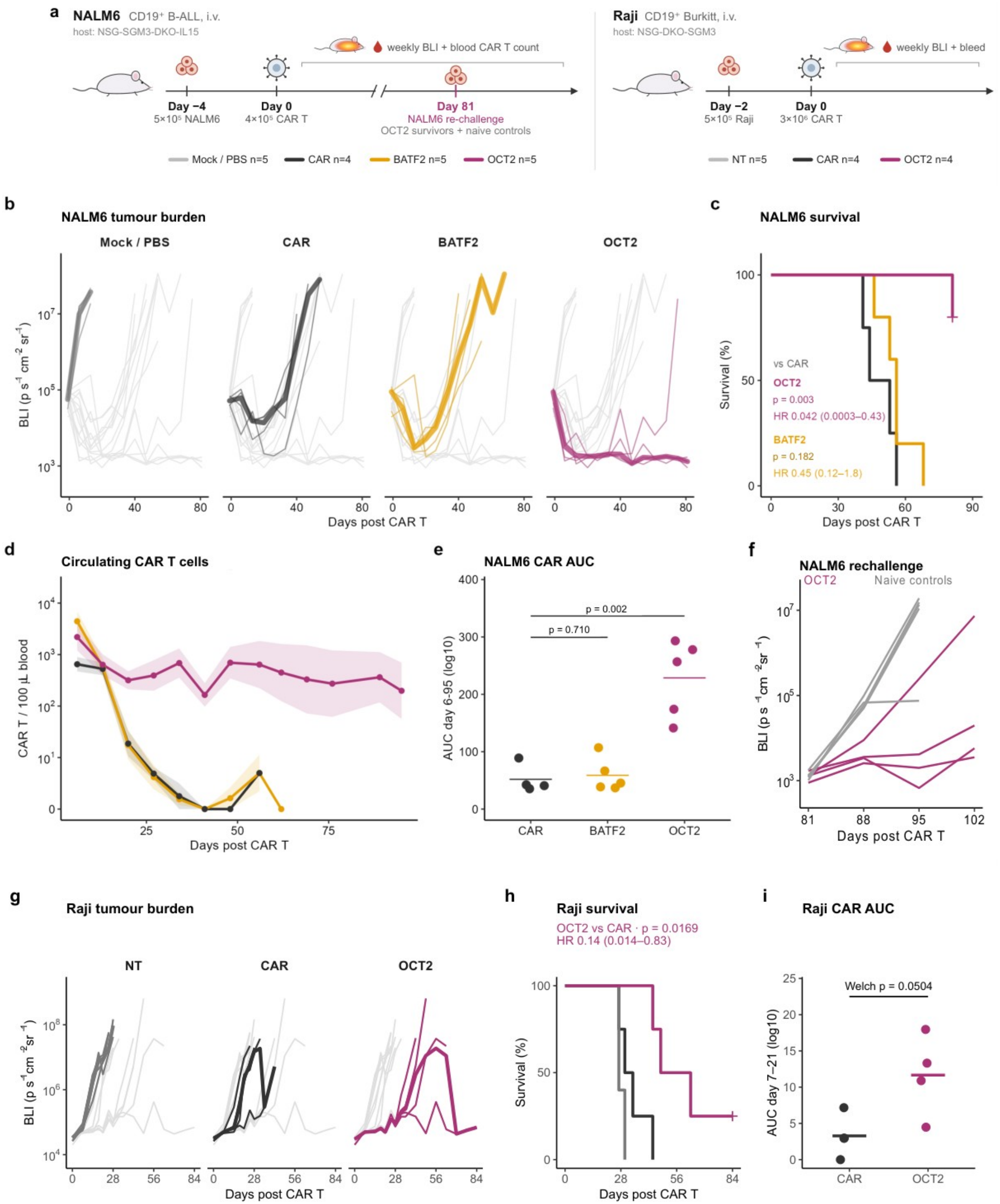
OCT2 improves tumor control, persistence and survival in multiple in vivo models. (a) NALM6 and Raji study designs in NSG-SGM3-DKO-IL15 and NSG-DKO mice respectively. NALM6 groups: mock/PBS, n = 5; CAR-only, n = 4; BATF2, n = 5; OCT2, n = 5. Raji groups: non-transduced, n = 5; CAR-only, n = 4; OCT2, n = 4. (b) Individual NALM6 bioluminescence trajectories. (c) Primary-challenge survival, censored at the day-81 rechallenge. (d) Circulating CAR T cells, mean ± s.e.m. per 100 µL blood. (e) Per-mouse CAR T cell area under the curve (post-infusion days 6–95, log_10_), including follow-up after the day-81 rechallenge. (f) Four OCT2 responders were then rechallenged with NALM6 on day 81 without further CAR T cells; 3 controlled the second challenge while naive controls progressed on imaging. (g) Raji bioluminescence through day 84. (h) Raji survival through day 84. (i) Raji per-mouse CAR T cell area under the curve (days 7–21 after infusion, log_10_ counts plus 1, 4 mice per arm). Survival P values are pairwise log-rank tests; displayed hazard ratios are Firth-penalized Cox estimates with profile-likelihood 95% confidence intervals. AUC comparisons use two-sided Welch t-tests.

Disease was monitored by bioluminescence imaging (BLI). Control mice progressed rapidly, while CAR-only and CAR+TF recipients had initial disease control. However, tumor re-emerged in the CAR-only and BATF2 groups from around day 36, while OCT2-treated responders maintained low tumor signals (Fig. 3b). All CAR-only mice had died by day 56, and all BATF2-treated mice by day 68. Four of 5 OCT2-treated mice had control of leukemia to day 81, with improved survival relative to CAR-only treatment (log-rank *P* = 0.003, HR = 0.042; Fig. 3c).

Early circulating CAR T numbers were higher in OCT2 and BATF2 groups compared to CAR alone. However, circulating CAR-only and BATF2 cells declined below detection around day 45, whereas OCT2 cells remained detectable in 4/5 mice (Fig. 3d). Blood-count AUC was higher with OCT2 than CAR alone (*P* = 0.002, Fig. 3e and Supplementary Fig. S3). We rechallenged the 4 OCT2 responders with NALM6 on day 81 after infusion without a second CAR T cell infusion. The 3 of 4 mice with detectable CAR T cells controlled rechallenge, whereas naive mice progressed (Fig. 3f).

We independently tested OCT2 CAR T in the aggressive Raji Burkitt lymphoma model in NSG-DKO hosts. All mice receiving non-transduced T cells died by day 30 and all CAR-only mice by day 44. OCT2 delayed tumor outgrowth and improved survival relative to CAR-only cells (log-rank *P* = 0.017; HR = 0.14; Fig. 3g,h). The circulating CAR T cell AUC was higher in OCT2 recipients though this did not reach statistical significance (Welch *P* = 0.0504; Fig. 3i). OCT2 therefore improved tumor control in both leukemia and lymphoma, whereas BATF2’s serial-challenge activity did not translate into improved NALM6 survival.

In an exploratory LAN-1 neuroblastoma xenograft in NSG-DKO mice, all 4 mice given non-transduced T cells died of tumor progression by day 49 after infusion. By day 75, 0 of 4 OCT2 mice and 3 of 4 CAR-only mice had died of tumor progression (one OCT2 mouse censored at D41 due to non-tumor death, HR 0.13, 95% CI 0.001–1.39, log-rank P = 0.075). Circulating CAR T cells were low throughout in this model, but persisted longer with OCT2: at day 35, 3 of 4 OCT2 mice had detectable blood CAR T cells above the non-transduced background versus 1 of 4 CAR-only mice. Mean exposure over days 7–35 was higher with OCT2 (AUC 47 versus 37), though the difference was not statistically significant (P = 0.40, Supplementary Fig. S3e–g).

### OCT2 reshapes the transcriptional profile of CAR T cells

To characterize the transcriptional profile of TF-overexpressing CAR T, we performed bulk RNA-seq after 2 or 6 in vitro tumor stimulations, aiming to model both early and prolonged antigen exposure (Fig. 4a and Supplementary Fig. S4.15).

**Fig. 4.**
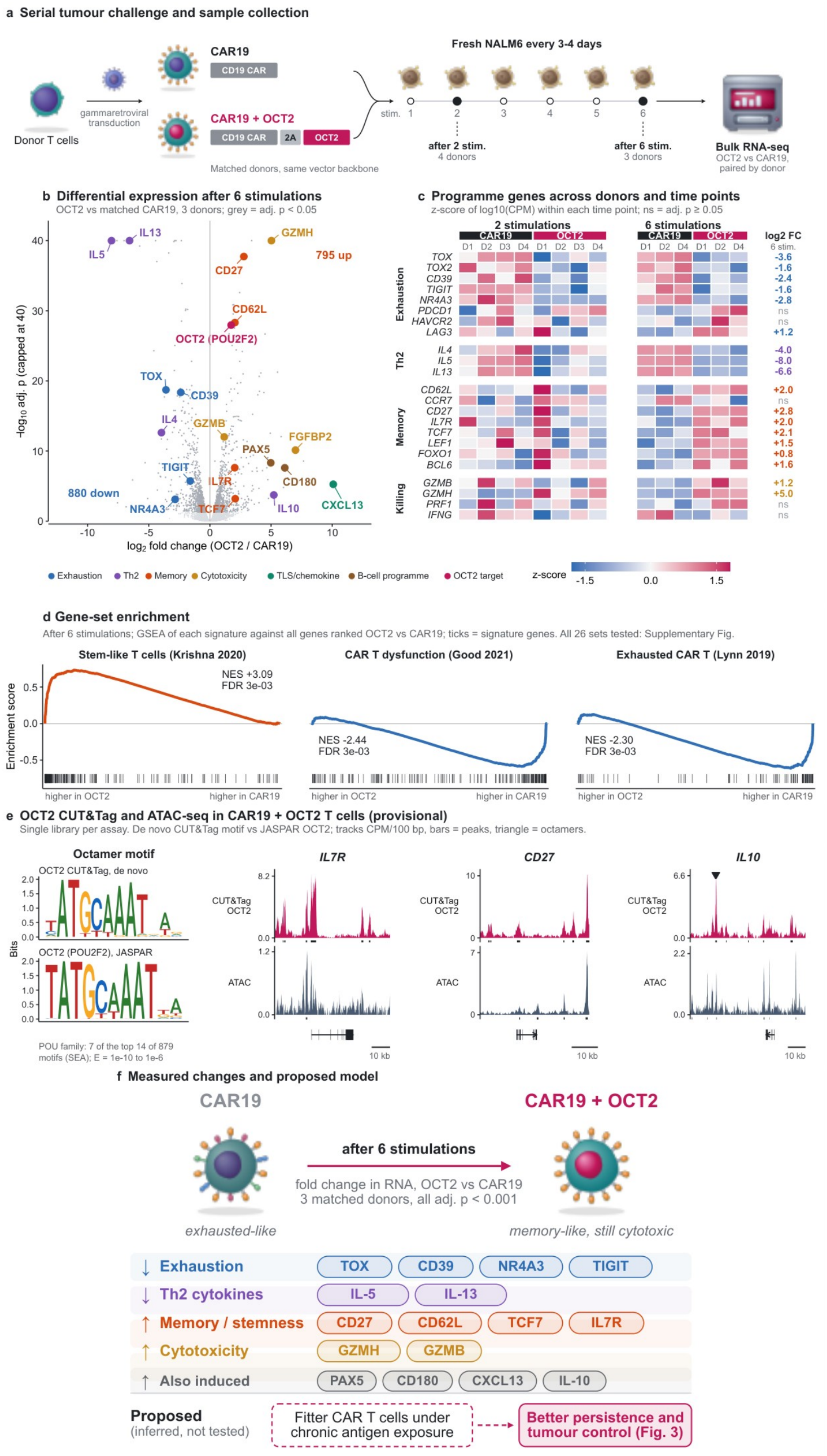
OCT2 reshapes the transcriptional response of CAR-T to repeated stimulation. (a) Matched CAR19 and CAR19-OCT2 RNA-seq experiments after 2 stimulations (4 paired donors) and 6 stimulations (3 paired donors). (b) Six-stimulation differential expression: 794 increased and 880 decreased distinct named genes at adjusted *P* < 0.05 without an additional fold-change threshold. (c) Selected gene expression, scaled within each experiment. (d) Published T cell signature enrichment; the full tested family is in Supplementary Fig. S4.7–S4.8, with program, Hallmark and donor comparisons in S4.1–S4.6. (e) OCT2 CUT&Tag motif analysis and CUT&Tag/ATAC tracks from single libraries. (f) Measured expression changes and the proposed model. Mechanistic arrows denote hypotheses. Candidate loci and chromatin/RNA comparisons are in Supplementary Fig. S4.9–S4.12.

After 6 stimulations, OCT2 altered 1,674 genes using an adjusted P < 0.05 (794 increased, 880 decreased; Fig. 4b). Fold changes at 2 and 6 stimulations were correlated (Spearman ρ = 0.53, Supplementary Fig. S4.13), with most findings more marked after 6 stimulations.

OCT2 overexpression suppressed multiple markers of exhaustion and Th2 function while preserving memory and cytotoxic-effector gene expression. *TOX* and *TOX2* were reduced (log_2_ fold changes = −3.59 and −1.60), together with *ENTPD1* (CD39; −2.38), *TIGIT* (−1.61) and *NR4A3* (−2.84) (adjusted P < 10^−3^ for each; Fig. 4c). The memory-associated genes *CD27, SELL, TCF7* and *IL7R* increased (+2.77, +2.04, +2.07 and +2.03), as did cytotoxic-effector genes including *GZMH* and *GZMB* (+5.03 and +1.17). The Th2 cytokine genes IL4, IL5 and IL13 were reduced (−3.96, −8.04 and −6.57). *IL10* was increased after both 2 and 6 stimulations (log_2_ fold changes = 6.46 and 5.22; adjusted P = 7.8 × 10^−15^ and 1.8 × 10^−4^), consistent with the increased IL-10 secretion detected in earlier experiments (Fig. 2g). *CXCL13*, a driver of tertiary lymphoid structure formation, was strongly induced (+10.1).

BATF2 overexpression produced a related profile, with downregulation of multiple exhaustion-associated genes (Supplementary Fig. S4.1–S4.6).

We also explored published signatures of T cell function. After 6 stimulations, OCT2 CD8 CAR T cells were enriched for a stem-like T cell signature^28^ (NES +3.09) and depleted for signatures of CAR T cell dysfunction^29^ (NES −2.44) and exhaustion^12^ (NES −2.30), each at FDR = 0.003 (Fig. 4d). Across the full panel of published signatures tested, a progenitor-exhausted (TPEX) program^30^ was also enriched (normalized enrichment score 1.90, FDR = 0.0025) in all 3 paired donors (Supplementary Fig. S4.7–S4.8).

In an exploratory analysis, OCT2 CUT&Tag peaks were enriched for octamer motifs, with chromatin signal near genes altered in the RNA-seq data, including *TOX, ENTPD1, IL10* and *TCF7* (Fig. 4e and Supplementary Fig. S4.9–S4.12). The measured expression changes and a proposed model integrating them are summarized in Fig. 4f.

### Clinical association of the OCT2 transcriptional program

We sought to explore if OCT2 expression may be related to CAR T longevity or outcomes in patients treated with CAR T cells. Consistent with its near-absence in T cells, the OCT2 (*POU2F2*) transcript was rarely detected across multiple public single-cell datasets from patients given CAR T cells, and did not predict CAR T persistence or outcome. Using our earlier RNA-seq data, we defined an OCT2 program of 457 genes (FDR < 0.05 and |log_2_ fold change| > 0.5 at each time point; 211 increased, 246 decreased) (Fig. 5a,b).

**Fig. 5.**
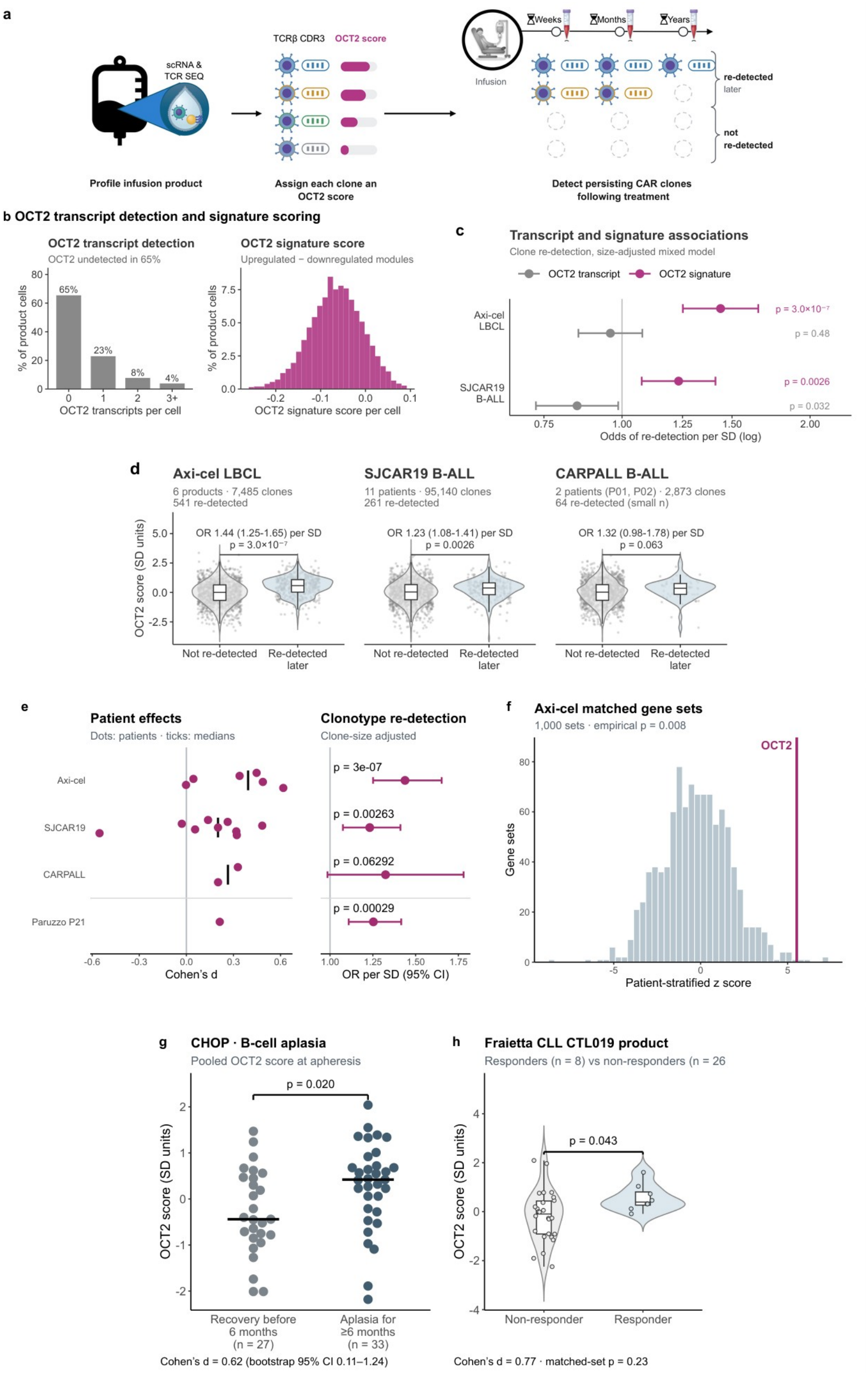
Higher OCT2 program scores in CD19 CAR T cell infusion products are associated with subsequent clonal re-detection. (a) CAR T cell clonotypes were identified by T cell receptor sequencing. A program derived from RNA-seq of OCT2-overexpressing CAR T cells was scored in infusion-product cells and averaged within each clonotype. Clonotypes were classified as re-detected if they were recovered in a later sample from the same patient, including samples taken during peak expansion. (b) *POU2F2* transcript counts (left) and OCT2 program scores (right) in axi-cel infusion-product cells. *POU2F2* was undetected in 65% of cells. Of the 457 genes in the OCT2 program, 451 were detected in the axi-cel dataset. (c) Associations of *POU2F2* expression and the OCT2 program score with clonal re-detection in axi-cel and SJCAR19. (d) OCT2 program scores by re-detection status. Logistic mixed models in (c) and (d) adjusted for infusion-product clone size and included a patient random intercept. OCT2 program odds ratios per SD (95% CI) were 1.44 (1.25–1.65) for axi-cel (6 patients, 7,485 clonotypes, 541 re-detected), 1.23 (1.08–1.41) for SJCAR19 (11 patients, 95,140 clonotypes, 261 re-detected), and 1.32 (0.98–1.78) for CARPALL (2 patients, 2,873 clonotypes, 64 re-detected). (e) Within-patient differences in program score (Cohen’s *d*, left) and clone-size-adjusted odds ratios (right). In the exploratory analysis of Paruzzo patient P21, clonotypes were scored in blood at peak CAR T cell expansion and assessed for re-detection at 9.3 years. (f) Patient-stratified comparison of the axi-cel OCT2 score with 1,000 expression-matched gene sets (two-sided empirical *P* = 0.008). (g) CHOP premanufacture apheresis scores for patients with B cell aplasia lasting at least 6 months (*n* = 33) or recovering before 6 months (*n* = 27). Eleven patients censored before 6 months were excluded from this comparison (two-sided Mann–Whitney *P* = 0.020, matched-set *P* = 0.12). (h) OCT2 program scores in mock-stimulated CTL019 infusion products from the Fraietta CLL cohort (8 responders and 26 nonresponders, two-sided Mann–Whitney *P* = 0.043, matched-set *P* = 0.23). See fig. S5 and the supplementary Methods for follow-up windows, outcome definitions, and sensitivity analyses.

We scored infusion-product T cells in datasets from patients with large B-cell lymphoma treated with axi-cel^31^, patients with B-ALL treated with SJCAR19^15^, and children with B-ALL treated with the low-affinity CD19 CAR AUTO1 in CARPALL^32–33^. We used TCRβ CDR3 sequences to determine whether product clones were re-detected in later samples from the same patient and adjusted for initial clone size and patient.

In axi-cel, the analyzed pre-infusion population comprised 7,485 product clones, of which 541 were re-detected at later timepoints. Higher OCT2 program scores were associated with re-detection (odds ratio = 1.44 per SD, *P* = 3.0 × 10^−7^; Fig. 5c–e). In SJCAR19, 95,140 product clones were identified in 11 patients, with 261 re-detected (odds ratio for OCT2 program = 1.23 per SD, *P* = 0.0026). CARPALL pre-infusion product samples were available for only 2 patients, where the estimate had the same direction but did not reach *P* < 0.05 (2,873 clones, 64 re-detected; odds ratio = 1.32 per SD, *P* = 0.063).

To test statistical confidence in this approach, we compared the OCT2 program to the distribution of 1,000 expression-matched random programs in a patient-stratified test. For axi-cel, performance exceeded random programs (two-sided empirical *P* = 0.008, Fig. 5f) and the published signature of FOXO1 (Fig. 5e and Supplementary Fig. S5a,b).

To test whether the OCT2 program marked the most durable CAR T cell clones, we examined patient P21 from Paruzzo et al.^34^, one of the longest-followed recipients of CD19 CAR T cells, in whom CAR T clonotypes remained detectable 9.3 years after infusion. Clonotypes present in blood at the time of peak CAR T expansion that were re-detected at 9.3 years had higher OCT2 program scores than those that were not (383 versus 4,500 clonotypes; Cohen's d = 0.21), and the association persisted after adjustment for baseline clone size (OR 1.25 per SD, 95% CI 1.11–1.42, *P* = 0.00029; Fig. 5e).

We also tested the program in sorted pre-manufacture apheresis T cell subsets from a CTL019 B-ALL cohort^35^. Program scores were higher in patients with B cell aplasia lasting at least 6 months than in those with earlier B cell recovery (33 versus 27 patients; Cohen’s d = 0.62, bootstrap 95% CI 0.11–1.24, Mann–Whitney *P* = 0.020; Fig. 5g). The largest subset effect was in effector-memory cells (d = 0.87, nominal *P* = 8.0 × 10^−4^) (Supplementary Fig. S5b). In a continuous time-to-recovery analysis (71 patients, 36 events), the HR was 0.76 per SD of OCT2 score (95% CI 0.56–1.03, *P* = 0.076).

Finally, in an exploratory analysis of the Fraietta CLL cohort^36^, OCT2 program scores were higher in infusion products from responders (8 versus 26 patients, Mann–Whitney *P* = 0.043, Fig. 5h), though this effect, similar to that of the published FOXO1 score, did not retain significance after multiple comparison testing (empirical *P* = 0.23).

## Discussion

An in vivo CRISPRa screen in immunocompetent mice identified OCT2 as positively selected throughout the CAR T response, at both week 2 and week 8. Increasing OCT2 expression improved the antitumor activity and persistence of human CAR T cells across models, and in patients, higher OCT2-program expression marked clones that persisted, and predicted both prolonged B cell aplasia and improved response.

Our screen was designed for clinical and translational relevance. A focused CRISPRa library let us test transcription factors with little baseline expression in T cells while preserving statistical power as CAR T cells contracted. Further, overexpression transfers readily to clinical-grade manufacturing. Importantly, whereas many published in vivo screens sample only the first 1–2 weeks^37^, we extended sampling to weeks 2 and 8, capturing both early expansion and long-term persistence. Established regulators such as FOXO1, c-Jun and BATF were enriched at week 2 but depleted at week 8, whereas OCT2 was enriched at both time points.

Prolonged tumor control requires early cytotoxic function and sustained effector responses. However, transcription factor engineering can favor one at the expense of the other. The forkhead factor FOXO1 promotes memory programming^20–21^, while the AP-1 factor c-Jun supports effector function under chronic stimulation^12^. The dichotomy is perhaps best illustrated by BACH2. BACH2 limits AP-1 occupancy at effector genes, and high expression can enforce quiescence. Reducing BACH2 dose was required to allow effector differentiation while preserving stem-like properties^38–40^. In our models, constitutive expression of OCT2, a POU-domain transcription factor, both improved early antitumor response and sustained tumor cell killing through repeated challenge. Recent work engineering synthetic or domain-recombined transcription factors to tune CAR T cell state^41–42^ reflects the same therapeutic logic; OCT2 reaches a durable-persistence phenotype through a single, compact, naturally occurring factor.

In B cells, OCT2 cooperates with OCA-B to support germinal center proliferation and plasma cell differentiation^43^, and in myeloid cells it binds inflammatory elements after TLR8 stimulation^44^. OCT2 (*POU2F2*) transcripts are less abundant in circulating T cells than in B cells or monocytes. OCT2 can be induced by antigen recognition^45^, and we confirmed endogenous *POU2F2* expression at low levels in stimulated CAR-only cells.

Progenitor-exhausted (Tpex) CD8+ T cells combine self-renewal with the capacity to generate effector progeny under persistent antigen stimulation. These cells supply the proliferative burst after PD-1 blockade in chronic infection and contribute to tumor control after checkpoint blockade in mouse models^46–47^. Strikingly, OCT2, whose overexpression increased the fraction of Tpex cells during chronic viral infection in mice^48^, also enriched a distinct Tpex-associated transcriptional program in CAR T cells^30^.

Concurrent with driving a progenitor-associated program, OCT2 also downregulated the transcription factors that enforce exhaustion, including TOX and TOX2, which are required to establish and maintain the exhausted CD8+ T cell state in chronic infection and cancer^49–51^, together with their cooperating factor NR4A3^52^ and the inhibitory molecules CD39 and TIGIT. Set against published atlases of CD8+ T cell dysfunction^53^, this pattern suggests OCT2 moves CAR T cells away from terminal exhaustion and toward a memory-competent state, consistent with the sustained killing observed through repeated challenge.

OCT2 also increased IL-10 production. In a previous study, engineering CAR T cells to express IL-10 preserved mitochondrial function and increased oxidative phosphorylation, supporting antitumor activity under chronic stimulation^54^. IL-10 may therefore contribute to the sustained killing we observed. Testing whether the OCT2 benefit depends on IL-10 signaling would help establish its contribution alongside the changes in T cell state.

Durable remissions after CD19 CAR T cell therapy are often accompanied by CAR T cell populations that persist for years^55^. In B-ALL, dual-targeting designs prevented antigen-negative escape but remain limited by waning persistence^56–57^. Within treated patients, CAR T cell clones carrying more of the OCT2 program were preferentially re-detected long after infusion. In an independent pre-manufacture cohort, a higher OCT2 score in starting T cells predicted B-cell aplasia lasting at least 6 months^35^.

OCT2 is also a dependency of germinal center-derived B cell lymphoma, where its transcriptional program includes MYC and TERT^58^. OCT2-expressing CAR T cells, however, showed no antigen- or cytokine-independent proliferation or evidence of transformation, arguing against autonomous growth as a risk of this approach.

Our study has limitations. The mechanism by which OCT2 sustains function is not fully resolved, and the relative contributions of its progenitor-associated program, the downregulation of exhaustion factors, increased IL-10 or other factors remain to be fully dissected. Whether OCT2 extends the observed benefits broadly across tumor models is unknown. The clinical associations are correlative: they link the OCT2 program to CAR T persistence and response across independent cohorts but do not establish causation in patients.

Importantly for clinical translation, OCT2 can be easily encoded in the same vector as the CAR, providing a direct route to clinical testing using existing delivery platforms. Its activity across CAR designs gives a rationale for testing beyond CD19-directed therapy, including in dual-targeting constructs where persistence currently limits otherwise escape-resistant designs^59–63^. By extending the period over which CAR T cells can control tumor after a single infusion, OCT2 has the potential to turn more initial responses into durable remissions in leukemia, lymphoma and other cancers.

## Data and code availability

Public datasets reused: GSE207192 (axi-cel, Cao et al. 2025), GSE183743 (OCT2/OCA-B ChIP-seq in B cells, Doane et al. 2021; used only as biological context), the SJCAR19 single-cell dataset (Wilson et al. 2022; dbGaP phs002966), the CARPALL single-cell dataset (Anderson et al. 2023; EGA EGAD00001010018, Zenodo 10.5281/zenodo.7937878) and the CHOP CTL019 dataset (Chen et al., 2021; dbGaP phs002323). Controlled-access data were used under an approved dbGaP data access request; only derived summary values are reported. Data generated in this study, including the processed source data underlying the main figures, and the analysis code are available from the corresponding authors on reasonable request and will be deposited in a public repository at the time of peer-reviewed publication.

## Author contributions

J.Y. designed and performed experiments, analyzed the data and wrote the manuscript. J.E.S., M.S., C.B. and K.Y. designed and performed experiments. L.L. and P.M.M. conceived and designed the projects, supervised the work, analyzed the data, secured funding and wrote the manuscript.

## Funding and acknowledgements

This work was supported by the Medical Research Council (MR/Y001184/1), Cancer Research UK (RCCASF-Nov25/100001) and Blood Cancer UK (23029). Work at the UCL Cancer Institute Translational Technology flow cytometry facility was supported by the CRUK City of London Centre Award (CTRQQR-2021\100004). We thank Karin Straathof and Martin Pule (UCL Cancer Institute) for the B7-H3 CAR and associated reagents; M. Herold (Walter and Eliza Hall Institute) for dCas9-SAM mice; T. Fry (University of Colorado Anschutz) for the E2A-PBX cell line; and the Flow Cytometry Core Facility at the UCL Cancer Institute for technical support. Large language model tools (Claude Opus 4.8 and Claude Opus 5.5 (Anthropic) and GPT-6.2 via Codex (OpenAI)) were used to assist with data analysis pipelines, formatting of figures that display research data, and editing of the methods and reagents text. The authors reviewed all such output and take full responsibility for the content of the manuscript.

## List of Supplementary Materials

Materials and Methods, figs. S1 to S5, and table S1

