## Supplementary Information for "The B cell transcription factor OCT2 sustains CAR T cell function and durable tumor control"

Materials and methods and supplementary figures S1–S5

#### Experimental Design

The study screened for transcription factors associated with late recovery of CAR T cells in an immunocompetent mouse model. Candidate factors were then tested by co-expression with human CARs in serial challenge and xenograft models. Molecular profiling examined responses to repeated stimulation. Retrospective clinical datasets tested whether the induced program was associated with later clonal re-detection. The LAN-1 mouse comparison and the chromatin analyses are exploratory.

#### Methods

##### Animals

Mouse strains were C57BL/6J, B6.SJL-CD45.1, dCas9-SPH, Cre-Del (CMV-Cre) and dCas9-SAM. Wild-type C57BL/6J (Jax 000664) and dCas9-SPH (Jax 031645) were from The Jackson Laboratory. B6.SJL-CD45.1 was provided by S. Quezada (UCL); CMV-Cre (Jax 006054) by B. Vanhaesebroeck (UCL); and dCas9-SAM by M. Herold (Walter and Eliza Hall Institute). dCas9-SPH mice were crossed with Cre-Del to generate dCas9-SPHCre; dCas9-SAM was maintained as heterozygous by continuous backcross to C57BL/6J. Mice were housed at up to 5 per cage at 25 +/- 2 C and 50 +/- 10% humidity on a 12 h light/dark cycle with free access to food and water. Only female mice were used as T cell donors to avoid Y-chromosome effects. All breeding and procedures were carried out by the UCL Biological Services Unit under the UK Animals (Scientific Procedures) Act 1986 and UCL institutional ethical approval. Animal work was conducted within the program authorised by Home Office project licence PP8379762 and its successor PP5716376 (held by Lydia Lee), under UCL establishment licence X7069FDD2. Genotyping used DreamTaq (Thermo Fisher K1081; 98 C 5 min, then 35 cycles of 98 C 30 s / 62 C 30 s / 72 C 30 s, final 72 C 10 min) and custom real-time probes from Transnetyx.

##### Molecular cloning

General cloning used DreamTaq (Thermo Fisher) or Phusion (NEB) polymerase, NEB restriction enzymes (1 ul enzyme per 5 ug DNA, 37 C 3 h, sequential digests with intermediate purification where buffers were incompatible), QIAquick gel/PCR purification (QIAGEN), and Quick Ligation (NEB) at 1:3-1:5 vector:insert into NEB 5-alpha or equivalent high-efficiency E. coli (NEB C2987H). Minipreps (QIAGEN) were Sanger-verified (Genewiz); midipreps used Macherey-Nagel NucleoBond Xtra. Genomic DNA and RNA were isolated with DNeasy Blood and Tissue and RNeasy kits (QIAGEN), and cDNA synthesised with QuantiTect Reverse Transcription (QIAGEN).

Individual gRNAs were designed with CRISPick (Broad Institute), selecting top-ranked guides with no predicted off-targets, and cloned into the BstXI/BlpI site of pSINRV-mU6-gRNA-EF1a-Puro-BFP (SPH-compatible). For the SAM system the 3’ scaffold was modified to carry MS2 loops (from CROP-gRNA-MS2, Addgene 153457) to generate pSINRV-mU6-gRNA(SAM)-EF1a-Puro-BFP.

#### CRISPRa transcription-factor library

A list of 1,610 mouse transcription factors was taken from AnimalTFDB v4.0, and the top 5 CRISPick guides per gene (no predicted off-targets) were selected, giving 8,050 targeting gRNAs; non-targeting control gRNAs were taken from the Qi Mouse Transcription Factor Activation Library (Addgene 122131). The pooled library was synthesised as an IDT oPool. The library was converted to double-stranded DNA and cloned following the IDT “Cloning high-quality CRISPR libraries with oPools” protocol: annealing to a cassette primer, Klenow extension, Zymo clean-up, BstXI/BlpI digestion, 20% acrylamide gel purification (SYBR Gold), and ethanol precipitation. The digested library was first cloned into pCRISPRia-v2 (Addgene), then transferred with its sequences into an MS2-loop-containing vector (PsiI/MseI), and finally into pSINRV-mU6-gRNA-EF1a-Thy1.1-amCD19-28z (PsiI/XhoI) to yield the final retroviral vector pSINRV-mU6-gRNA(SAM)library-EF1a-Thy1.1-amCD19CAR (“gRNA(SAM)-amCD19CAR library”). At every subcloning step, electroporation into E. coli TG1 yielded greater than 1,000x library coverage; colonies were harvested from 2xTY-agar bioassay dishes and maxiprepped (QIAGEN), with library size estimated by serial-dilution colony counts.

#### Published transcription-factor comparison

Table S1 lists the study context and interventions for 84 transcription factors, comprising 78 literature entries and 6 from this study. Supplementary Fig. S1f shows the screen results for the 56 represented in the library. Marrow guide trajectories and barcode values for the 9-factor human follow-up set are shown in Supplementary Fig. S1g–h. These are comparisons of our CRISPRa results with published interventions, not replications of them. The 9-factor human follow-up panel and construct/donor-experiment coverage are shown in Supplementary Fig. S2a–e. FOXO1 was included as a literature-derived comparator based on the independent memory-programming and fitness studies of [20–21].

#### Cell lines, media and culture

HEK293T (ATCC CRL-11268) and Phoenix-Eco (ATCC CRL-3214) were grown in complete IMDM (Gibco 12440053 + 10% FBS, 1% GlutaMAX). NIH/3T3 (ECACC 93061524) and E2a-PBX murine B-ALL (gift of T. Fry, University of Colorado Anschutz) were grown in complete mouse medium (RPMI-1640 + 10% FBS, GlutaMAX, sodium pyruvate, non-essential amino acids, HEPES and 2-mercaptoethanol). Human SupT1-CD19-GFP and Nalm6-HA were grown in complete RPMI (RPMI-1640 + 10% FBS, GlutaMAX).

NIH/3T3-SPH was generated by retroviral transduction of NIH/3T3 with SFGmR-dCas9-SPH (8 ug/ml polybrene) and sorting HA-tag+ cells 10 days later. NIH/3T3-SAM was generated by lentiviral transduction with lentiSAMv2(Puro) and lentiMPHv2(Neo) followed by 14-day selection in puromycin (5 ug/ml) and G418 (500 ug/ml). CD19-knockout E2a-PBX was generated by Cas9 ribonucleoprotein electroporation (three CHOPCHOP-designed CD19 crRNAs, ATTO550-labeled, with recombinant Cas9; Neon Transfection System) and single-cell sorting of ATTO+ cells after 10 days.

#### Viral vector production

Lentivirus (third-generation) was produced in HEK293T by GeneJuice transfection of transfer plasmid (6 ug) with pMD2.G (1.5 ug, Addgene 12259), pRSV-Rev (1.5 ug, Addgene 12253) and pMDLg/pRRE (3 ug, Addgene 12251); supernatant was collected at 48 h and 0.45 um filtered. Retrovirus for murine cells was produced in Phoenix-Eco with pCL-Eco helper (Addgene 12371; 5 ug transfer + 2.5 ug helper). Retrovirus for human cells was produced in HEK293T with RD114 (4.5 ug) and pEQ-Pam3-E (3 ug) helpers.

Where required, retrovirus was concentrated 20-100x with Retro-X concentrator (Takara 631456). Viral aliquots were stored at -80 C.

#### Viral transduction

Adherent cells were transduced in complete medium with 8 ug/ml polybrene (24 h). Primary mouse T cells were isolated from spleens of 6-8-week-old C57BL/6 (or transgenic) mice by ACK lysis and Pan T Cell Isolation Kit II (Miltenyi), activated with anti-mouse CD3/CD28 Dynabeads (Thermo Fisher) for 24-48 h, then transduced on RetroNectin-coated plates (Takara, 10 ug/ml) by spinoculation (1,000 xg, 32 C, 90 min) with 3:1 virus:cell volume, and maintained in 100 IU/ml recombinant IL-2 (Merck Millipore). Human blood was obtained from healthy institutional donors or NHS Blood and Transplant (NHSBT). Institutional donors provided written informed consent under UCL Research Ethics Committee approval 12807/004 (“Genetic engineering of immune cells for therapeutic use”). NHSBT material was supplied with donor consent for research use. Primary human T cells were isolated from PBMC by Ficoll-Paque density-gradient centrifugation, NK-depleted (CD56 MicroBeads, Miltenyi), activated with TransAct (Miltenyi) for 24 h, supplemented with 100 U/ml recombinant human IL-2, and transduced the next day.

#### Flow cytometry, sorting and qPCR

Flow cytometry used a BD LSRFortessa or Agilent NovoCyte Quanteon; cells were surface-stained in PBS with antibodies and a viability dye (30 min, 4 C, dark), with isotype and non-transduced controls, and mouse samples stained with Fc block (Miltenyi). Cells were first gated by FSC/SSC, followed by singlet and viability gating before downstream population gates. FACS used a BD FACSAria III (UCL CI Flow Core). qPCR used 2X Fast SYBR Green (Thermo Fisher; 95 C 10 min, then 40 cycles of 95 C 15 s / 60 C 60 s, melt-curve), in triplicate, by the 2^-ddCt method.

#### In vitro cytotoxicity, proliferation and vector copy number

Cytotoxicity: CAR T cells were co-cultured with $5 \times 10^4$ CD19+ target cells at the indicated E:T ratios (triplicate, 48 h), then stained with viability dye and lineage markers; residual targets were counted against counting beads and specific killing calculated relative to non-transduced lymphocytes. Proliferation: CellTrace Violet-labeled CAR T cells were co-cultured 5 days with irradiated CD19+ targets (E:T 1:2); CTV dilution in viable CAR+ (anti-CD34/RQR8) cells indexed division. Vector copy number was measured by qPCR against a transgene standard curve, normalized to mouse albumin, to give copies per diploid genome.

For the assay without tumor, CD19 CAR T cells were cultured in complete RPMI without tumor cells or added IL-2. Cultures started at 40,000 cells. Cell counts were measured by flow cytometry on days 7, 15 and 21. Three replicate measurements per construct and time point were summarized descriptively. For Supplementary Fig. S2n, the arithmetic mean count at each time point was expressed as a percentage of the day 0 count.

#### In vitro repeated-stimulation (repetitive challenge) assay

$1 \times 10^4$ CAR T cells were co-cultured with $4 \times 10^4$ irradiated CD19+ target cells (SupT1-CD19-GFP or Nalm6-HA) at E:T 1:4 in round-bottom 96-well plates. Fresh irradiated targets ($4 \times 10^4$) were added every 3-4 days; 3 days after each restimulation, cultures were analyzed by flow cytometry for CAR T expansion and target clearance, then re-set to E:T 1:4. Monitoring was on assay days 7, 11, 19, 25, 29 and 31, with exhaustion/memory phenotyping on day 19 (after five stimulations). In Fig. 2, tumor control was defined using a 10-fold baseline threshold. The event was the first observed round of the terminal sequence at or above that threshold. We derived events using full observed trajectories and ended follow-up at stimulation 12. Pairwise log-rank and Cox analyses were stratified by matched donor-experiment. The full cohort comprised 13 CAR-only, 10 OCT2, 7 BATF2 and 7 FOXO1 records. Additional donor- and backbone-resolved experiments are shown separately in Supplementary Figure S2.

CD8 phenotyping (Fig. 2h and Supplementary Fig. S2j) used 4 matched donor-experiments. For each target and readout we fitted an additive ANOVA with fixed construct and donor-experiment effects. We log-transformed percentages except PD-1, which included a zero in NALM6. Two-sided Dunnett tests adjusted the 3 construct-versus-CAR-only contrasts per readout and target.

For the B7-H3 serial-challenge assay, CAR T cells from 4 donors were repeatedly challenged with LAN-1 cells. The first round of sustained tumor survival above 20% through round 6 was scored as loss of control. Cultures that retained control were censored at round 6 due to a contamination event. Groups were compared by unstratified log-rank test (Supplementary Fig. S2o–q).

#### Human bulk RNA-sequencing and differential expression

Human CAR+OCT2 and CAR-alone T cells were profiled after two stimulations (4 paired donors) and, as a separate experiment, after six stimulations (3 donors). Differential expression was computed with DESeq2 (Wald test, Benjamini-Hochberg adjustment); the six-stimulation volcano plot uses adjusted $P < 0.05$ without an additional fold-change threshold, and named-gene counts exclude empty symbols and collapse duplicate symbols within each direction, while the clinical signature was derived at adjusted $P < 0.05$ and absolute $\log_2$ fold change greater than 0.5 in both stimulation conditions (see below). Gene-set enrichment used the MSigDB Hallmark collection (exploratory FDR < 0.25), with each stimulation experiment analyzed separately rather than as a paired time course. Published T cell state gene sets included CAR T dysfunction, stem-like tumor-infiltrating lymphocytes and melanoma T cell states[28,29,64].

#### In vivo immunocompetent syngeneic B-ALL model

8-12-week-old immunocompetent mice (C57BL/6, dCas9-SPHCre or dCas9-SAM) received $5 \times 10^5$ E2a-PBX B-ALL cells i.v.; 6 days later lymphodepletion was induced with cyclophosphamide 200 mg/kg i.p.; the following day $1 \times 10^6$ CAR T cells were given i.v. Mice were monitored daily and bled weekly to track CAR T engraftment and expansion by flow cytometry.

#### In vivo CRISPRa screen

8-12-week-old dCas9-SAM mice received $5 \times 10^5$ E2a-PBX i.v., cyclophosphamide 200 mg/kg i.p. on day 6, and on day 7 received $1 \times 10^6$ anti-Thy1.1-enriched (Miltenyi) CAR T cells transduced with the gRNA(SAM)-amCD19CAR library. In the first screen, peripheral blood, bone marrow and spleen were harvested on day 14 and day 28 post-infusion (n = 4 per timepoint); in the second screen, on day 28 and day 56 (n = 4 per timepoint). Blood genomic DNA was isolated directly (DNeasy, QIAGEN); marrow and spleen CAR T cells were first enriched with anti-Thy1.1 microbeads. DNA was concentrated by ethanol precipitation and the integrated library amplified by two-step PCR with Q5 High-Fidelity polymerase (NEB): a first PCR of the gRNA cassette (FP_gRNAlib/RP_gRNAlib), gel/PCR purification, then an indexing PCR (FP_index/RP_index) adding 6-bp per-mouse barcodes. Products were sequenced paired-end (PE150) by Novogene.

Day 56 was the final scheduled harvest and captured late CAR T cell recovery after the initial expansion phase. In this syngeneic E2a-PBX model, CD19-directed CAR T cell pressure can select CD19-negative relapse, with lineage switch reported in late relapses[65] and so week 8 was the practical latest timepoint that could be assessed.

##### Screen analysis

Amplicon reads were quality-trimmed with Trimmomatic, demultiplexed by mouse barcode and adapter-trimmed with Cutadapt. Guide reads were mapped to the screen library with MAGeCK. For each tissue and time point, guide abundance was compared with the pre-infusion CAR T-cell input from the corresponding screen. Gene-level enrichment and depletion were assessed using MAGeCK robust rank aggregation. Peripheral blood was excluded from these discovery comparisons because of inter-sample variability.

Figure 1b–d report gene-level results from the barcode-demultiplexed analysis. Figure 1e compares week-8 marrow and spleen positive-selection P values from the same MAGeCK analysis with control-guide normalization. Positive hits required a positive gene-level $\log_2$ fold change and a positive-selection FDR $< 0.10$. The week-2 and week-8 estimates were obtained relative to their respective inputs in separate screens. Panel f uses exact-match guide counts for five week-8 marrow samples keyed by sequencing run and barcode. For each gene, counts were summed over guides detected in the input, scaled by total non-targeting guide reads and compared with the screen-2 input ($\log_2$ with a 0.5 pseudocount).

##### In vivo human leukemia xenograft efficacy

NALM6-Fluc/GFP B-ALL was engrafted i.v. in NSG-SGM3-DKO-IL15 hosts (Jax 743720) and, in an independent model, Raji in NSG-DKO hosts (Jax 025216); NALM6 mice received human CD19.28z CAR T cells carrying OCT2, BATF2 or no transcription factor; the Raji comparison included OCT2 and CAR-only cells, with non-transduced controls. Tumor burden was followed by bioluminescence imaging and circulating CAR T cells by serial bleeds. NALM6: $5 \times 10^5$ tumor on day 0, $4 \times 10^5$ CAR T on day 4, n = 4-5 per arm; surviving mice were re-challenged with a second NALM6 dose on day 85 after tumor inoculation (day 81 after CAR T-cell infusion) alongside naive wild-type recipients, with no further CAR T infusion. Raji: $5 \times 10^5$ tumor on day -2, $3 \times 10^6$ CAR T on day 0, n = 4-5 per arm. Survival was compared by pairwise log-rank test; hazard ratios versus CAR-only were estimated by Firth-penalized Cox regression with profile-likelihood 95% confidence intervals. Per-mouse area under the CAR-count curve was compared by two-sided Welch t-test. NALM6 survival was censored at rechallenge.

#### Exploratory LAN-1 neuroblastoma xenograft

In the exploratory LAN-1 xenograft, NSG-DKO mice (Jax 025216) received $4 \times 10^6$ LAN-1 cells intravenously on day −8. On day 0, the 3 arms shown in Supplementary Fig. S3e–g received non-transduced T cells or $3 \times 10^6$ B7-H3 CAR T cells per mouse with or without OCT2 co-expression (4 mice per arm). Follow-up ended on day 75. We compared recorded time to endpoint between CAR arms by exact permutation log-rank test over all 70 assignments. In a post hoc sensitivity analysis, the OCT2 mouse that died on day 41 of a cause unrelated to tumor was censored. We integrated $\log_{10}$(blood CAR T cells per 100 µL + 1) by the trapezoidal rule over days 7–35 and compared mean AUCs between CAR arms by a two-sided exact permutation test over the same assignments. For each endpoint definition, hazard ratios for CAR plus OCT2 versus CAR alone were estimated by Firth-penalized Cox regression with profile-likelihood 95% confidence intervals.

### Clinical dataset reanalysis

#### OCT2 program

The OCT2 program was defined from bulk RNA-seq of human CD19 CAR T cells overexpressing OCT2 (*POU2F2*) compared with CAR-only controls after two and six rounds of antigen stimulation. Genes with adjusted $P < 0.05$ and $|\log_2 \text{ fold change}| > 0.5$ in the same direction in both stimulation conditions were retained, giving 212 increased and 246 decreased genes. *POU2F2* itself was removed from the increased set so that the score does not include the transgene, leaving 211 increased and 246 decreased genes (457 in total). The program is derived from overexpression and is not a chromatin-binding regulon; it is referred to as the OCT2 program throughout. The program was derived in vitro, independently of the clinical outcomes; analyses are reported as retrospective.

#### Clinical datasets

Three cohorts with single-cell RNA-seq and paired TCR-seq of the CAR T cell infusion product and later patient samples were analyzed:

Axi-cel, large B-cell lymphoma (Cao et al.; GEO GSE207192). CD8 T cells from 6 pre-infusion products (GSM7505070, GSM6281133, GSM6281134, GSM7505071, GSM6281135 and GSM7505073). All 6 accessions are listed in the GSE207192 sample records. The deposited pre-infusion sample for patient 048 (GSM7505072) yielded too few usable CD8 T cells. Day-14 blood was used in a separate sensitivity analysis. Patient 048 was excluded from Fig. 5.

SJCAR19, B-ALL, St Jude CD19-41BB CAR (Wilson et al.; NCT03573700; patients aged 21 years or younger; dbGaP phs002966). CAR+ CD4 and CD8 T cells from the manufactured product of 11 patients, with post-infusion CAR+ cells from blood and marrow up to day 180.

CARPALL, pediatric B-ALL (AUTO1; Anderson et al.; EGA EGAD00001010018, Zenodo 10.5281/zenodo.7937878). CAR+ T cells. Only P01 and P02 have an infusion-product sample in the deposited data, and only these two patients are used in Fig. 5. The other five sequenced patients (P03, P05, P06, P08, P09) were first sampled at month 1-3 post-infusion and are analyzed separately in Supplementary Fig. S5a.1, panels a,b.

The apheresis cohort in Fig. 5g and Supplementary Fig. S5b (CHOP CTL019, B-ALL) consists of bulk RNA-seq of sorted pre-manufacture T cell subsets (naive, stem cell memory, central memory, effector memory and effector), not infusion product (Chen et al., 2021; dbGaP phs002323). The multi-year cases in Supplementary Fig. S5 and Fig. 5e are Paruzzo LBCL patient P21 (Paruzzo et al., 2026; GEO GSE311890) and Melenhorst CLL patients PT1 and PT2 (Melenhorst et al.; dbGaP phs002931).

Fraietta CLL cohort (Fraietta et al., 2018; dbGaP phs001087) consists of bulk RNA-seq of CTL019 infusion products (mock-stimulated and CAR-stimulated) and leukapheresis from chronic lymphocytic leukemia patients, analyzed responders vs non-responders as in Doan et al.; the OCT2 program was scored by the per-gene z-score method with the same expression-matched random-set test.

#### Scoring

Cells with fewer than 200 detected genes were removed (CARPALL additionally excluded cells with 20% or more mitochondrial reads). Counts were library-size normalized to 10,000 per cell and log-transformed, within each patient for GSE207192 and CARPALL and across the whole object for SJCAR19 (Seurat NormalizeData). CARPALL cells were restricted to the authors’ CAR+ gate and SJCAR19 cells to CAR+ cells. For each cell, increased-gene and decreased-gene module scores were computed against expression-matched control genes (scanpy score_genes for GSE207192 and CARPALL; Seurat AddModuleScore for SJCAR19; control set size min(50, number of genes)), and the program score was the increased-gene score minus the decreased-gene score. Of the 457 genes, 451 (209 increased, 242 decreased) were detected and scored in GSE207192. Clones were defined by TCR beta CDR3, and each clone’s score was the mean over its cells in the scoring sample. Scores were standardised within each analysis, and effects are given per standard deviation. The two scoring implementations were not formally cross-calibrated, so the cohorts are analyzed separately and not pooled. POU2F2 transcript was quantified per clone as the mean normalized expression of POU2F2. The comparator programs were scored in the same way: a generic memory set (*TCF7*, *LEF1*, *SELL*, *IL7R*, *CCR7*, *MYB*) and the published 41-gene FOXO1 regulon (Doan et al., Supplementary Table 1); both are increased-gene sets only.

For the CHOP cohort (dbGaP phs002323), $\log_2$ TPM values were filtered to genes with mean TPM above 0.1 within each subset and z-scored per gene across samples of that subset; the sample score was the mean z of increased genes minus the mean z of decreased genes. The all-fractions score is each patient’s mean across available subsets. Matched random programs for this cohort were drawn from 20 expression-abundance bins within each subset.

#### Outcome

A product clone was classed as re-detected if its TCR beta CDR3 was found in any later blood or marrow sample from the same patient (among CAR+ cells for SJCAR19 and CARPALL). Only sequence identity was used; later expression did not enter the scoring. Follow-up differs between cohorts: the last routine axi-cel sample is day 21-30 (one patient was sampled to day 90), SJCAR19 samples extend to day 180, and only CARPALL has samples from months to years. Re-detection at the day 5-14 expansion peak indicates expansion rather than long-term persistence, so outcomes were also analyzed by follow-up window (Supplementary Fig. S5a). These windows were: re-detection in the peak window; re-detection in a later window; re-detection in a later window of clones not seen at the peak (new after peak); and landmark analyses restricted to clones seen at the peak. A clone counted as eligible for a window only if its patient was sampled in that window.

#### Statistics

Clone-level associations used logistic mixed models, re-detected ~ scaled score + log(clone size) + (1 | patient), fitted with lme4 glmer (nAGQ = 0, bobyqa optimizer). Here clone size is the number of cells in the clone in the scoring sample. The size-adjusted model is the primary analysis, because larger clones are more likely to be re-detected by chance. Results are odds ratios per standard deviation of score with Wald 95% confidence intervals and two-sided P values. Sensitivity analyses using nAGQ = 1 or treating patient as a fixed effect gave similar estimates (axi-cel OR 1.439, $\mathrm{P} = 2.8 \times 10^{-7}$; SJCAR19 OR 1.235, $P = 0.0024$). Single-patient analyses (Supplementary Fig. S5a.1, panel d) used ordinary logistic regression with the same covariates. Per-patient effects (Fig. 5e) are Cohen’s d (re-detected minus other clones, pooled SD) and are descriptive.

For matched random programs (Fig. 5f and the follow-up-window sensitivity analysis), 1,000 signed gene sets were drawn. Each OCT2 gene was replaced by a random gene from the same mean-expression bin, keeping the numbers of increased and decreased genes. Each set was scored and tested with the same outcome. The empirical two-sided P is $(k + 1)/(N + 1)$, where k is the number of random sets with an absolute statistic at least that of OCT2. In Fig. 5f the statistic is a patient-stratified score test. For the follow-up windows, both unstratified and patient-stratified empirical P values were computed; the source table reports both. No random set failed to fit.

Multiplicity across follow-up windows was handled by Holm adjustment across all 11 OCT2 windows analyzed (Supplementary Fig. S5a). Two further windows had 0 events (SJCAR19 day 90 or later) or 4 events in one patient (CARPALL month 36 or later), were uninformative and are shown as rows without estimates in Supplementary Fig. S5a.

In the CHOP cohort (Fig. 5g and Supplementary Fig. S5b), patients with B-cell aplasia lasting 6 months or longer (durable, $n = 33$) were compared with those whose B cells recovered earlier (short, $n = 27$). The 11 patients censored before 6 months were excluded from this comparison. For the pooled score, standardisation used all 71 patients before the outcome split. The comparison uses a two-sided Mann–Whitney test. Effect sizes are Cohen’s d with bootstrap 95% confidence intervals. The subset comparisons are not corrected across the five subsets. The effector memory result is exploratory: the Benjamini-Hochberg false discovery rate across the 40 subset-by-program tests in that analysis is 0.093. Time to B-cell recovery across all 71 patients (36 events) was analyzed by Cox regression on the standardised score.

#### Sensitivity analyses

Gene removal was used as a robustness test and does not change the signature. Removing HLA class II genes from the program weakened the late-window results (matched-random *P* 0.53 for axi-cel new after peak, patient-stratified; 0.070 for CARPALL month 12; 0.45 for SJCAR19 day 56 or later). Including patient 048 (day-14 blood) gave OR 1.45 (1.28-1.64), $P = 4.8 \times 10^{-9}$, in axi-cel. Including the five post-infusion-scored CARPALL patients gave OR 1.12 (0.92-1.36), $P = 0.25$ (Supplementary Fig. S5a.1, panel b).

#### Software

Python (scanpy) for single-cell scoring; R (lme4, ggplot2, patchwork, svglite) for models and figures. Data analysis pipelines and plotting code were written with the assistance of large language model tools (Claude Opus 4.8 and Claude Opus 5.5 (Anthropic) and GPT-6.2 via Codex (OpenAI)); all code was reviewed and run by the authors.

#### Exploratory chromatin profiling

Supplier OCT2 CUT&Tag and bulk ATAC-seq data were reanalyzed on a human reference genome without alternative contigs. The dataset contains one OCT2-overexpressing CAR T cell anti-OCT2 CUT&Tag library, an IgG control with low usable yield, and one ATAC-seq library per CAR-only and OCT2-overexpressing condition. Tracks and motifs are descriptive. Octamer/POU motif enrichment is not unique to OCT2, and accessibility overlap cannot establish antibody specificity. No replicated differential-accessibility test is claimed.

#### Statistics and software

In vitro data were analyzed in GraphPad Prism 10, Plotvera v1 and R, using t-tests and one-way or two-way ANOVA as appropriate, with Kaplan-Meier survival by log-rank test; data are mean +/- s.d. unless stated. Flow data were analyzed in FlowJo 10.10.0. Figurome, Plotvera and Gatecraft were used alongside these tools to support scientific illustration, data visualisation and review of flow-cytometry data. Screen analysis used Galaxy, Trimmomatic, Cutadapt, MAGeCK and R. Differential expression used DESeq2 with adjusted $P < 0.05$. Exploratory Hallmark gene-set enrichment used fgsea with FDR < 0.25. Clinical models used R with lme4, with survival and a Firth-penalized Cox package for the xenograft hazard ratios. Significance thresholds: $P < 0.05$, $P < 0.01$, $P < 0.001$, ****$P < 0.0001$.

#### Supplementary figures

S1. CRISPR activation screen and source checks.

S2. CD19 and B7-H3 CAR T-cell serial challenge and counts without added IL-2 or tumor.

S3. Mouse-level circulating CAR T-cell counts and weights, and exploratory LAN-1 xenograft.

S4. Gene expression, TPEX signatures, ATAC-seq and CUT&Tag.

S5. Clinical cohort and follow-up sensitivity analyses.

#### Extended main-figure notes

Fig. 1. An immunocompetent in vivo CRISPR activation screen identifies OCT2 at late persistence. a, Screen workflow and SAM activation complex. The mouse CD19 CAR T cell library targeted 1,610 transcription factors (8,050 targeting and 500 non-targeting guides). Screen 1 sampled weeks 2 and 4 and screen 2 sampled weeks 4 and 8. b, Ranked marrow $\log_2$ fold changes at week 2. c, Ranked marrow $\log_2$ fold changes at week 8. OCT2 ranked first for positive selection (FDR = 0.00495). d, Marrow $\log_2$ fold changes at weeks 2 and 8 relative to the respective screen inputs. In b–d, labeled factors are OCT2, BATF2, FOXO1, published T-cell-function factors and the two most extreme transcription factors at each end of the ranking. e, Week-8 positive selection in marrow versus spleen (MAGeCK positive-selection −log10 P, control-guide normalization, 1,605 transcription factors scored in both tissues). OCT2 ranked first in both tissues (marrow FDR = 0.00495, spleen FDR = 0.15). Grey, all other transcription factors; purple, published T-cell-function factors. f, Gene-level $\log_2$ fold change in each of five week-8 marrow samples relative to the screen-2 input, scaled by total non-targeting guide reads. Each row is one mouse; grey points show the 1,601 library transcription factors with input reads. Colored points show pooled fold changes for OCT2, BATF2 and FOXO1, calculated from summed guide counts. Thin violins show the distribution of 10,000 random pools of five input-detected non-targeting guides per mouse. The same normalization and 0.5 pseudocount were used for factors and control pools. OCT2 was above input in all five mice. The grey cluster at the far left comprises transcription factors with zero marrow reads.

Fig. 2. Human CAR T cell activity through repeated tumor challenge. a, CAR-transcription-factor co-expression construct. b, Repeated-challenge assay. c, OCT2 and BATF2 domain schematics. d, NALM6 tumor burden relative to baseline. Colored lines highlight the indicated construct and its median, with all measured trajectories in grey. e, Time to loss of tumor control at the 10-fold baseline threshold. Comparisons with CAR-only use matched donor-experiment records. f, Cumulative CAR T cell counts per donor-experiment record. Panels d–f use follow-up through stimulation 12. CAR-only, 13 records, OCT2, 10, and FOXO1 and BATF2, 7 each. g, Secreted-protein differences from matched CAR-only cells after 1 or 7 stimulations; stars indicate paired-test P values adjusted by the Holm procedure across the 2 construct comparisons for each analyte and stimulation condition; n.d. indicates no estimable paired test. There are 3 matched donor-experiments per construct/condition. IL-10 was increased in both stimulation conditions in the plotted paired comparisons; some measurements reached the upper quantification limit, precluding a resolved fold estimate. IFN-γ and IL-6 were extensively quantification-limited. All assay-limit flags accompany the source values; absent significance is not an equivalence test. h, Memory subsets and inhibitory-receptor measurements. Points denote donor-experiments. Each readout was analyzed by ANOVA with donor-experiment as a block and Dunnett adjustment across the 3 transcription-factor comparisons with CAR only. Percentages were log-transformed except for PD-1. All 9 tested factors and both tumor targets are in Supplementary Fig. S2a-e. Serial challenge, expansion and acute killing across CD28ζ, 4-1BBζ and CD28-OX40ζ backbones are in Supplementary Fig. S2f–i. Supplementary Fig. S2o–q shows B7-H3 CAR T-cell serial challenge with LAN-1 across 4 donors.

Fig. 5. An OCT2-associated program is linked to subsequent clinical CAR T cell clonal re-detection. a, Product single-cell RNA/TCR profiling and subsequent tracking in the same patient. b, OCT2 transcript detection (65% of product cells with no detected transcript) and the 457-gene signature score (upregulated minus downregulated module scores, each relative to expression-matched controls). The program comprised 211 increased and 246 decreased genes, excluding *POU2F2*. 451 program genes were detected in the axi-cel matrix. c, Clone-size-adjusted logistic mixed models with patient random intercepts: axi-cel, 7,485 CD8 clones and 541 re-detected, OCT2 program OR 1.44 per SD (95% CI 1.25-1.65), $p = 3.0 \times 10^{-7}$; SJCAR19, 11 patients, 95,140 clones and 261 re-detected, OR 1.23 (1.08-1.41), $P = 0.0026$. *POU2F2* transcript did not show a positive association. d, Clone scores in SD units by re-detection in axi-cel, SJCAR19 and CARPALL, with clone-size-adjusted estimates. The axi-cel analysis used 6 pre-infusion products. e, Per-patient Cohen’s d and clone-size-adjusted re-detection models. Paruzzo P21 compares peak blood against 9.3-year follow-up in one patient (adjusted OR 1.25, 95% CI 1.11–1.42). CARPALL includes product samples from P01/P02 only (2,873 clones, 64 re-detected), OR 1.32 (0.98-1.78), $P = 0.063$. f, Patient-stratified matched-random test, 1,000 expression-matched programs: $z = 5.53$, two-sided empirical $p = (7 + 1)/1,001 = 0.0080$. g, CHOP CTL019 pre-manufacture apheresis score averaged across available sorted T-cell fractions. Durable B-cell aplasia (at least 6 months, $n = 33$) was compared with earlier recovery ($n = 27$). The estimate is Cohen’s d with a bootstrap 95% confidence interval and two-sided Mann–Whitney $P = 0.020$. The matched random-set $P = 0.12$. Eleven patients censored before 6 months were excluded from this comparison. h, Fraietta CLL CTL019 infusion product. The OCT2 score was nominally higher in responders ($n = 8$) than in non-responders ($n = 26$). Follow-up windows and sorted-subset analyses are shown in Supplementary Fig. S5a,b.

**Fig. S1. CRISPR activation screen and source checks.**

a–b, Sequencing representation and original library validation. The first plate shows raw guide-count distributions, the fraction of reference sequences detected, the fraction of reads mapped, and the Gini coefficient of guide counts by run. The second shows the SAM activation system, representative target activation, and archived library construction and coverage checks.

c, Screen and tissue comparisons. Scatterplots show gene-level $\log_2$ fold changes relative to each screen's own input. Pearson r and the numbers of matched genes are shown where indicated. Spleen trajectories for FOXO1, BATF2, and OCT2 show individual guides (thin lines) and their means (thick lines), with the library in gray.

d–e, Gene ranks for screens 1 and 2 by time point and tissue. All genes are plotted in order of $\log_2$ fold change. Labels identify tested and published comparator TFs, and black rings denote direction-matched FDR $< 0.10$.

f, Screen effects for the 56 inventory TFs represented in the library, with the 9 human follow-up TFs at the top. Marker size gives absolute $\log_2$ fold change. Filled markers indicate enrichment, open markers depletion, and black rings indicate archived positive-selection FDR $< 0.10$. Table S1 lists the study context and interventions for 84 transcription factors, comprising 78 literature entries and 6 from this study.

g–h, Marrow guide-level results for the 9 human follow-up TFs. In g, thin lines show each of 5 guides per TF, thick lines show their arithmetic mean, and gray lines show the library. Each screen is scaled to its own input. In h, ticks show the 5 guides per TF and gray densities show the library, scaled to unit height.

### S1a-b Screen design and QC (1/2)

**| Screen system and sequencing QC | 1/2**

**Screen supplement | library representation and sequencing QC**

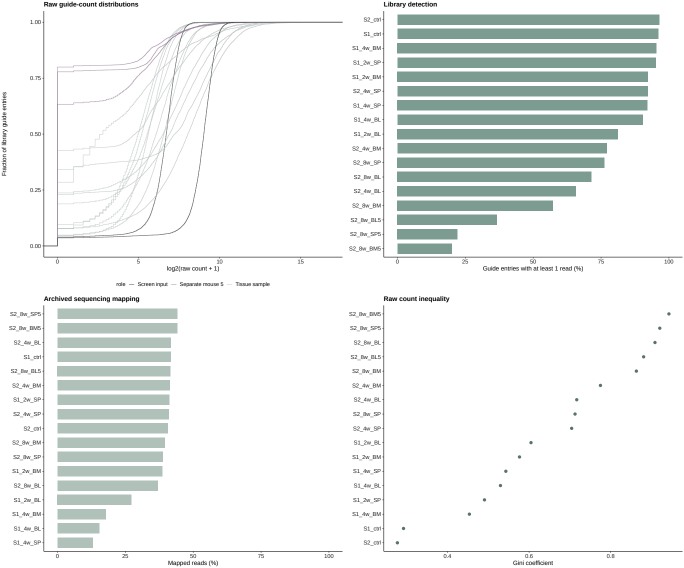



Sequencing QC and raw-count QC are distinct measures. Cell coverage, transduction and per-mouse allocation require their own primary records.
Controls remain separate for screen 1 and screen 2; mouse-5 sensitivity samples remain separately identified.

Sequencing representation is not recovered-cell coverage. Inputs are pre-infusion samples, not the plasmid library.

### S1a-b Screen design and QC (2/2)

#### | Source validation and library QC | 2/2

##### a SAM activation mechanism

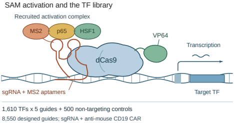


##### b Target activation (source images)

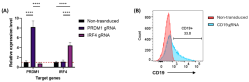


#### Screen supplement | original library construction and source QC

**Library: 1,610 TFs planned; 5 guides per TF; non-targeting controls**

Archived reference: 8,550 IDs; 8,479 unique guide sequences; 71 duplicate-sequence entries.

500 non-targeting IDs in the reference; thesis text says 501. 1,609 distinct targeting labels in reference.

##### a Library complexity: original source image

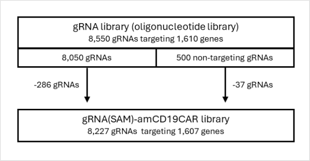


##### b Abundance and plasmid-to-cell comparison: original source image

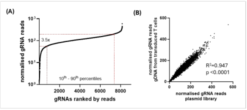


Source reports 323/8,550 guides lost; plasmid/cell $R^2$=0.947. These statistics have not been independently recomputed.

Original count tables are required for editable reconstructions. Image reproductions retain the source labels.

Source-reported measurements. Original gating, replicate data and plasmid/cell count records remain unresolved.

### S1c Week-4 and tissue comparisons

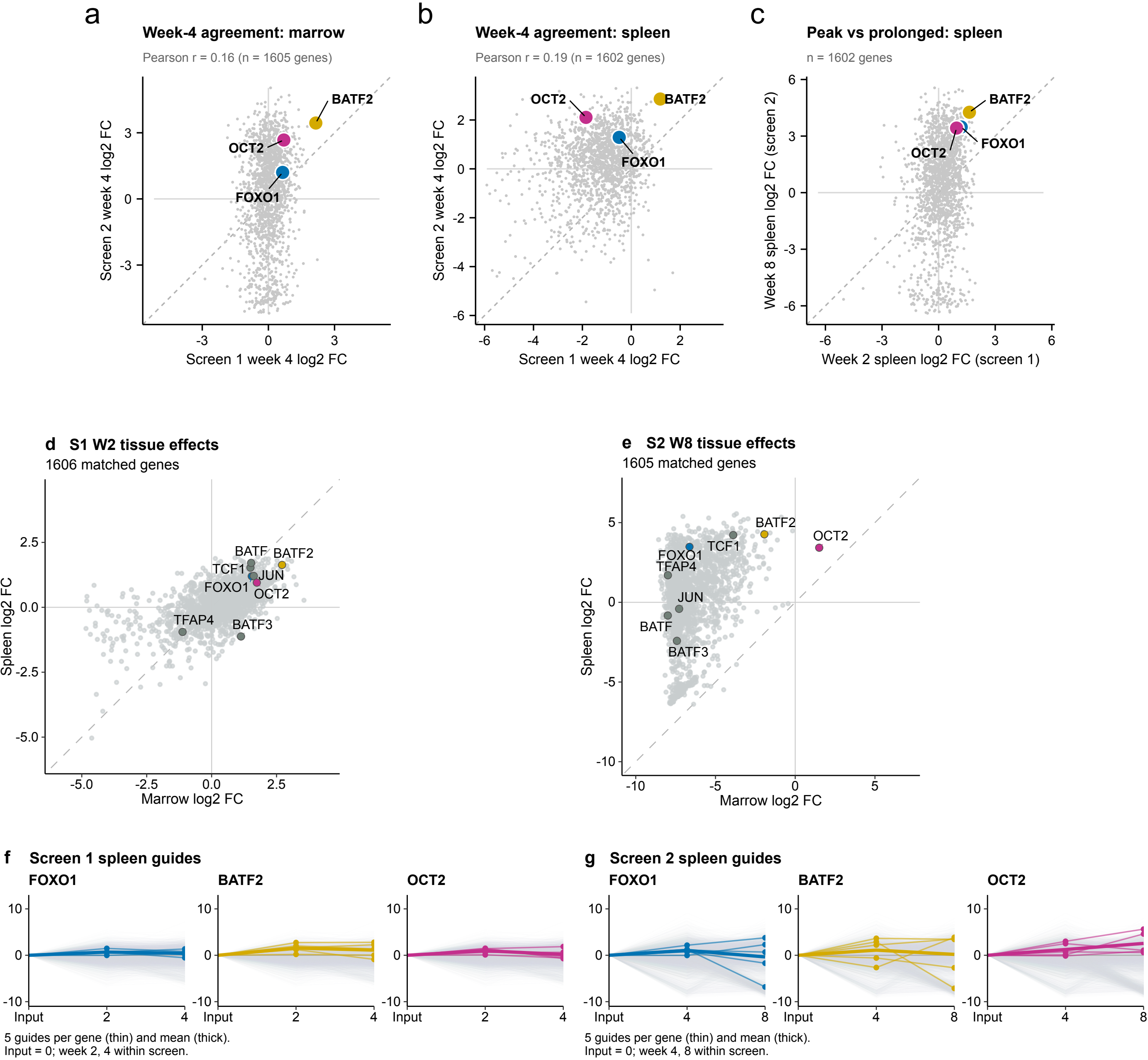

### S1d-e Candidate ranks (1/2)

#### | Candidate context | Screen 1

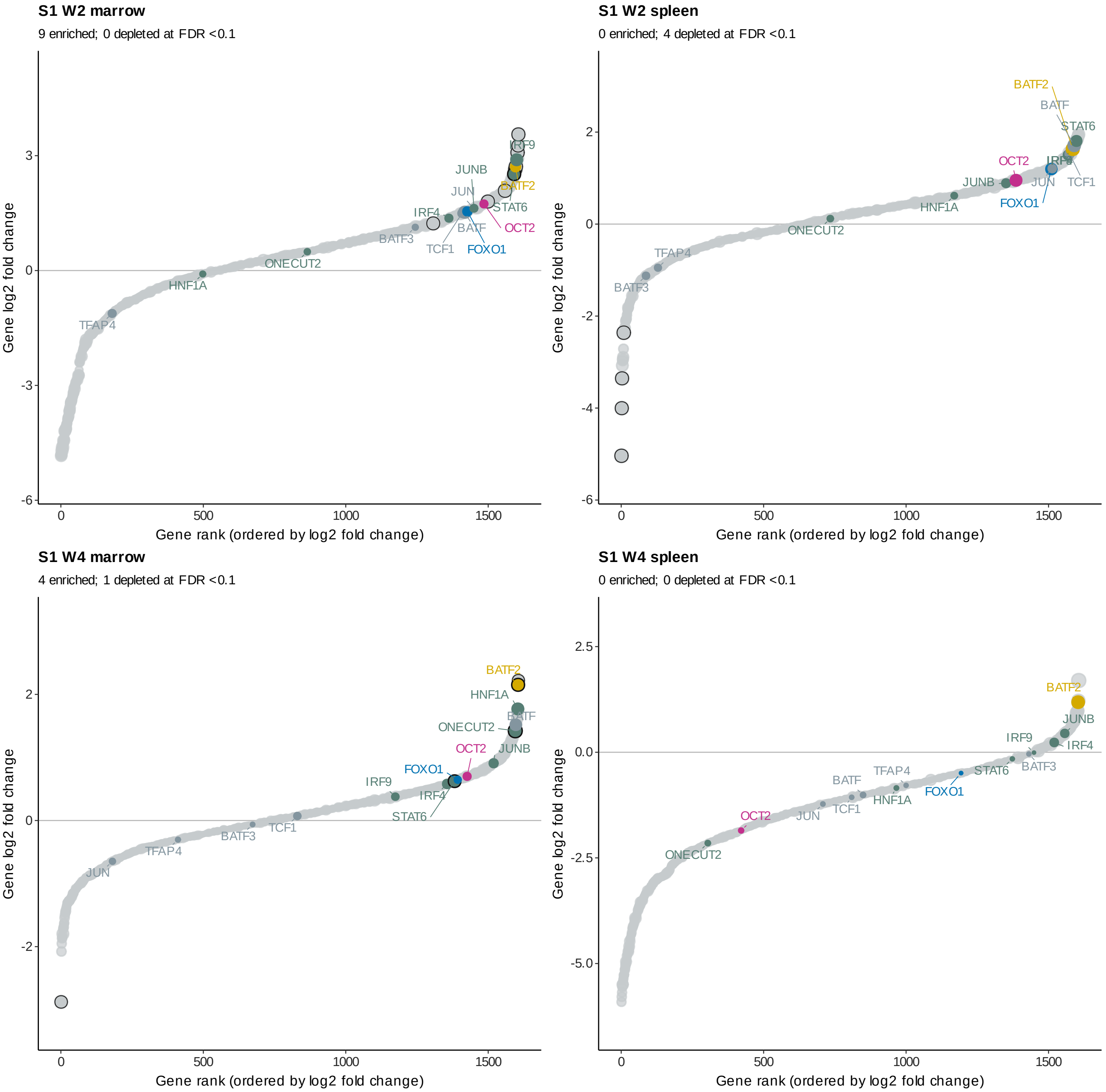


Labels: all 9 tested TFs + main published comparators, regardless of significance. Black ring: directional FDR <0.1.
All genes retained; the complete 56-gene contextual label atlas is supplied separately.

### S1d-e Candidate ranks (2/2)

#### | Candidate context | Screen 2

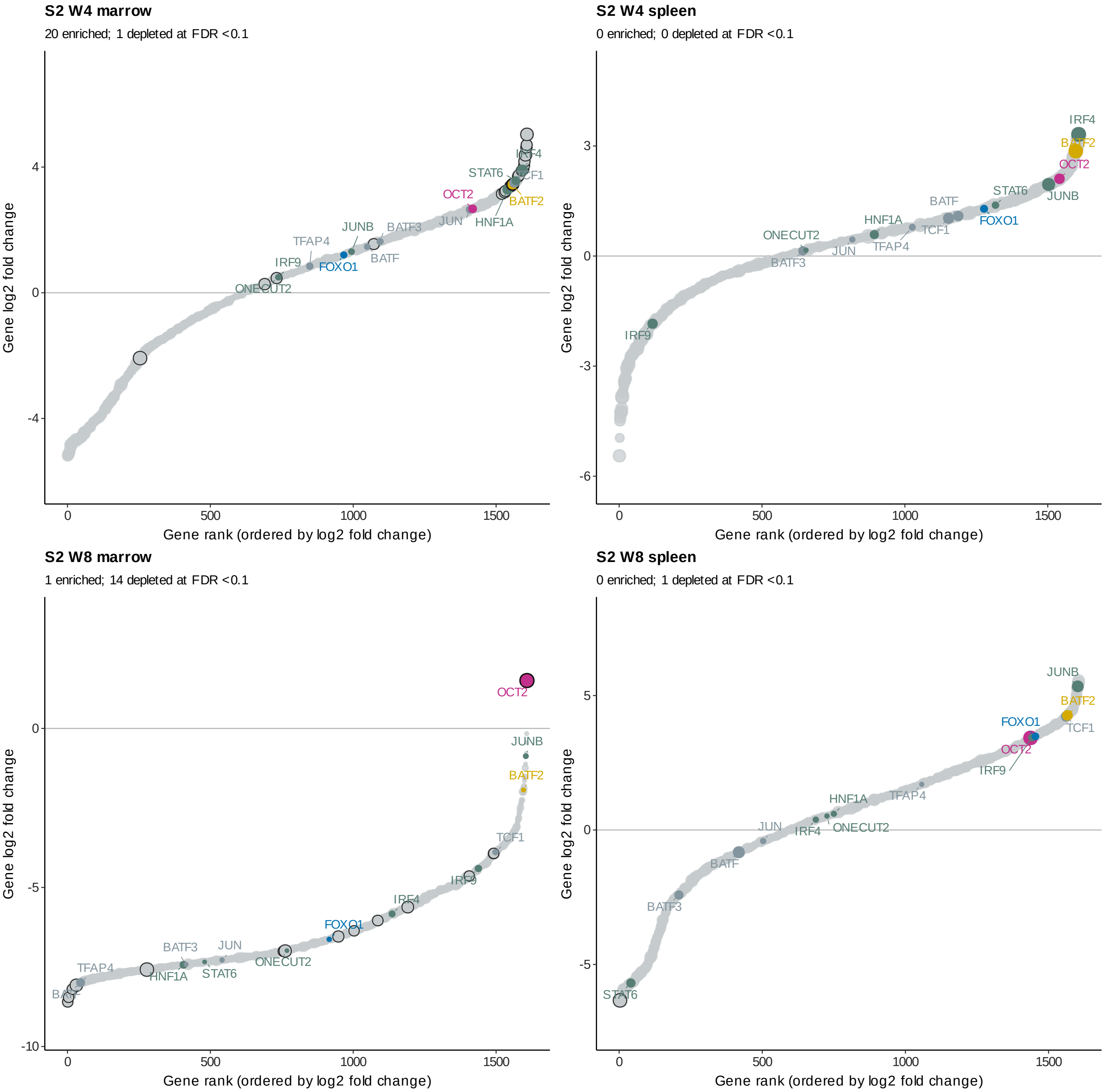


Labels: all 9 tested TFs + main published comparators, regardless of significance. Black ring: directional FDR <0.1.
All genes retained; the complete 56-gene contextual label atlas is supplied separately.

### Fig. S1f. Published and tested transcription factors (1/2)

The first 9 rows are the human follow-up factors.

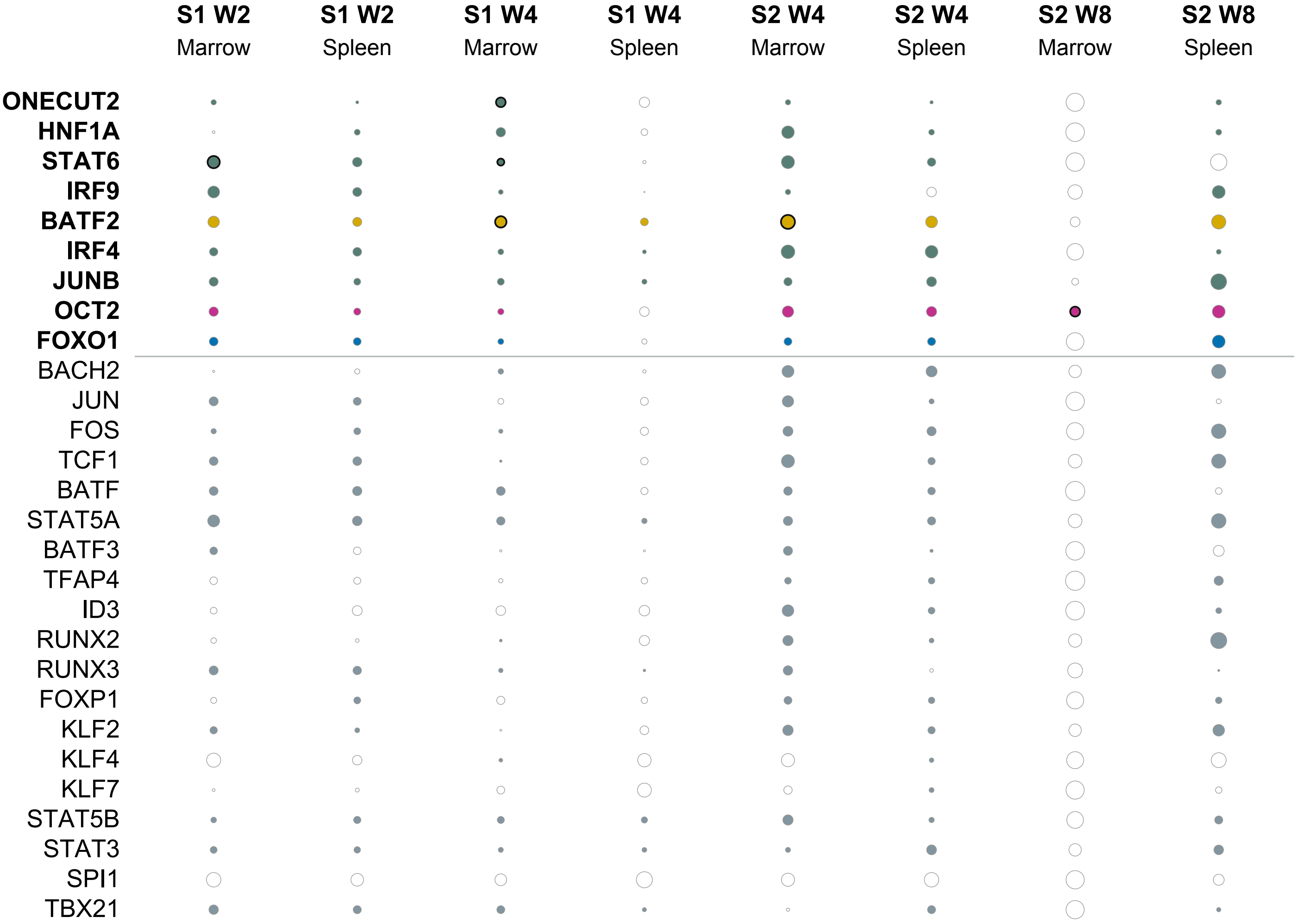


Filled = enriched. Open = depleted. Black ring = positive-selection FDR < 0.10.

Marker size indicates absolute log2 fold change.

### Fig. S1f. Published and tested transcription factors (2/2)

Published inventory factors, continued.

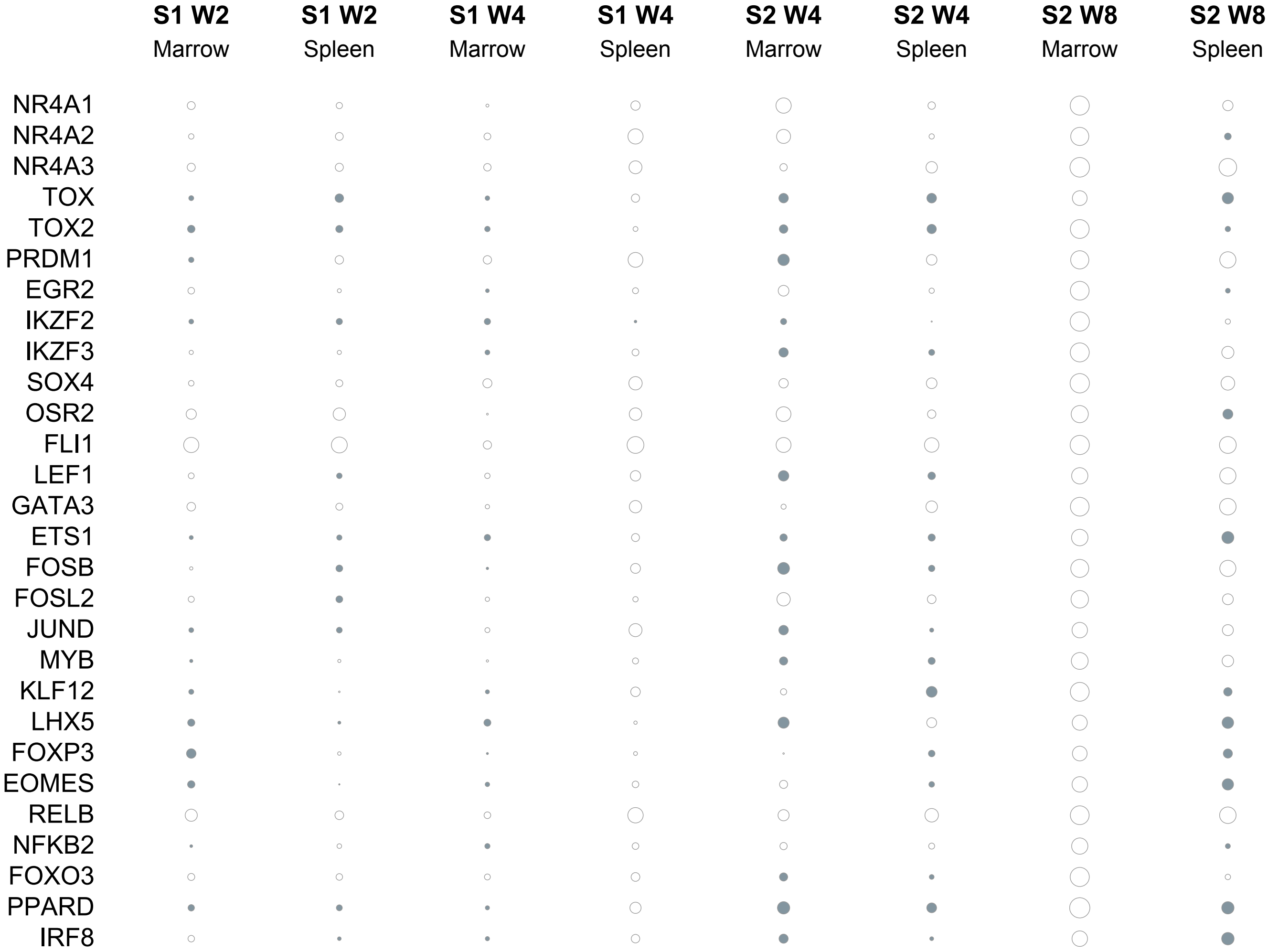


Filled = enriched. Open = depleted. Black ring = positive-selection FDR < 0.10.

Marker size indicates absolute log2 fold change. 1 4 8

### S1g Marrow guide trajectories

**| All tested TF guides | BM**

Adjacent panels: S1 / S2. Thin colour: 5 guides. Thick colour: arithmetic mean. Grey: full library.

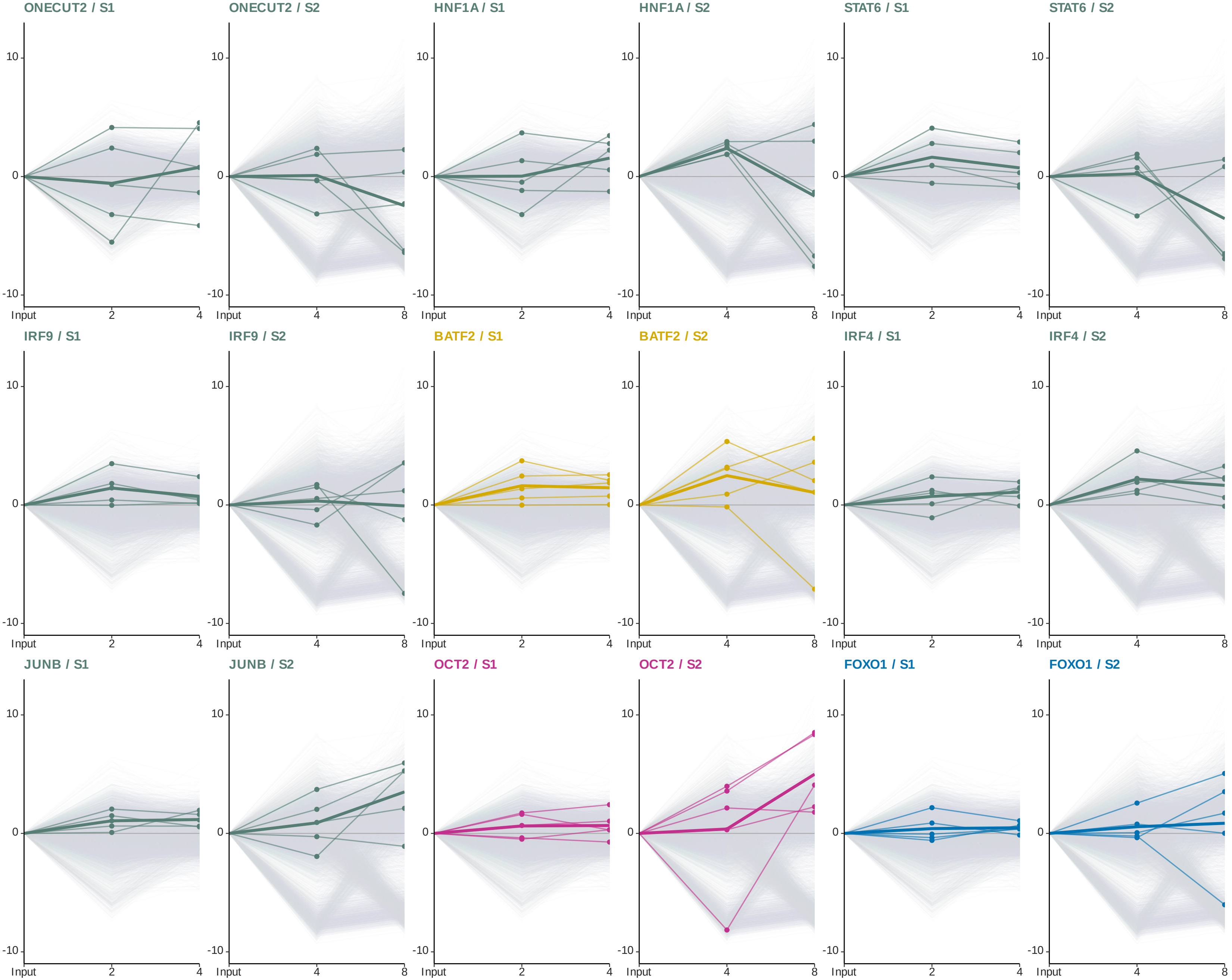



Each screen versus its own input; input 0 is defined. Same y range throughout; guides are perturbations, not biological replicates.
S1: input, W2, W4. S2: input, W4, W8. All represented published-gene trajectories are in the full atlas.

### S1h Marrow barcode distributions

**| Tested candidate guide barcodes | BM**

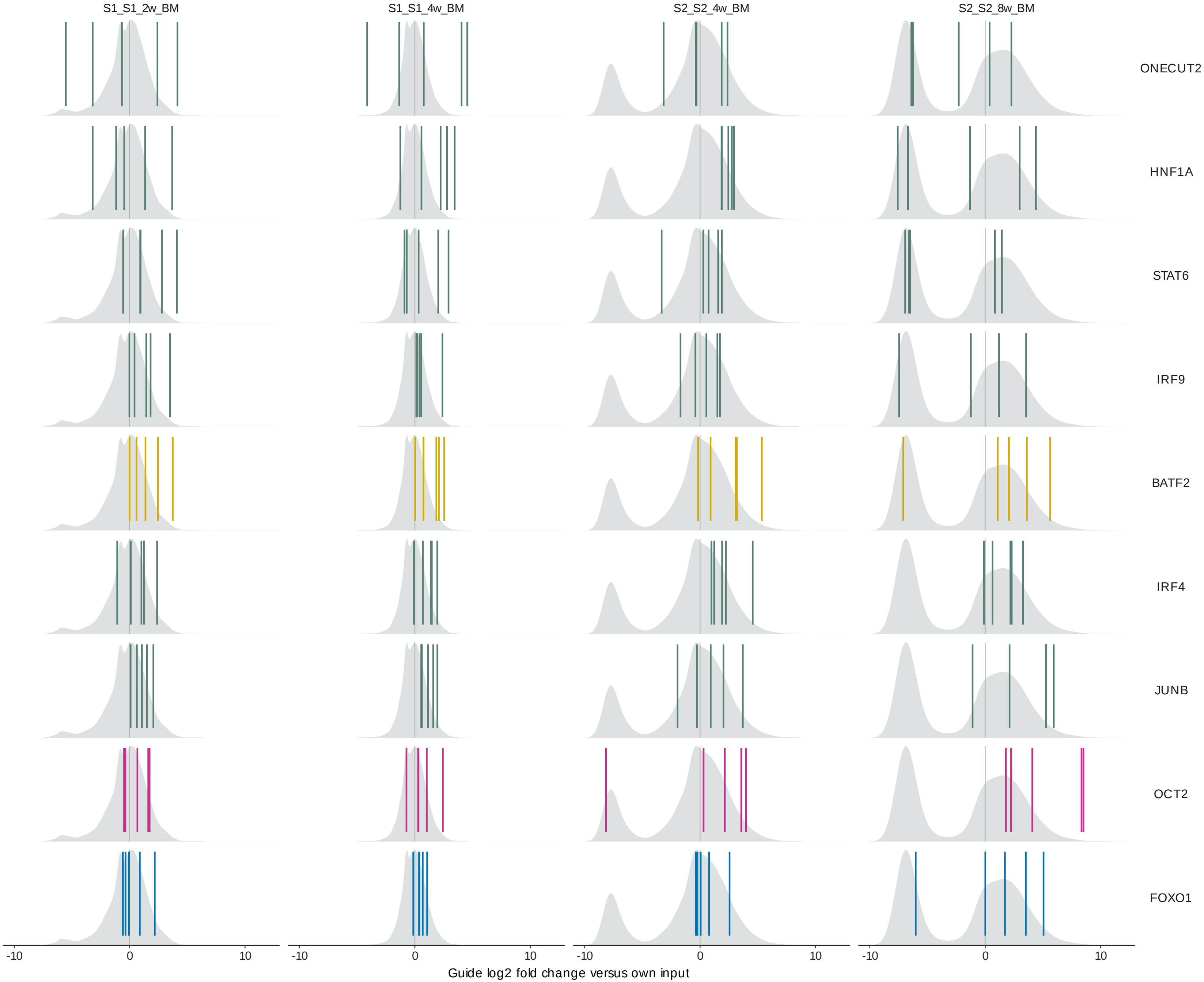


Each coloured tick is 1 of 5 guides; grey density is the full library, scaled to height 1.
Same observations as S4, supplied as a complementary view; not independent evidence.

**Fig. S2. Serial tumor challenge and CAR T cell counts without added tumor or IL-2.**

a–e, Repeated challenge with NALM6 (a,c) or SupT1.CD19 (b,d). a,b, Donor-level tumor survival trajectories. c,d, Fraction of cultures retaining tumor control by construct. e, Numbers of donors contributing to the trajectory and endpoint analyses.

f–i, 4-1BBζ CAR T cells against NALM6. f, Tumor burden relative to baseline, with the tenfold threshold indicated. g, Fraction of cultures retaining tumor control. Tick marks indicate censoring. h, Cumulative CAR T cell expansion. In f and h, thin lines show donor trajectories and thick lines show medians for the highlighted construct. i, Tumor killing after 24 h at the indicated effector-to-target ratios, mean ± SEM.

j, Memory subsets and inhibitory receptors on CD8+ CAR T cells after 5 SupT1.CD19 stimulations (4 donor-experiments per construct). Individual donor-experiments and medians are shown. Donor-blocked ANOVA was performed for each readout with Dunnett adjustment for the 3 comparisons with CAR alone. Percentages were log-transformed except for PD-1. The stacked memory bars are descriptive.

m–n, CD19 CAR T cell counts in culture without tumor or added IL-2. m, Individual counts and arithmetic means for CAR alone and CAR + OCT2. The dashed line indicates the starting count. n, Mean counts as percentages of the starting count for the constructs shown (3 measurements per group and time point).

o–q, B7-H3 CAR T cell serial challenge with LAN-1 cells (4 donors). o, Tumor survival, with the 20% threshold marked. p, Fraction of cultures retaining tumor control. Loss was defined as survival above 20% through the final evaluable round. Follow-up ended at round 6. The plotted comparison uses the unstratified log-rank test. q, CAR T cell counts. Highlighted traces in o and q denote individual donor trajectories for the named construct.

S2a-e

### | Every tested construct, both tumour targets

#### a NALM6 donor trajectories

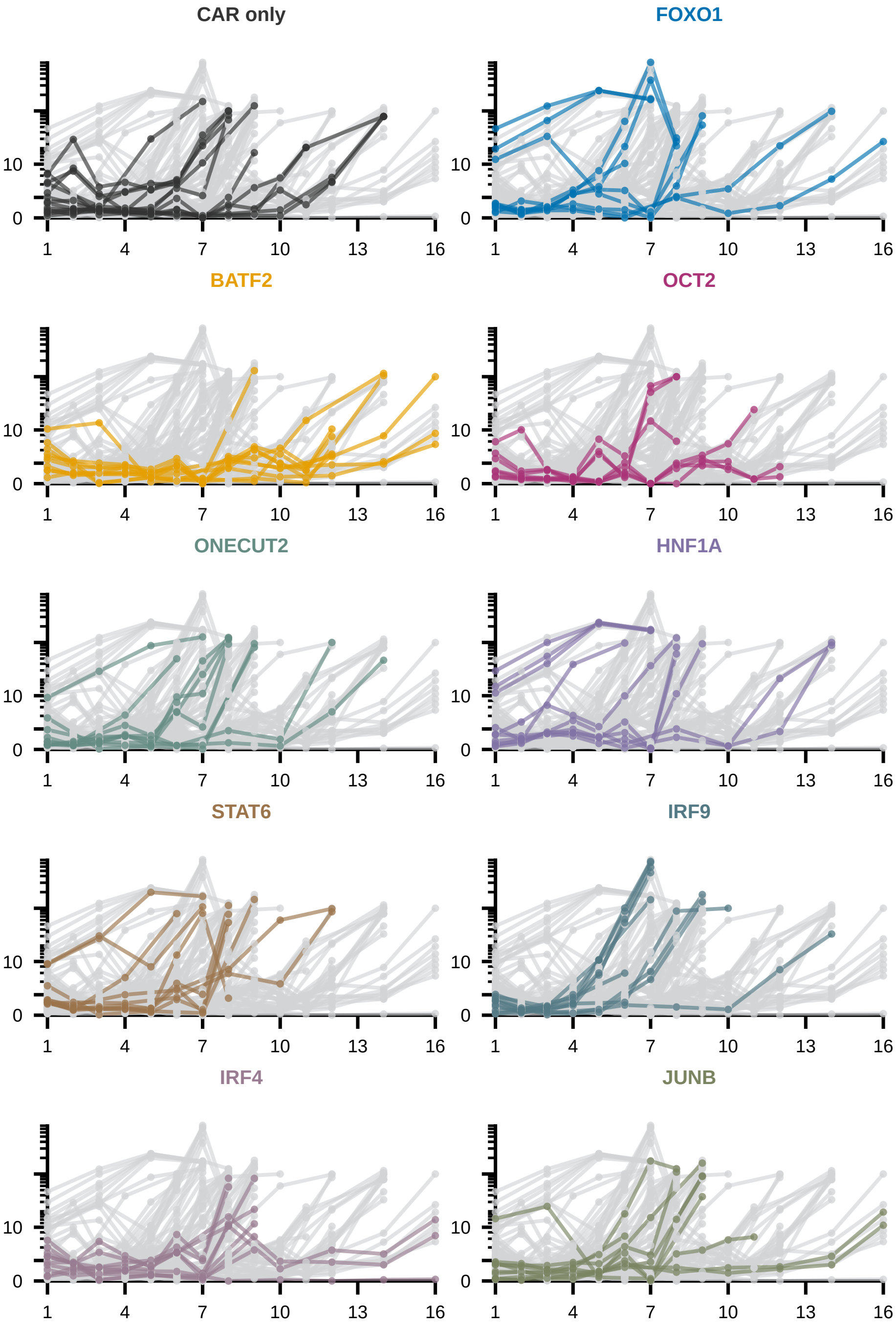


#### b SupT1.CD19 donor trajectories

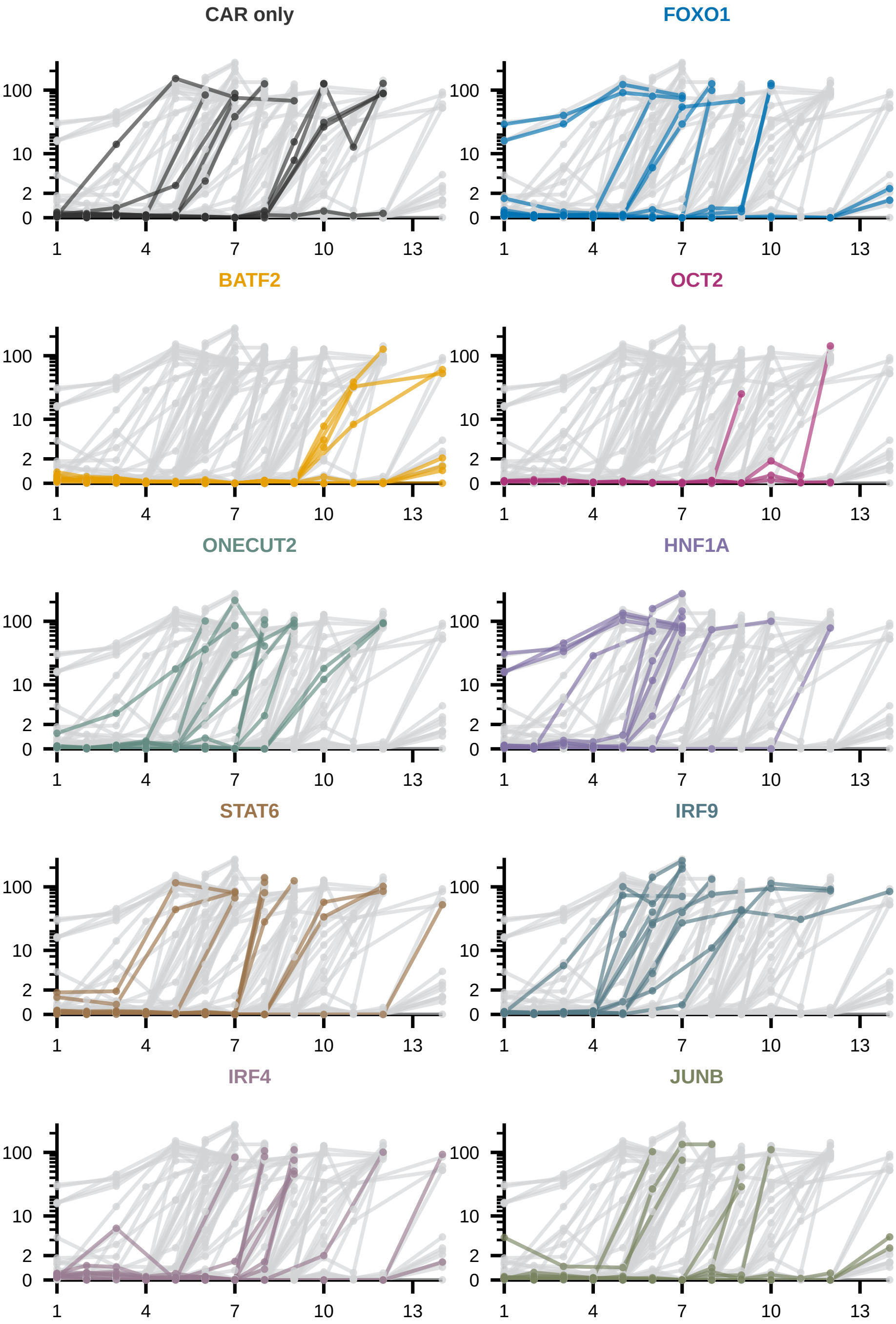


All trajectory panels: x = stimulation round; y = tumour survival (source values). Each line = 1 donor; units unconfirmed.

#### c NALM6 | all constructs

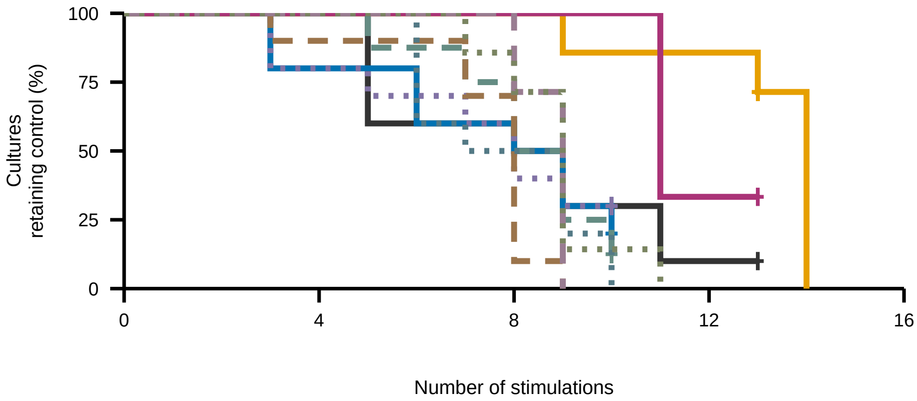


#### d SupT1.CD19 | all constructs

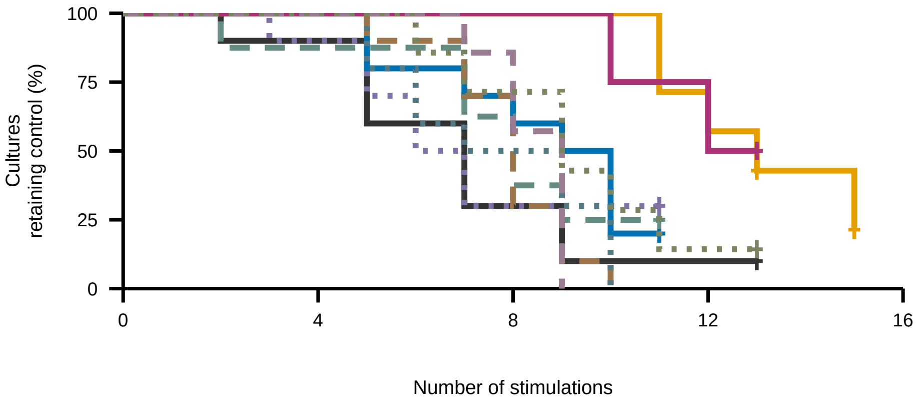


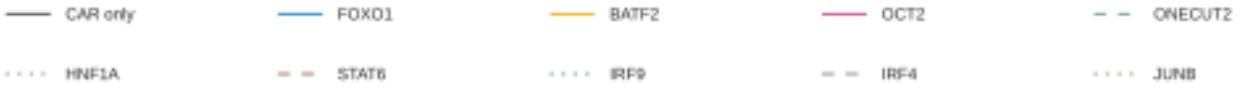


#### e Tested set and donor coverage (trajectory donors / endpoint donors)

CAR only: N 13/10; S 10/10 | reference

FOXO1: N 10/10; S 10/10 | literature + tested

BATF2: N 10/7; S 10/7 | screen follow-up

OCT2: N 7/3; S 4/4 | screen follow-up

ONECUT2: N 10/8; S 10/8 | screen follow-up

HNF1A: N 10/10; S 10/10 | screen follow-up

STAT6: N 10/10; S 10/10 | screen follow-up

IRF9: N 10/10; S 10/10 | screen follow-up

IRF4: N 10/7; S 10/7 | follow-up; literature overlap

JUNB: N 10/7; S 10/7 | screen follow-up

S2f-i

### 4-1BBζ CAR T cells against NALM6

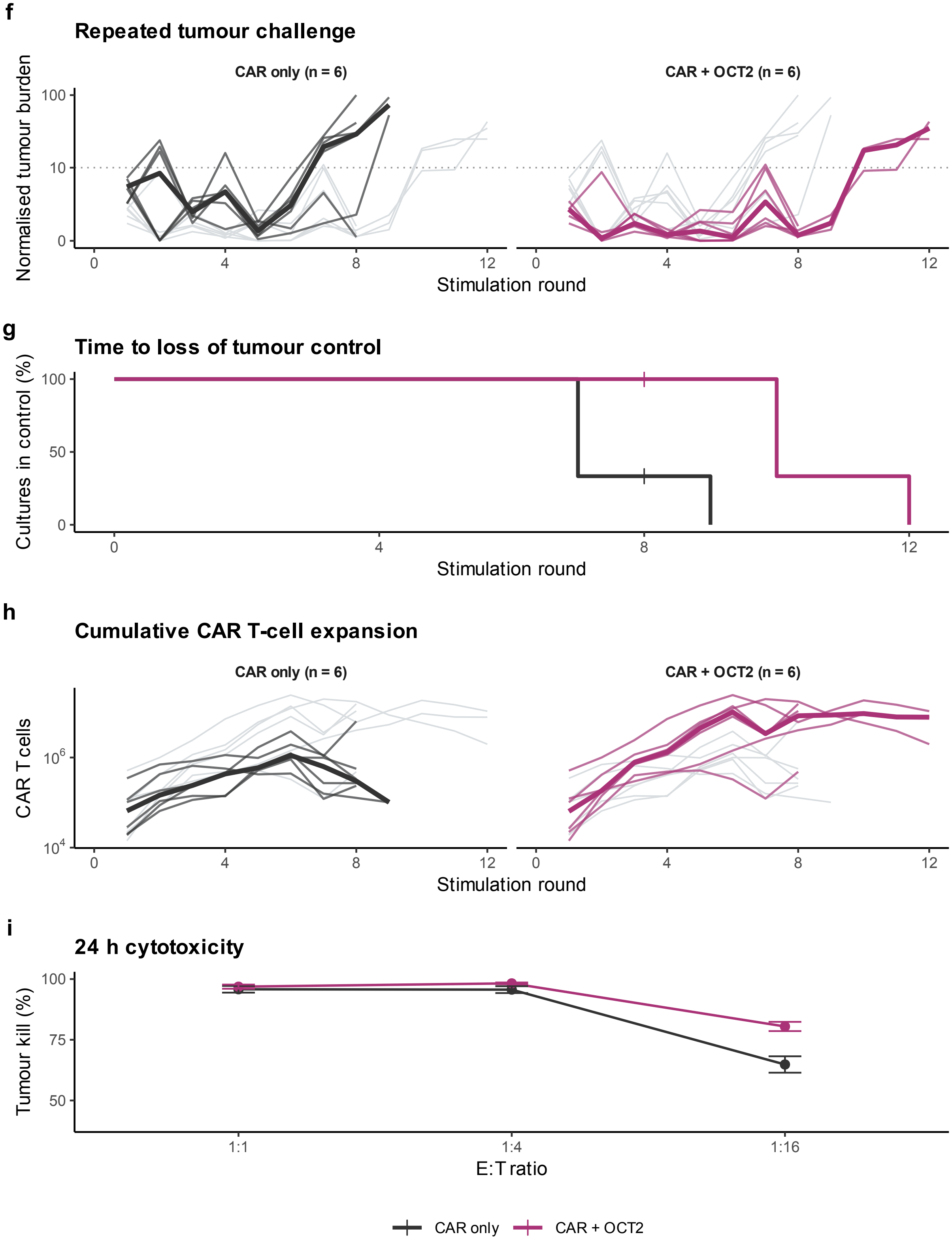

Supplementary Fig. S2j

### CD8+ CAR T cell phenotype after SupT1.CD19 serial challenge

**j**

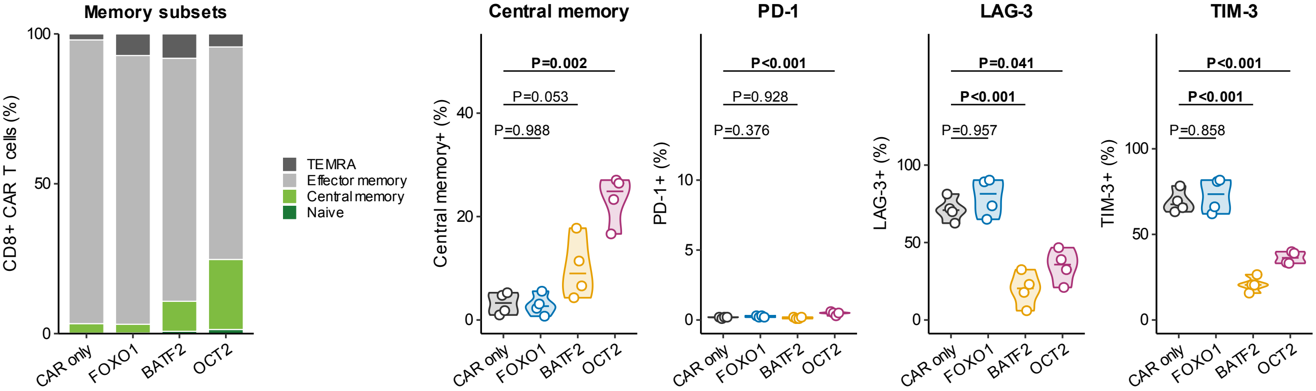


j, Memory subsets and inhibitory receptors on CD8+ CAR T cells after 5 stimulations with SupT1.CD19 (4 donor-experiments per construct; violins with medians, points are donor-experiments). Donor-blocked ANOVA for each readout (log percentages except raw PD-1) with Dunnett adjustment across the 3 comparisons with CAR only.

**Supplementary Fig. S2m–n**

### CD19 CAR T cell counts without tumour or added IL-2

#### m CAR-only and CAR + OCT2

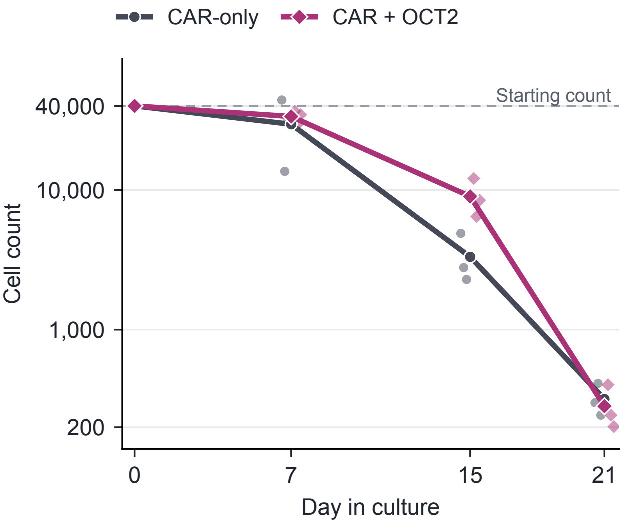


#### n Constructs shown

Mean cell count (% of day 0)

| | Day 7 | Day 15 | Day 21 |
|---|---|---|---|
| **CAR-only** | 73.9 | 8.3 | 0.8 |
| **CAR + OCT2** | **84.0** | **22.5** | **0.7** |
| BATF2 | 87.8 | 21.8 | 0.6 |
| FOXO1 | 52.4 | 9.8 | 0.8 |
| HNF1A | 27.4 | 23.5 | 0.7 |
| IRF4 | **140.9** | 9.8 | 0.9 |
| IRF9 | 71.3 | 20.5 | 0.6 |
| JUNB | 48.4 | 11.2 | 0.5 |
| ONECUT2 | 54.1 | 12.0 | 0.7 |
| STAT6 | 64.8 | 24.1 | 0.9 |

m, Flow cytometric counts of CD19 CAR T cells cultured in complete RPMI without tumour cells or added IL-2. Faint points show individual counts (3 per group per time point), offset slightly for visibility. Lines connect arithmetic means. The dashed line marks the starting count of 40,000 cells. n, Mean cell counts as percentages of the day 0 count for the constructs shown. Warm shading marks a mean above baseline. IRF4 exceeded baseline in all 3 replicates on day 7. Every replicate was below baseline by day 15.

### Supplementary Fig. S2o–q | B7-H3 CAR T-cell serial challenge with LAN-1 (4 donors)

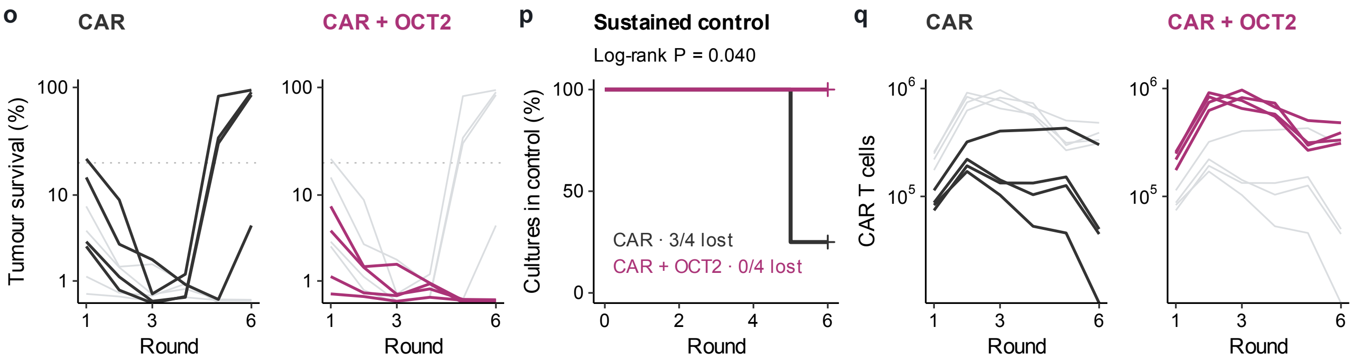

**Fig. S3. Mouse-level CD19 CAR T cell measurements and exploratory LAN-1 xenograft.**

a–b, Circulating CAR T cells in the NALM6 xenograft by mouse (a), with OCT2 trajectories shown separately through rechallenge (b). c–d, Body weight relative to baseline by mouse (c) and by treatment arm (d).

e, Schedule of LAN-1 inoculation, B7-H3 CAR T cell infusion, blood collection, and follow-up (4 mice per arm shown). Controls received non-transduced T cells.

f, Time to tumor endpoint in the day-75 censoring sensitivity analysis. The plotted analysis treats the day-41 event in the OCT2 arm as censored. Tick marks indicate censoring. The hazard ratio compares CAR + OCT2 with CAR alone.

g, Area under the curve of $\log_{10}$(circulating CAR T cell count per 100 µL + 1) over days 7–35. Symbols show individual mice and horizontal bars show arm means. The P value is from the exact permutation test comparing the two CAR arms.

# S3

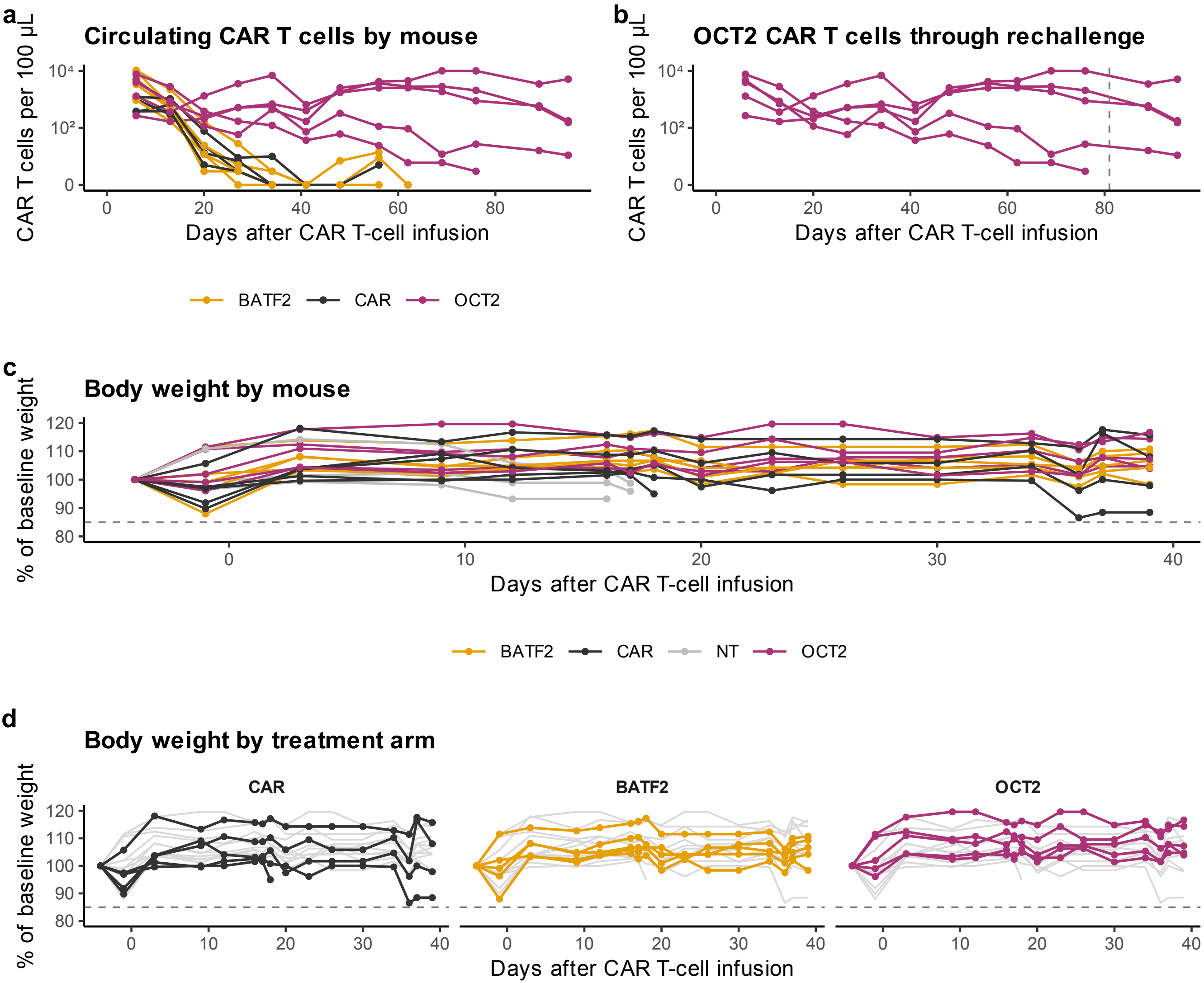


a
Circulating CAR T cells by mouse
CAR T cells per 100 µL
$10^4$
$10^2$
0
0 20 40 60 80
Days after CAR T-cell infusion
BATF2
CAR
OCT2
b
OCT2 CAR T cells through rechallenge
CAR T cells per 100 µL
$10^4$
$10^2$
0
0 20 40 60 80
Days after CAR T-cell infusion
c
Body weight by mouse
% of baseline weight
120
110
100
90
80
0 10 20 30 40
Days after CAR T-cell infusion
BATF2
CAR
NT
OCT2
d
Body weight by treatment arm
% of baseline weight
120
110
100
90
80
CAR
0 10 20 30 40
BATF2
0 10 20 30 40
OCT2
0 10 20 30 40
Days after CAR T-cell infusion

### Supplementary Fig. S3e–g | Exploratory B7-H3 CAR T-cell LAN-1 xenograft (4 mice per arm)

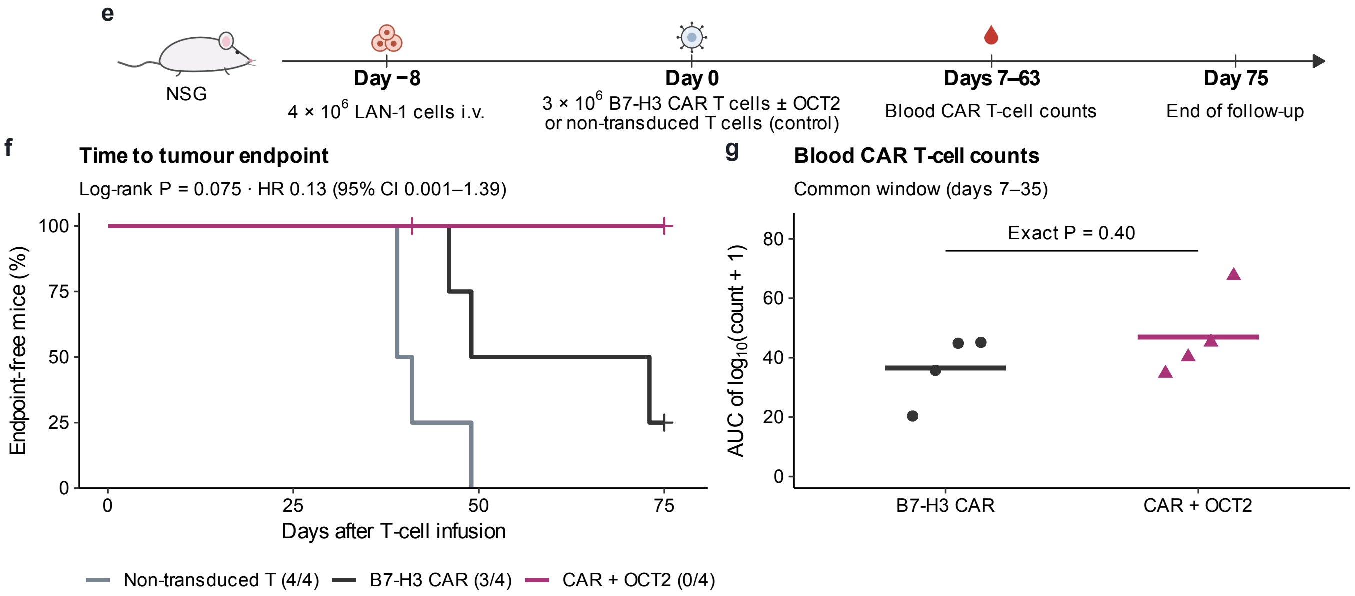

**Fig. S4. Transcriptional and chromatin profiling after repeated stimulation.**

S4.1 and S4.4, a–e, Mean gene z-scores for the original memory, exhaustion, effector, fatty-acid oxidation, and glycolysis panels. f, Number of available genes for each score. Lines join paired donors. OCT2 and BATF2 comparisons are shown separately. The 2- and 6-stimulation experiments included 4 and 3 paired donors, respectively.

S4.2 and S4.5, Hallmark gene set enrichment for OCT2 or BATF2 versus CAR alone after 2 or 6 stimulations. Points show normalized enrichment scores (NES), with FDR indicated by the key. S4.3 and S4.6, Transcript abundance for IL5, IL13, IL10, TOX, TCF7, LAG3, IFNG, and GZMB across matched donors, shown as $\log_2(\text{CPM} + 1)$.

S4.7, Published signatures across both stimulation series. a, NES for all 26 gene sets ordered by source study. Circles denote 2 stimulations and diamonds 6. Filled symbols denote FDR $< 0.05$. b, Paired donor scores for the sets shown in Fig. 4d, expressed as the mean gene z-score. c, Six selected transcripts after 6 stimulations, with paired donors connected and fold changes from DESeq2.

S4.8, Enrichment of the Galletti TPEX-versus-stem-like/central-memory CD8 signature after 6 stimulations. Genes are ranked by their OCT2-versus-CAR19 Wald statistic. Ticks identify signature genes.

S4.9, CUT&Tag and ATAC-seq library quality, OCT2 motif discovery and enrichment, overlap with published B-cell OCT2 ChIP-seq peaks, IgG comparison, peak proximity to OCT2-responsive genes, and ATAC signal and insertion profiles at octamer sites. Tracks show selected OCT2-induced loci. S4.10, Association between OCT2 peak proximity and differential expression, the fraction of differentially expressed genes by peak rank, and peak annotations for selected genes.

S4.11–S4.12, CUT&Tag and ATAC-seq tracks for selected genes and for the 18 differentially expressed genes with the strongest nearby OCT2 peaks. Peak calls, scales, and any locus qualifications are indicated on the plates.

S4.13, Gene-level OCT2 $\log_2$ fold changes after 2 and 6 stimulations for genes tested in both comparisons. S4.14, Abundance of CD62L, TCF7, TOX, and CD39 transcripts after 2 and 6 stimulations, with donor values and means. S4.15, RNA-seq principal component analysis for each stimulation series. Color identifies the construct and shape identifies the donor.

# S4.1

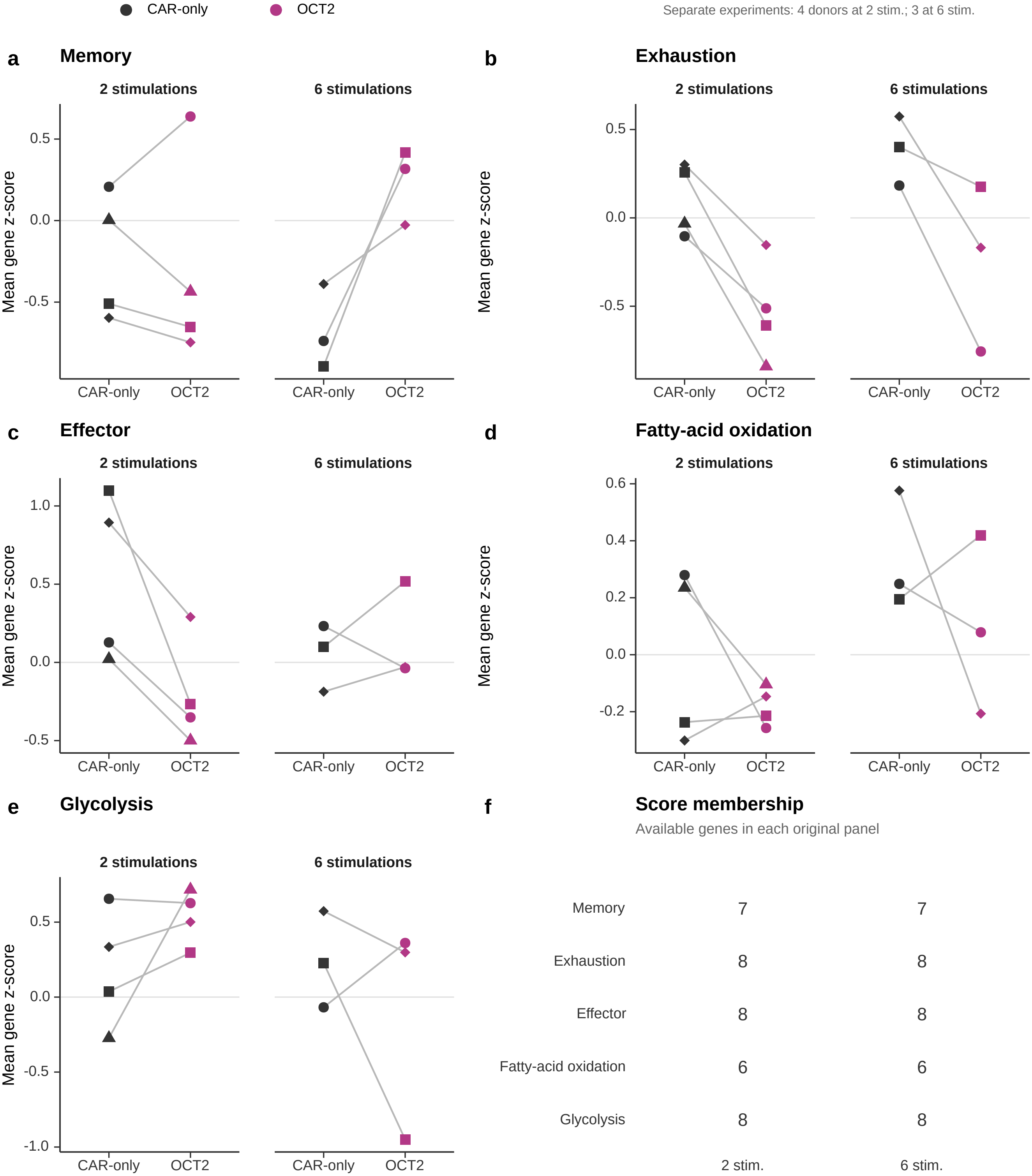


**f** **Score membership**

Available genes in each original panel

| | 2 stim. | 6 stim. |
| --- | --- | --- |
| Memory | 7 | 7 |
| Exhaustion | 8 | 8 |
| Effector | 8 | 8 |
| Fatty-acid oxidation | 6 | 6 |
| Glycolysis | 8 | 8 |

Descriptive transcriptional scores from the original gene panels; not functional assays.

S4.2

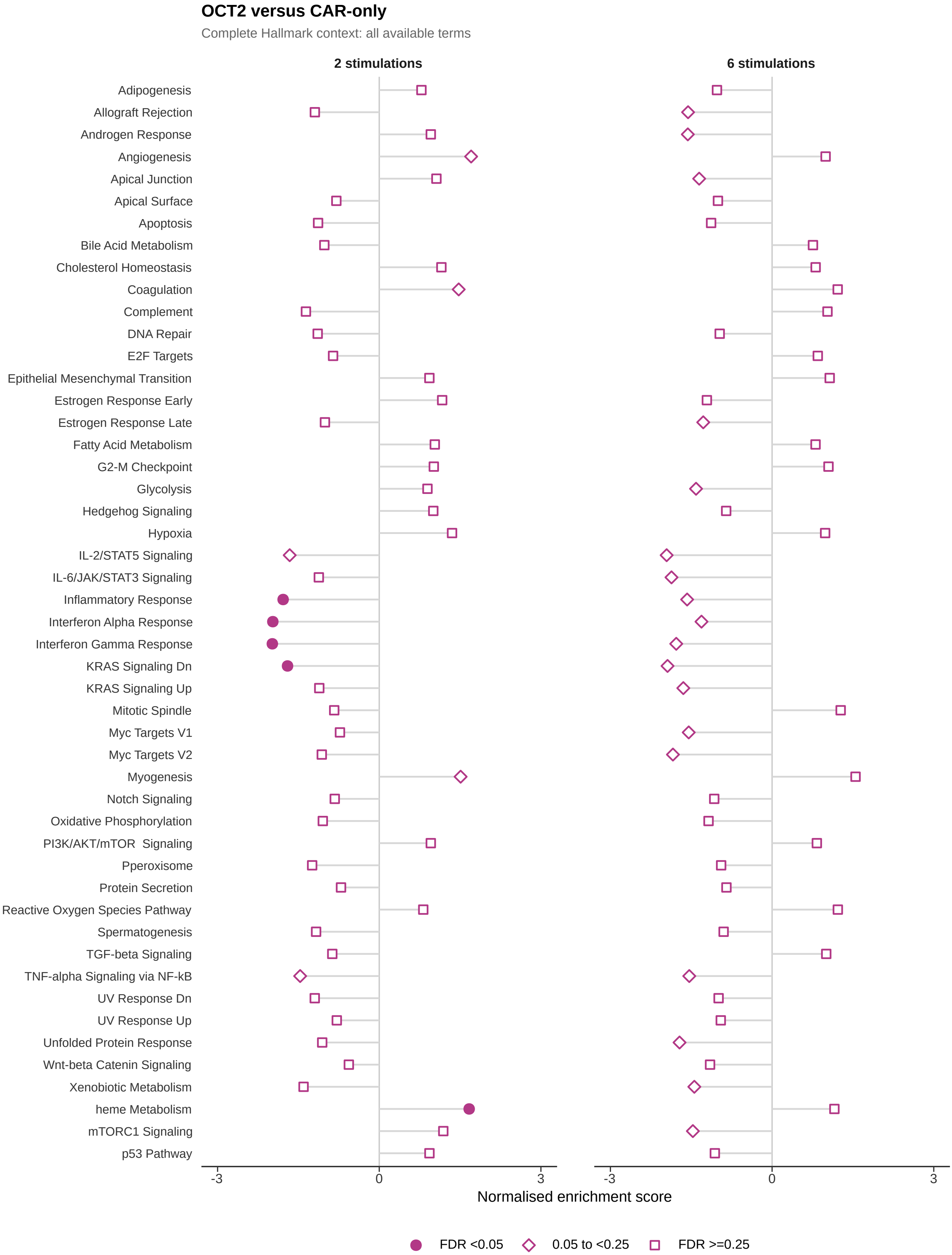

OCT2 versus CAR-only
Complete Hallmark context: all available terms
2 stimulations
6 stimulations
Adipogenesis
Allograft Rejection
Androgen Response
Angiogenesis
Apical Junction
Apical Surface
Apoptosis
Bile Acid Metabolism
Cholesterol Homeostasis
Coagulation
Complement
DNA Repair
E2F Targets
Epithelial Mesenchymal Transition
Estrogen Response Early
Estrogen Response Late
Fatty Acid Metabolism
G2-M Checkpoint
Glycolysis
Hedgehog Signaling
Hypoxia
IL-2/STAT5 Signaling
IL-6/JAK/STAT3 Signaling
Inflammatory Response
Interferon Alpha Response
Interferon Gamma Response
KRAS Signaling Dn
KRAS Signaling Up
Mitotic Spindle
Myc Targets V1
Myc Targets V2
Myogenesis
Notch Signaling
Oxidative Phosphorylation
PI3K/AKT/mTOR  Signaling
Pperoxisome
Protein Secretion
Reactive Oxygen Species Pathway
Spermatogenesis
TGF-beta Signaling
TNF-alpha Signaling via NF-kB
UV Response Dn
UV Response Up
Unfolded Protein Response
Wnt-beta Catenin Signaling
Xenobiotic Metabolism
heme Metabolism
mTORC1 Signaling
p53 Pathway
-3 0 3
-3 0 3
Normalised enrichment score
FDR <0.05
0.05 to <0.25
FDR >=0.25

# S4.3

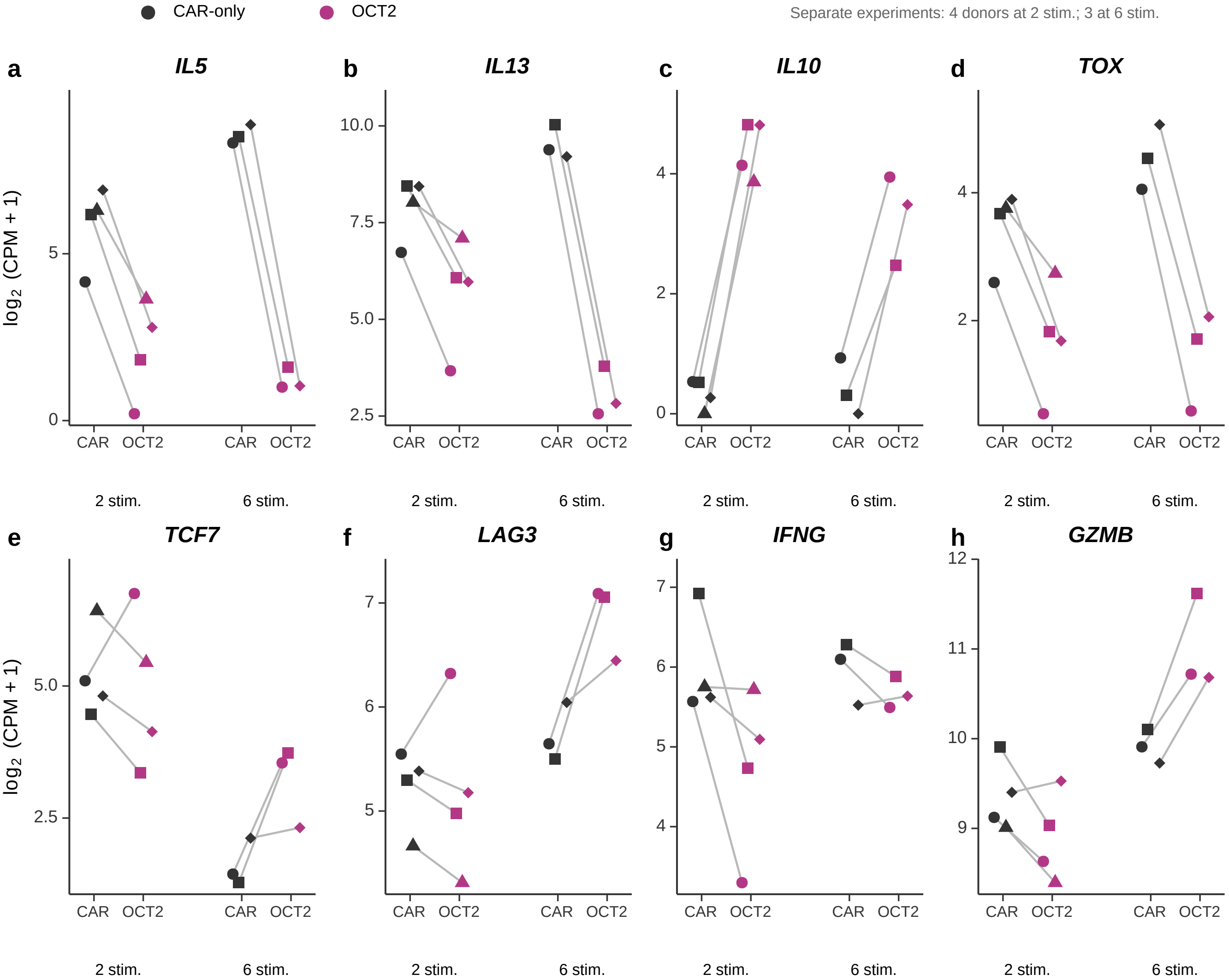

CAR-only
OCT2
Separate experiments: 4 donors at 2 stim.; 3 at 6 stim.
a
IL5
$\log_2$ (CPM + 1)
5
0
CAR OCT2 CAR OCT2
2 stim. 6 stim.
b
IL13
10.0
7.5
5.0
2.5
CAR OCT2 CAR OCT2
2 stim. 6 stim.
c
IL10
4
2
0
CAR OCT2 CAR OCT2
2 stim. 6 stim.
d
TOX
4
2
CAR OCT2 CAR OCT2
2 stim. 6 stim.
e
TCF7
$\log_2$ (CPM + 1)
5.0
2.5
CAR OCT2 CAR OCT2
2 stim. 6 stim.
f
LAG3
7
6
5
CAR OCT2 CAR OCT2
2 stim. 6 stim.
g
IFNG
7
6
5
4
CAR OCT2 CAR OCT2
2 stim. 6 stim.
h
GZMB
12
11
10
9
CAR OCT2 CAR OCT2
2 stim. 6 stim.

# S4.4

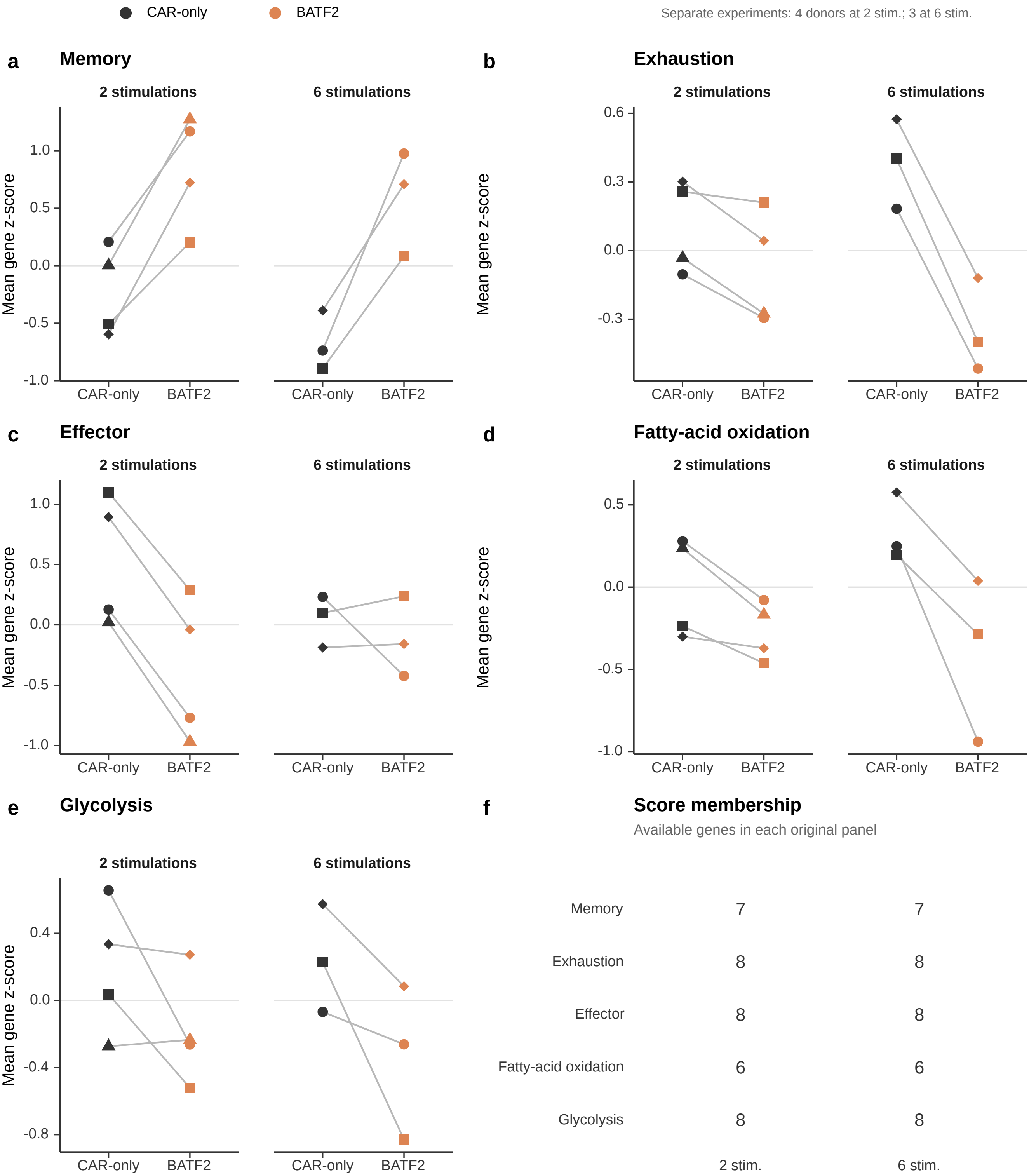


**f** **Score membership**

Available genes in each original panel

| | 2 stim. | 6 stim. |
| --- | --- | --- |
| Memory | 7 | 7 |
| Exhaustion | 8 | 8 |
| Effector | 8 | 8 |
| Fatty-acid oxidation | 6 | 6 |
| Glycolysis | 8 | 8 |

Descriptive transcriptional scores from the original gene panels; not functional assays.

# S4.5

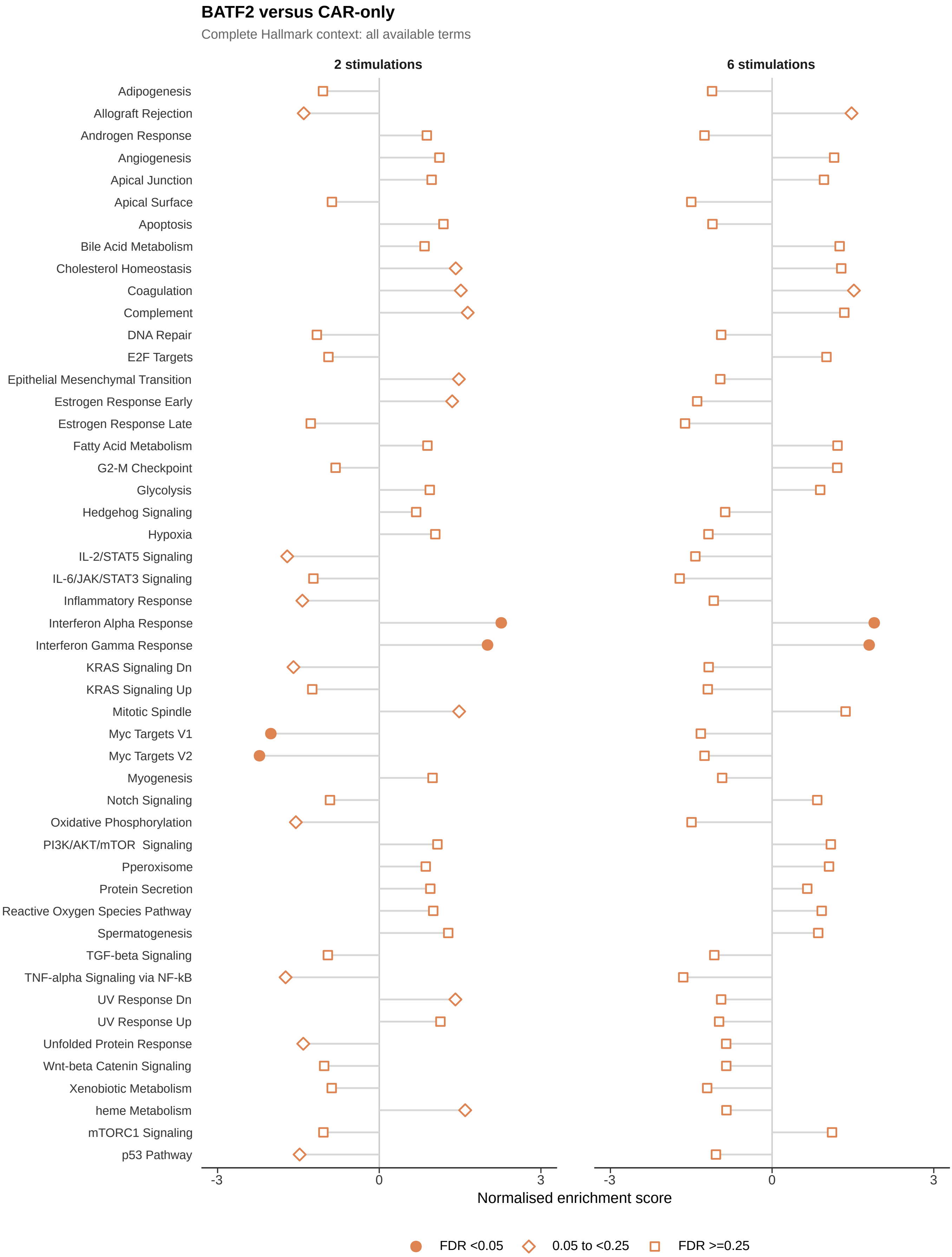

BATF2 versus CAR-only
Complete Hallmark context: all available terms
2 stimulations
6 stimulations
Adipogenesis
Allograft Rejection
Androgen Response
Angiogenesis
Apical Junction
Apical Surface
Apoptosis
Bile Acid Metabolism
Cholesterol Homeostasis
Coagulation
Complement
DNA Repair
E2F Targets
Epithelial Mesenchymal Transition
Estrogen Response Early
Estrogen Response Late
Fatty Acid Metabolism
G2-M Checkpoint
Glycolysis
Hedgehog Signaling
Hypoxia
IL-2/STAT5 Signaling
IL-6/JAK/STAT3 Signaling
Inflammatory Response
Interferon Alpha Response
Interferon Gamma Response
KRAS Signaling Dn
KRAS Signaling Up
Mitotic Spindle
Myc Targets V1
Myc Targets V2
Myogenesis
Notch Signaling
Oxidative Phosphorylation
PI3K/AKT/mTOR  Signaling
Pperoxisome
Protein Secretion
Reactive Oxygen Species Pathway
Spermatogenesis
TGF-beta Signaling
TNF-alpha Signaling via NF-kB
UV Response Dn
UV Response Up
Unfolded Protein Response
Wnt-beta Catenin Signaling
Xenobiotic Metabolism
heme Metabolism
mTORC1 Signaling
p53 Pathway
-3 0 3
-3 0 3
Normalised enrichment score
FDR <0.05
0.05 to <0.25
FDR >=0.25

# S4.6

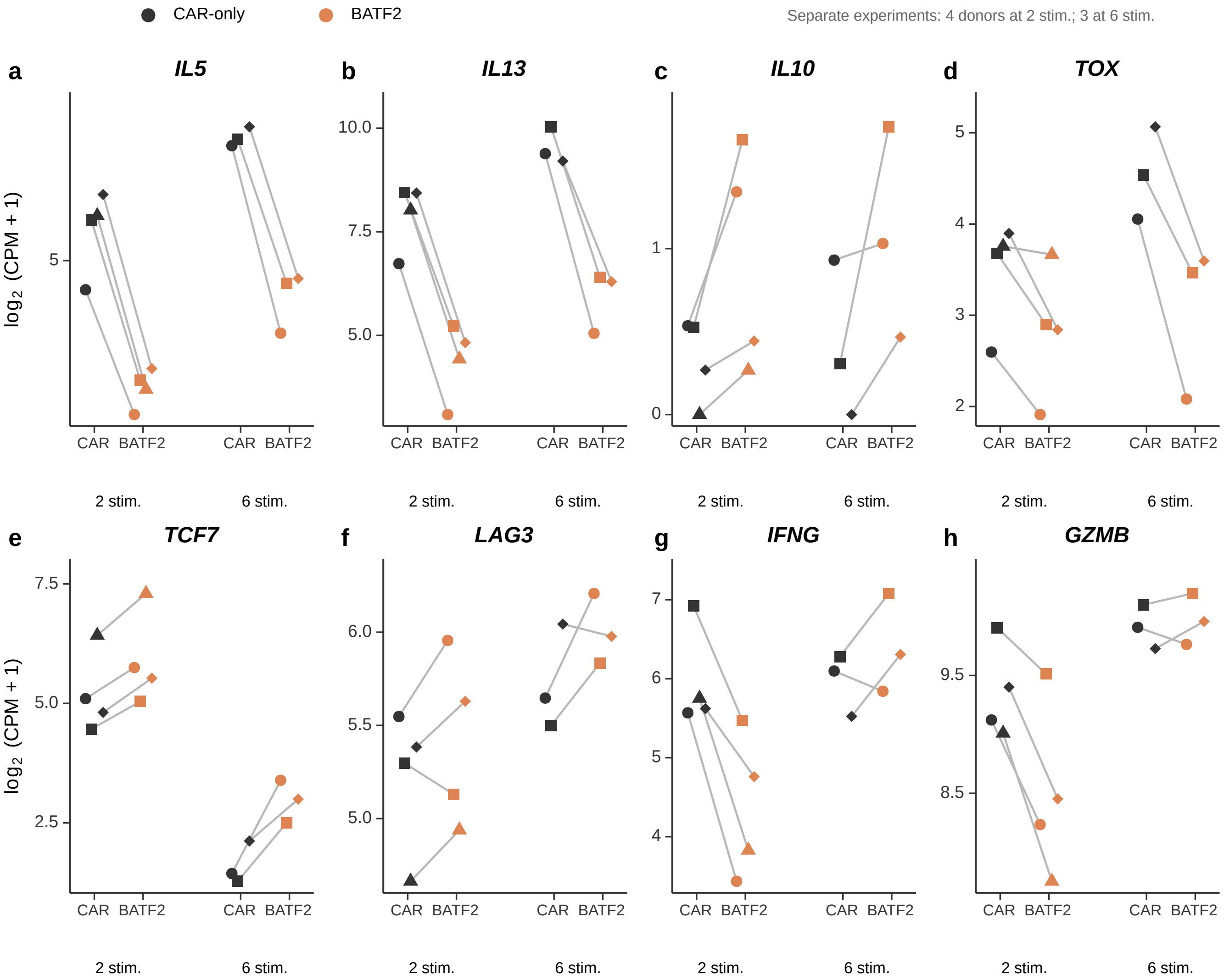

CAR-only
BATF2
Separate experiments: 4 donors at 2 stim.; 3 at 6 stim.
a
IL5
$\log_2$ (CPM + 1)
5
CAR BATF2 CAR BATF2
2 stim. 6 stim.
b
IL13
10.0
7.5
5.0
CAR BATF2 CAR BATF2
2 stim. 6 stim.
c
IL10
1
0
CAR BATF2 CAR BATF2
2 stim. 6 stim.
d
TOX
5
4
3
2
CAR BATF2 CAR BATF2
2 stim. 6 stim.
e
TCF7
$\log_2$ (CPM + 1)
7.5
5.0
2.5
CAR BATF2 CAR BATF2
2 stim. 6 stim.
f
LAG3
6.0
5.5
5.0
CAR BATF2 CAR BATF2
2 stim. 6 stim.
g
IFNG
7
6
5
4
CAR BATF2 CAR BATF2
2 stim. 6 stim.
h
GZMB
9.5
8.5
CAR BATF2 CAR BATF2
2 stim. 6 stim.

# S4.7

#### a Published signatures tested after 2 and 6 stimulations (26 sets, 10 studies)

Rows are ordered by source study. Positive NES indicates enrichment with OCT2. Filled symbols indicate FDR < 0.05.

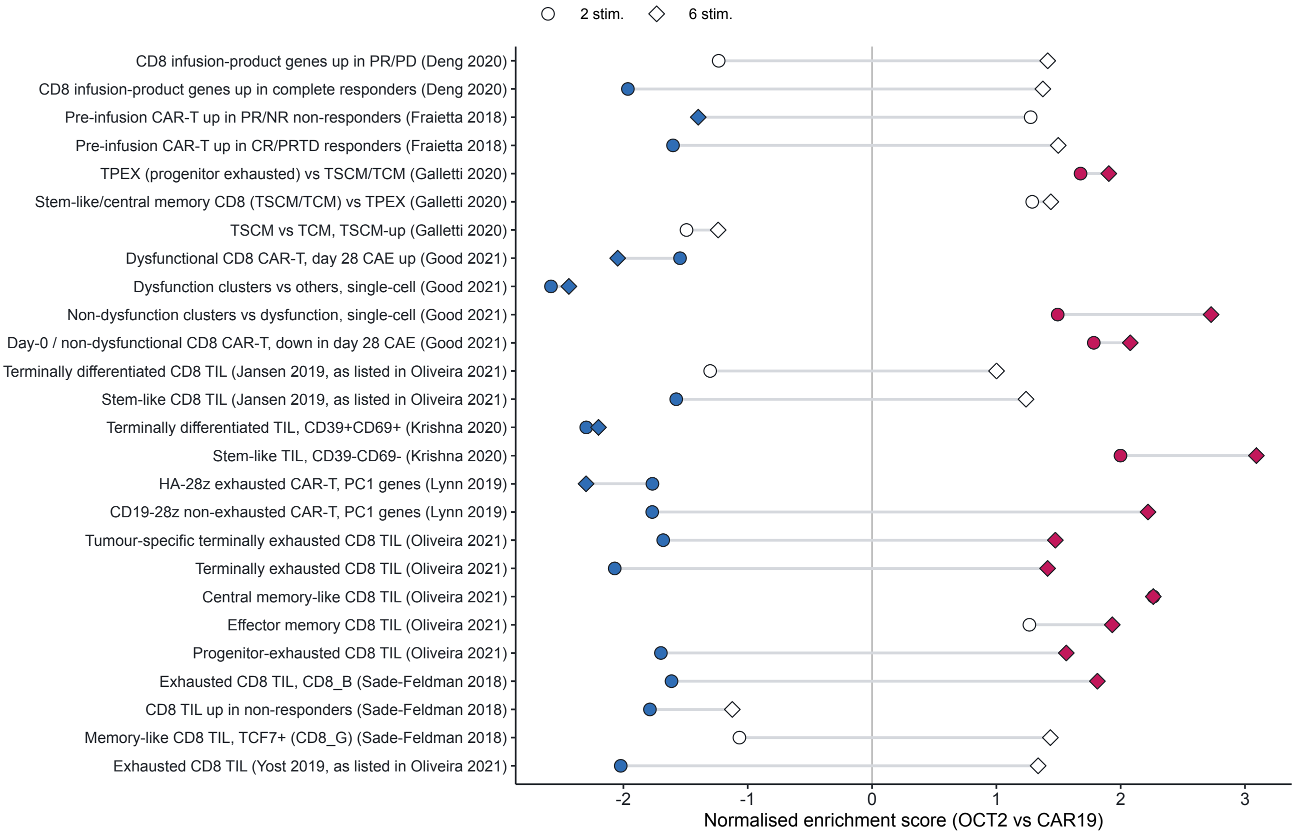


#### b Signature scores in each donor (sets shown in Fig. 4d)

Mean z-score of signature genes; lines join matched donors (4 donors at 2 stim., 3 at 6 stim.)

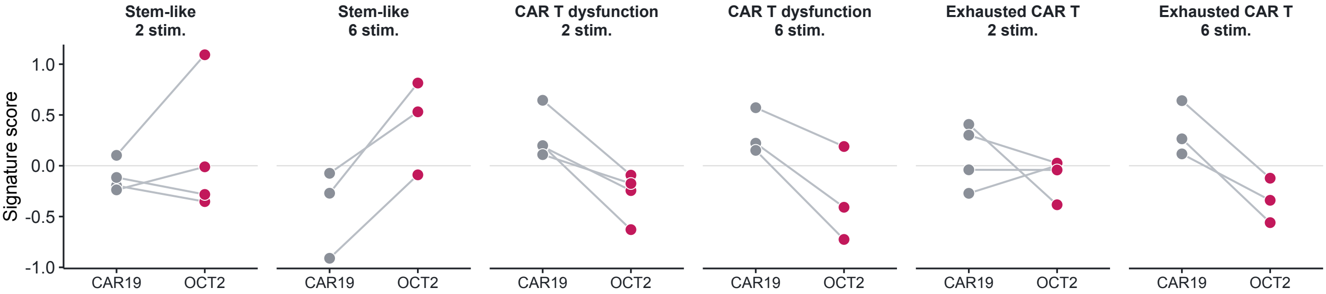


#### c Every donor moves the same way: six marker genes

After 6 stimulations; lines join matched donors; fold change from DESeq2

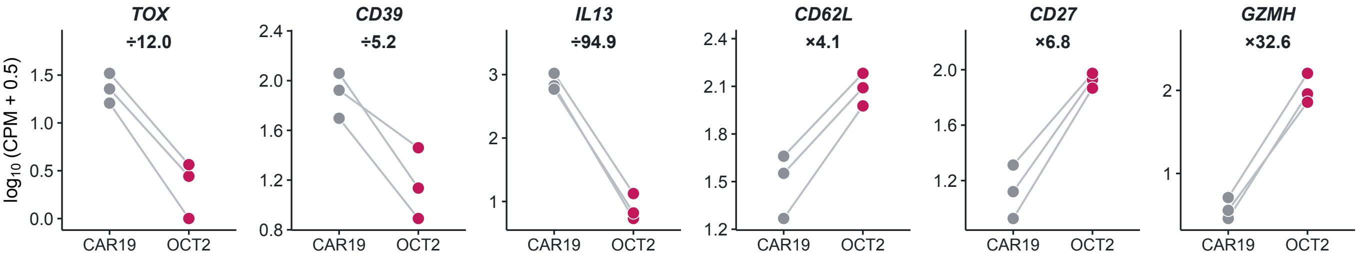

# S4.8

#### Galletti progenitor-exhausted CD8 signature

TPEX versus stem-like / central-memory CD8 · OCT2 vs CAR19 ranked by Wald statistic · ticks mark signature genes

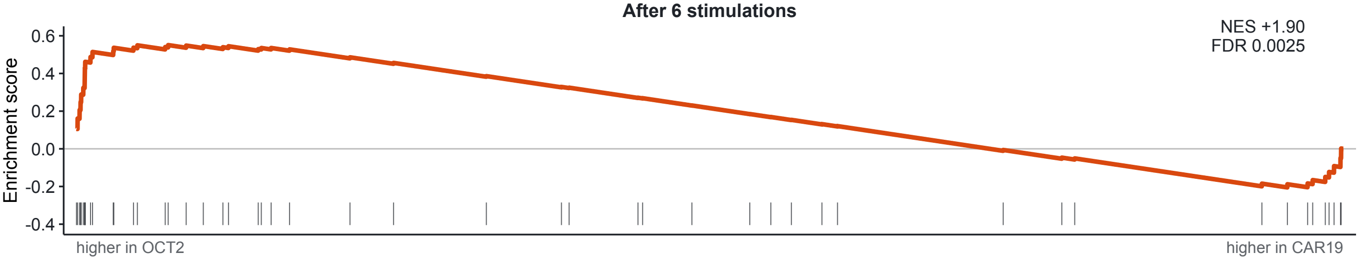

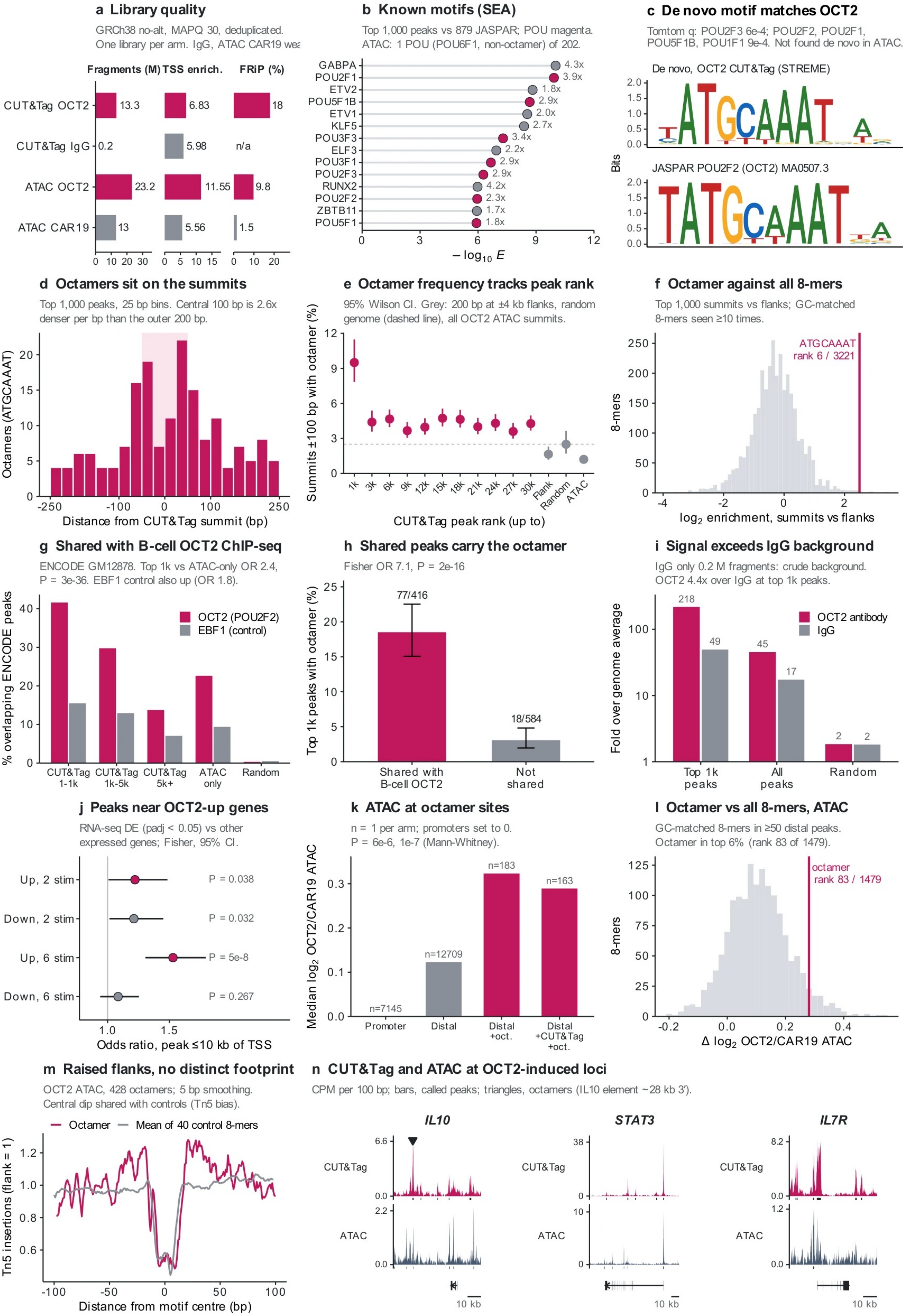

**a Library quality**
GRCh38 no-alt, MAPQ 30, deduplicated.
One library per arm. IgG, ATAC CAR19 wea
Fragments (M) TSS enrich. FRiP (%)
CUT&Tag OCT2 13.3 6.83 18
CUT&Tag IgG 0.2 5.98 n/a
ATAC OCT2 23.2 11.55 9.8
ATAC CAR19 13 5.56 1.5
0 10 20 30
0 5 10 15
0 10 20

**b Known motifs (SEA)**
Top 1,000 peaks vs 879 JASPAR; POU magenta.
ATAC: 1 POU (POU6F1, non-octamer) of 202.
GABPA 4.3x
POU2F1 3.9x
ETV2 1.8x
POU5F1B 2.9x
ETV1 2.0x
KLF5 2.7x
POU3F3 3.4x
ELF3 2.2x
POU3F1 2.9x
POU2F3 2.9x
RUNX2 4.2x
POU2F2 2.3x
ZBTB11 1.7x
POU5F1 1.8x
0 3 6 9 12
$-\log_{10} E$

**c De novo motif matches OCT2**
Tomtom q: POU2F3 6e-4; POU2F2, POU2F1,
POU5F1B, POU1F1 9e-4. Not found de novo in ATAC.
De novo, OCT2 CUT&Tag (STREME)
2.0 1.5 1.0 0.5 0.0
TATGCAAAT A
Bits
JASPAR POU2F2 (OCT2) MA0507.3
2.0 1.5 1.0 0.5 0.0
TATGCAAATTA

**d Octamers sit on the summits**
Top 1,000 peaks, 25 bp bins. Central 100 bp is 2.6x
denser per bp than the outer 200 bp.
Octamers (ATGCAAAT)
0 5 10 15 20
-250 -100 0 100 250
Distance from CUT&Tag summit (bp)

**e Octamer frequency tracks peak rank**
95% Wilson CI. Grey: 200 bp at ±4 kb flanks, random
genome (dashed line), all OCT2 ATAC summits.
Summits ±100 bp with octamer (%)
0 3 6 9 12
1k 3k 6k 9k 12k 15k 18k 21k 24k 27k 30k Flank Random ATAC
CUT&Tag peak rank (up to)

**f Octamer against all 8-mers**
Top 1,000 summits vs flanks; GC-matched
8-mers seen ≥10 times.
8-mers
0 50 100 150 200 250
ATGCAAAT
rank 6 / 3221
-4 -2 0 2
$\log_2$ enrichment, summits vs flanks

**g Shared with B-cell OCT2 ChIP-seq**
ENCODE GM12878. Top 1k vs ATAC-only OR 2.4,
P = 3e-36. EBF1 control also up (OR 1.8).
% overlapping ENCODE peaks
0 10 20 30 40
OCT2 (POU2F2)
EBF1 (control)
CUT&Tag 1-1k
CUT&Tag 1k-5k
CUT&Tag 5k+
ATAC only
Random

**h Shared peaks carry the octamer**
Fisher OR 7.1, P = 2e-16
Top 1k peaks with octamer (%)
0 5 10 15 20 25
77/416
18/584
Shared with B-cell OCT2
Not shared

**i Signal exceeds IgG background**
IgG only 0.2 M fragments: crude background.
OCT2 4.4x over IgG at top 1k peaks.
Fold over genome average
1 10 100
OCT2 antibody
IgG
218 49
45 17
2 2
Top 1k peaks
All peaks
Random

**j Peaks near OCT2-up genes**
RNA-seq DE (padj < 0.05) vs other
expressed genes; Fisher, 95% CI.
Up, 2 stim P = 0.038
Down, 2 stim P = 0.032
Up, 6 stim P = 5e-8
Down, 6 stim P = 0.267
1.0 1.5
Odds ratio, peak ≤10 kb of TSS

**k ATAC at octamer sites**
n = 1 per arm; promoters set to 0.
P = 6e-6, 1e-7 (Mann-Whitney).
Median $\log_2$ OCT2/CAR19 ATAC
0.0 0.1 0.2 0.3
n=7145
n=12709
n=183
n=163
Promoter
Distal
Distal +oct.
Distal +CUT&Tag +oct.

**l Octamer vs all 8-mers, ATAC**
GC-matched 8-mers in ≥50 distal peaks.
Octamer in top 6% (rank 83 of 1479).
8-mers
0 25 50 75 100 125
octamer
rank 83 / 1479
-0.2 0.0 0.2 0.4
$\Delta \log_2$ OCT2/CAR19 ATAC

**m Raised flanks, no distinct footprint**
OCT2 ATAC, 428 octamers; 5 bp smoothing.
Central dip shared with controls (Tn5 bias).
Octamer
Mean of 40 control 8-mers
Tn5 insertions (flank = 1)
0.6 0.8 1.0 1.2
-100 -50 0 50 100
Distance from motif centre (bp)

**n CUT&Tag and ATAC at OCT2-induced loci**
CPM per 100 bp; bars, called peaks; triangles, octamers (IL10 element ~28 kb 3′).
*IL10*
CUT&Tag 6.6 0.0
ATAC 2.2 0.0
10 kb
*STAT3*
CUT&Tag 38 0
ATAC 10 0
10 kb
*IL7R*
CUT&Tag 8.2 0.0
ATAC 1.2 0.0
10 kb

S4.10

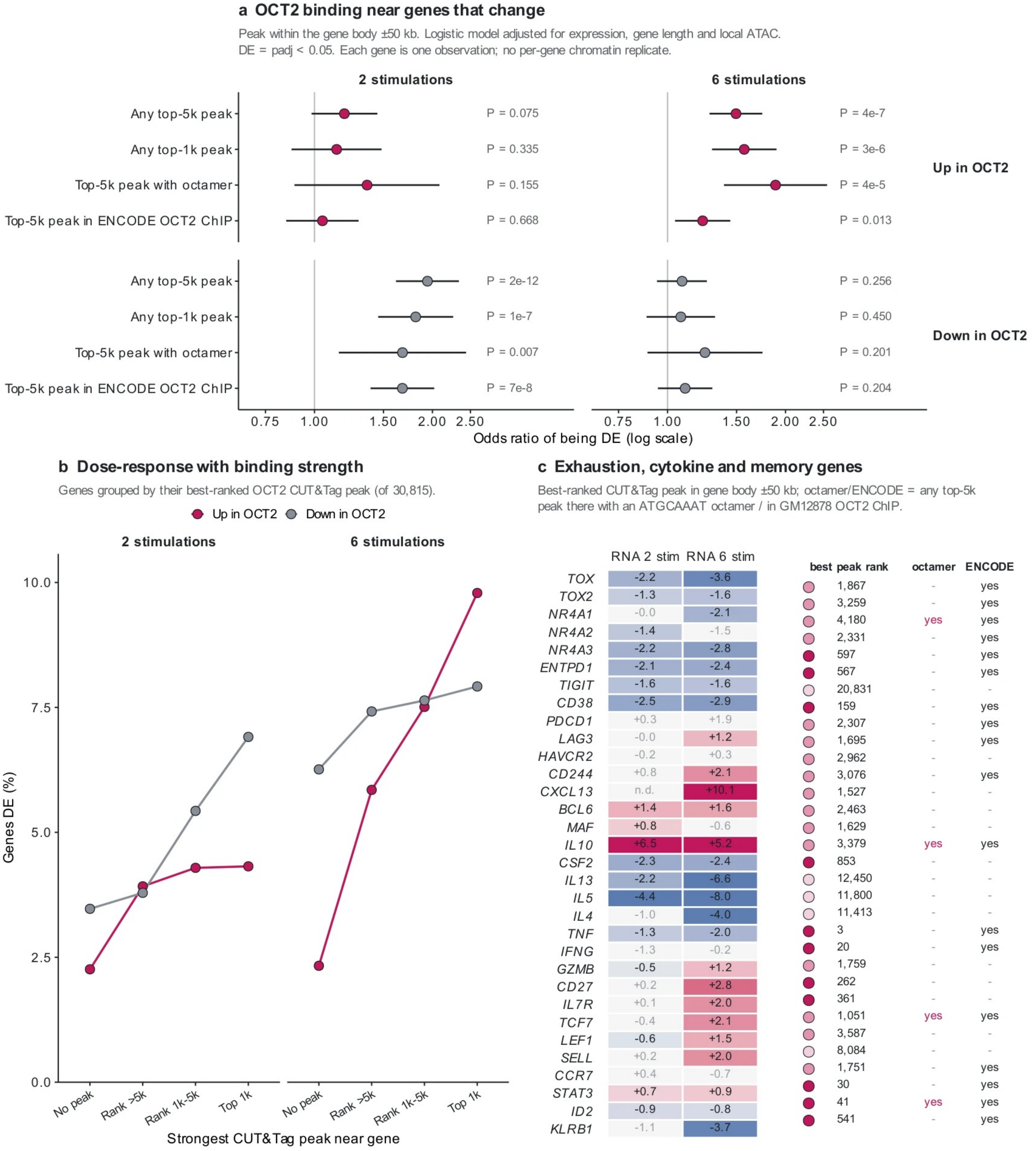



| | RNA 2 stim | RNA 6 stim | best peak rank | octamer | ENCODE |
| --- | --- | --- | --- | --- | --- |
| *TOX* | -2.2 | -3.6 | 1,867 | - | yes |
| *TOX2* | -1.3 | -1.6 | 3,259 | - | yes |
| *NR4A1* | -0.0 | -2.1 | 4,180 | yes | yes |
| *NR4A2* | -1.4 | -1.5 | 2,331 | - | yes |
| *NR4A3* | -2.2 | -2.8 | 597 | - | yes |
| *ENTPD1* | -2.1 | -2.4 | 567 | - | yes |
| *TIGIT* | -1.6 | -1.6 | 20,831 | - | - |
| *CD38* | -2.5 | -2.9 | 159 | - | yes |
| *PDCD1* | +0.3 | +1.9 | 2,307 | - | yes |
| *LAG3* | -0.0 | +1.2 | 1,695 | - | yes |
| *HAVCR2* | -0.2 | +0.3 | 2,962 | - | - |
| *CD244* | +0.8 | +2.1 | 3,076 | - | yes |
| *CXCL13* | n.d. | +10.1 | 1,527 | - | - |
| *BCL6* | +1.4 | +1.6 | 2,463 | - | - |
| *MAF* | +0.8 | -0.6 | 1,629 | - | - |
| *IL10* | +6.5 | +5.2 | 3,379 | yes | yes |
| *CSF2* | -2.3 | -2.4 | 853 | - | - |
| *IL13* | -2.2 | -6.6 | 12,450 | - | - |
| *IL5* | -4.4 | -8.0 | 11,800 | - | - |
| *IL4* | -1.0 | -4.0 | 11,413 | - | - |
| *TNF* | -1.3 | -2.0 | 3 | - | yes |
| *IFNG* | -1.3 | -0.2 | 20 | - | yes |
| *GZMB* | -0.5 | +1.2 | 1,759 | - | - |
| *CD27* | +0.2 | +2.8 | 262 | - | - |
| *IL7R* | +0.1 | +2.0 | 361 | - | - |
| *TCF7* | -0.4 | +2.1 | 1,051 | yes | yes |
| *LEF1* | -0.6 | +1.5 | 3,587 | - | - |
| *SELL* | +0.2 | +2.0 | 8,084 | - | - |
| *CCR7* | +0.4 | -0.7 | 1,751 | - | yes |
| *STAT3* | +0.7 | +0.9 | 30 | - | yes |
| *ID2* | -0.9 | -0.8 | 41 | yes | yes |
| *KLRB1* | -1.1 | -3.7 | 541 | - | yes |

#### d Named exhaustion, cytokine and memory genes

Chosen by biology before looking at the peaks; shown whether bound or not.
Tracks: CPM per 100 bp. CUT&Tag OCT2 and IgG share a scale (max printed); each ATAC track is scaled to its own max because ATAC CAR19 failed QC (FRiP 1.5%).
Ticks: CUT&Tag peaks ranked in the top 5k (dark = top 1k); triangles: octamers within ±250 bp of a peak summit. RNA: log2FC OCT2 vs CAR19 at 2 / 6 stimulations, * padj < 0.05. x axis Mb.
Reads realigned to the GRCh38 primary assembly without alt/patch contigs (bowtie2); this recovers PDCD1, the MHC (TNF, LTA, HLA class II), ID3 and THEMIS, which had no reads before.
TNF/LTA: the #3 peak lies about 45 kb from TNF in the neighbouring MHC class III genes (31.62 Mb), so it may not regulate TNF; the closest peaks to TNF itself are weak.

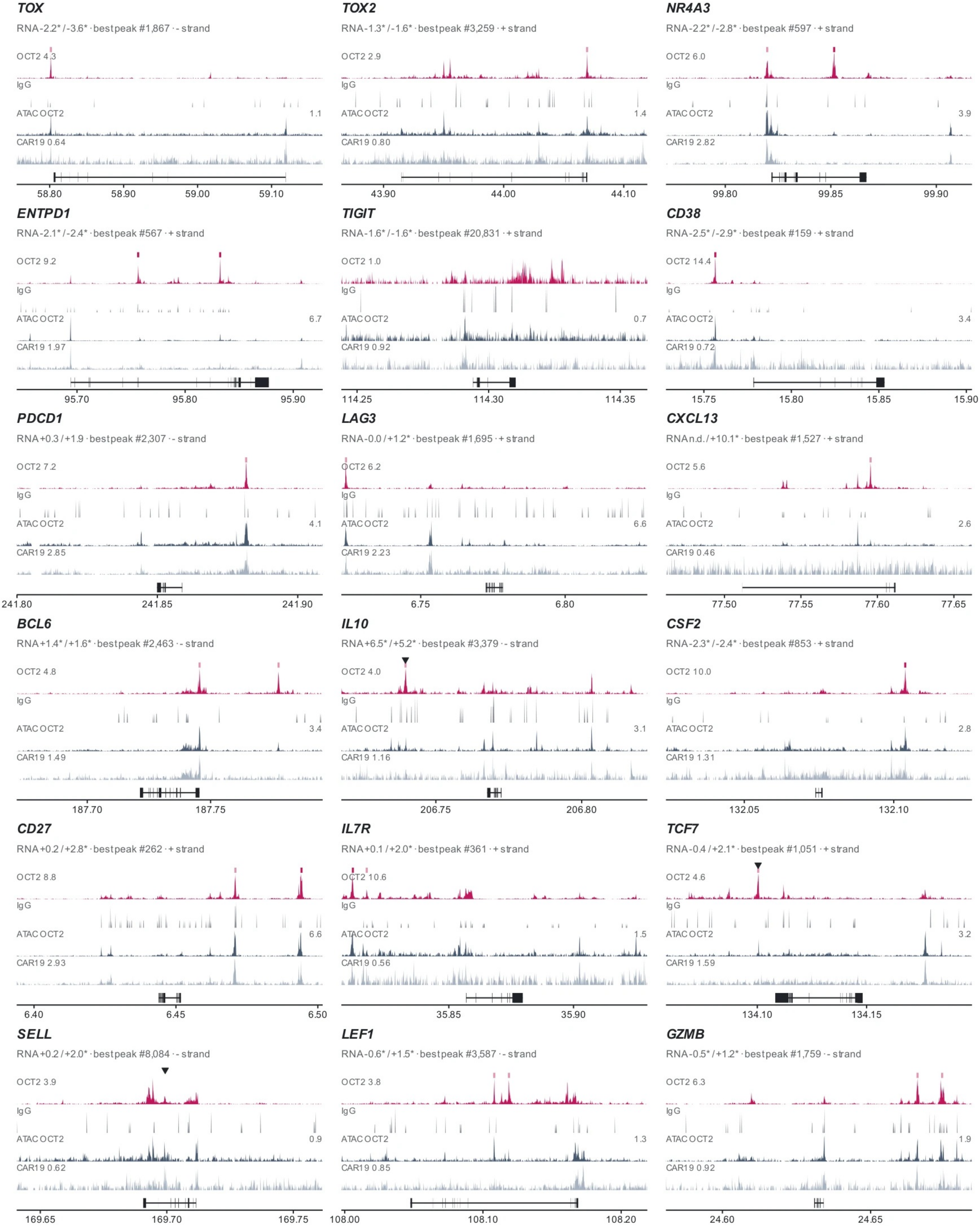

#### e The 18 DE genes with the strongest OCT2 peaks

Rule: DE at either time point (padj < 0.05, |log2FC| > 1), ranked by best CUT&Tag peak in gene body ±50 kb.
Tracks: CPM per 100 bp. CUT&Tag OCT2 and IgG share a scale (max printed); each ATAC track is scaled to its own max because ATAC CAR19 failed QC (FRiP 1.5%).
Ticks: CUT&Tag peaks ranked in the top 5k (dark = top 1k); triangles: octamers within ±250 bp of a peak summit. RNA: log2FC OCT2 vs CAR19 at 2 / 6 stimulations, * padj < 0.05. x axis Mb.
Reads realigned to the GRCh38 primary assembly without alt/patch contigs (bowtie2); this recovers PDCD1, the MHC (TNF, LTA, HLA class II), ID3 and THEMIS, which had no reads before.
TNF/LTA: the #3 peak lies about 45 kb from TNF in the neighbouring MHC class III genes (31.62 Mb), so it may not regulate TNF; the closest peaks to TNF itself are weak.

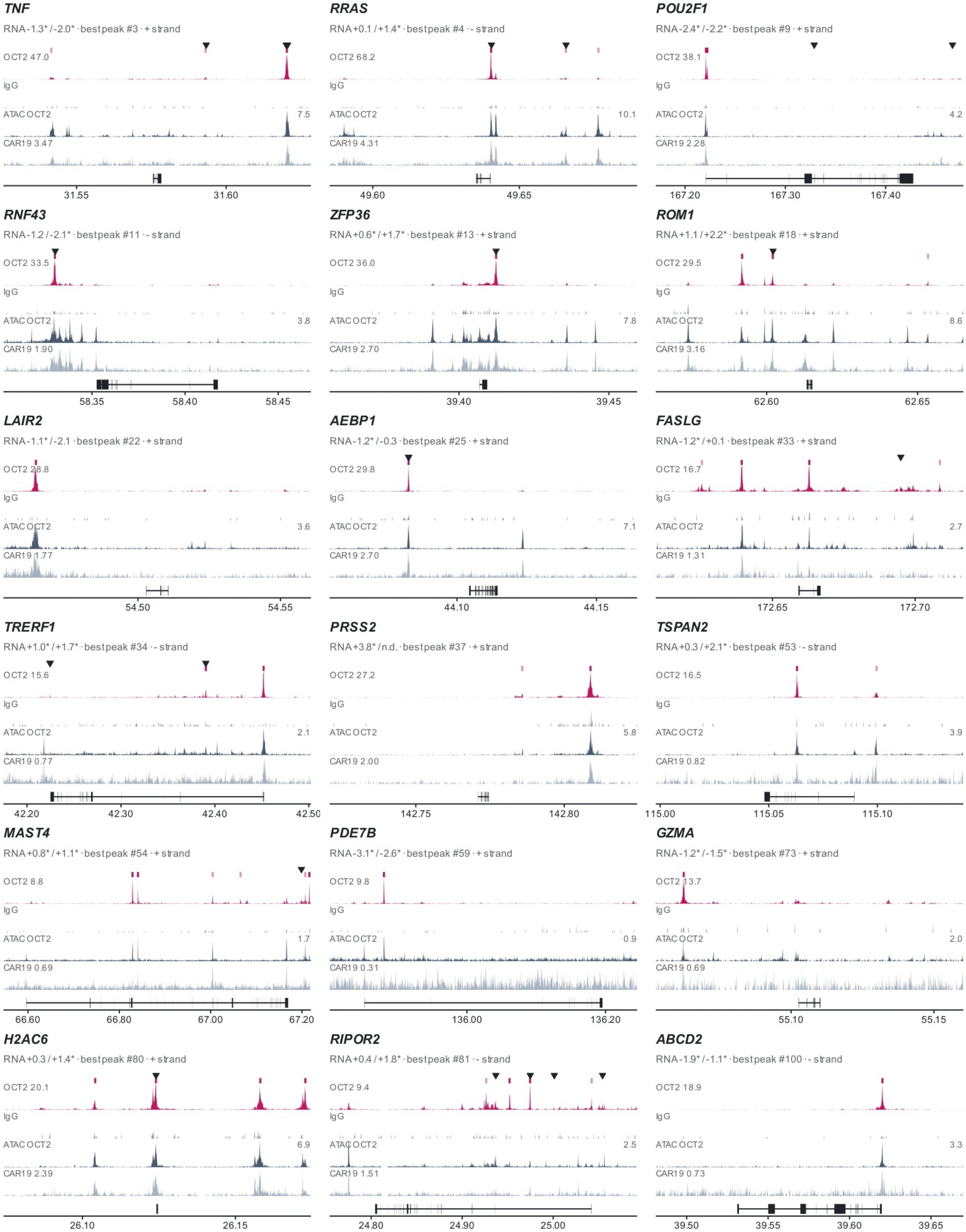

#### S4.13 | OCT2 effects after 2 and 6 stimulations

Spearman $\rho = 0.53$ · 11,759 genes tested in both contrasts

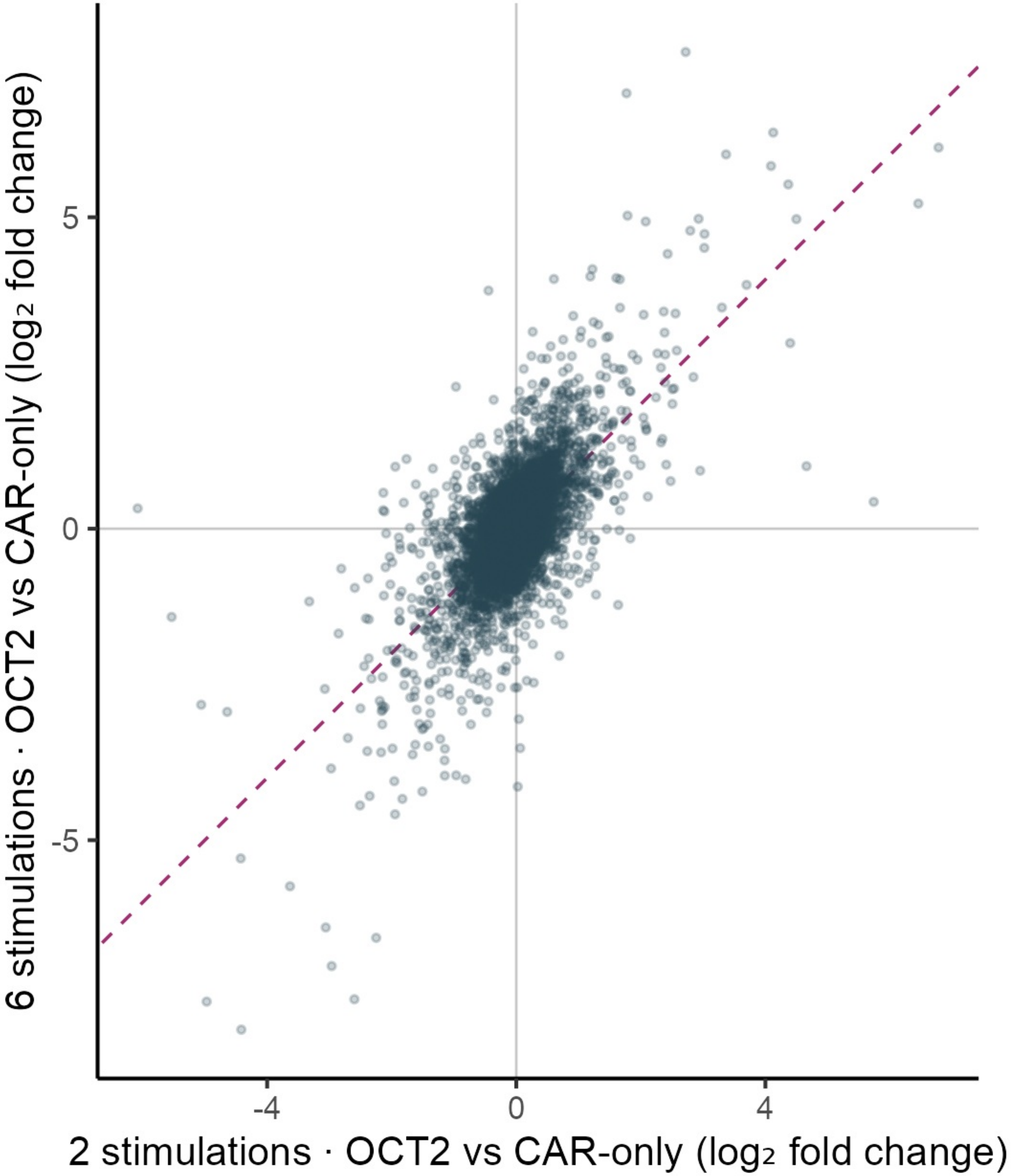

# S4.14

**Supplementary Figure S4, new panel (moved from main Figure 4f)**

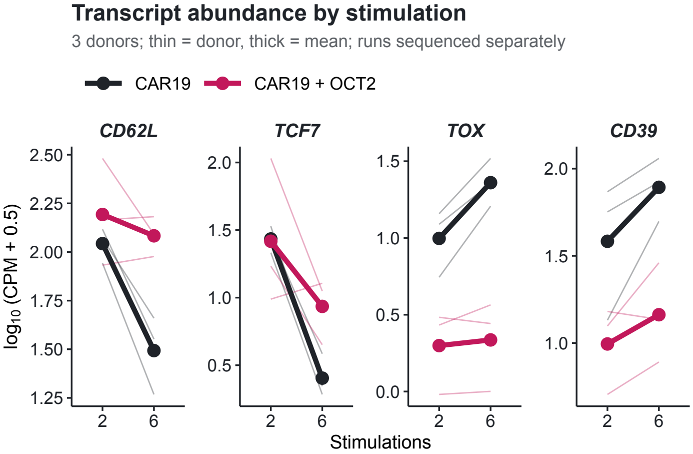

### S4.15 RNA-seq PCA (1/2)

**RNA-seq PCA — 2 stimulations**

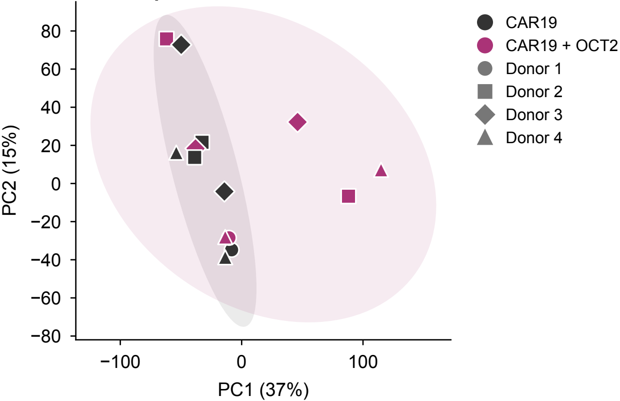

### S4.15 RNA-seq PCA (2/2)

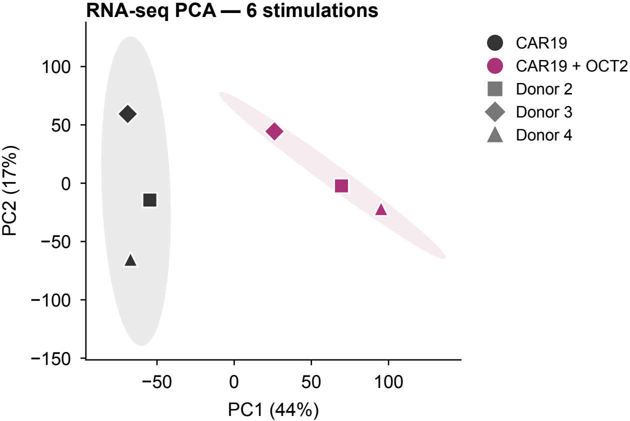

**Fig. S5. Clinical cohort and follow-up sensitivity analyses.**

S5a.1, Sample timing and patient-level estimates. a, CARPALL per-patient OCT2 program score differences (Cohen's d, re-detected minus other clonotypes), with event counts in parentheses. Filled symbols denote infusion products and open symbols denote post-infusion scoring samples. b, Clone-size-adjusted odds ratios per standard deviation of the OCT2 score for product, post-infusion, and pooled CARPALL samples. d, Single-patient estimates from post-infusion scoring samples with follow-up over years. Intervals show 95% CIs.

S5a.2, Odds ratios and 95% CIs per standard deviation of the OCT2, generic memory, and FOXO1 scores for alternative detection windows. Empty rows denote windows with insufficient events to estimate an association.

S5b, OCT2 program score differences by apheresis subset in the CHOP cohort (33 with B-cell aplasia lasting at least 6 months, 27 with earlier B-cell recovery). Points show Cohen's d and intervals show bootstrap 95% CIs. The plate shows nominal bootstrap and available matched-set P values. Subset comparisons are exploratory.

### S5a.1 Product sampling and patient-level analyses

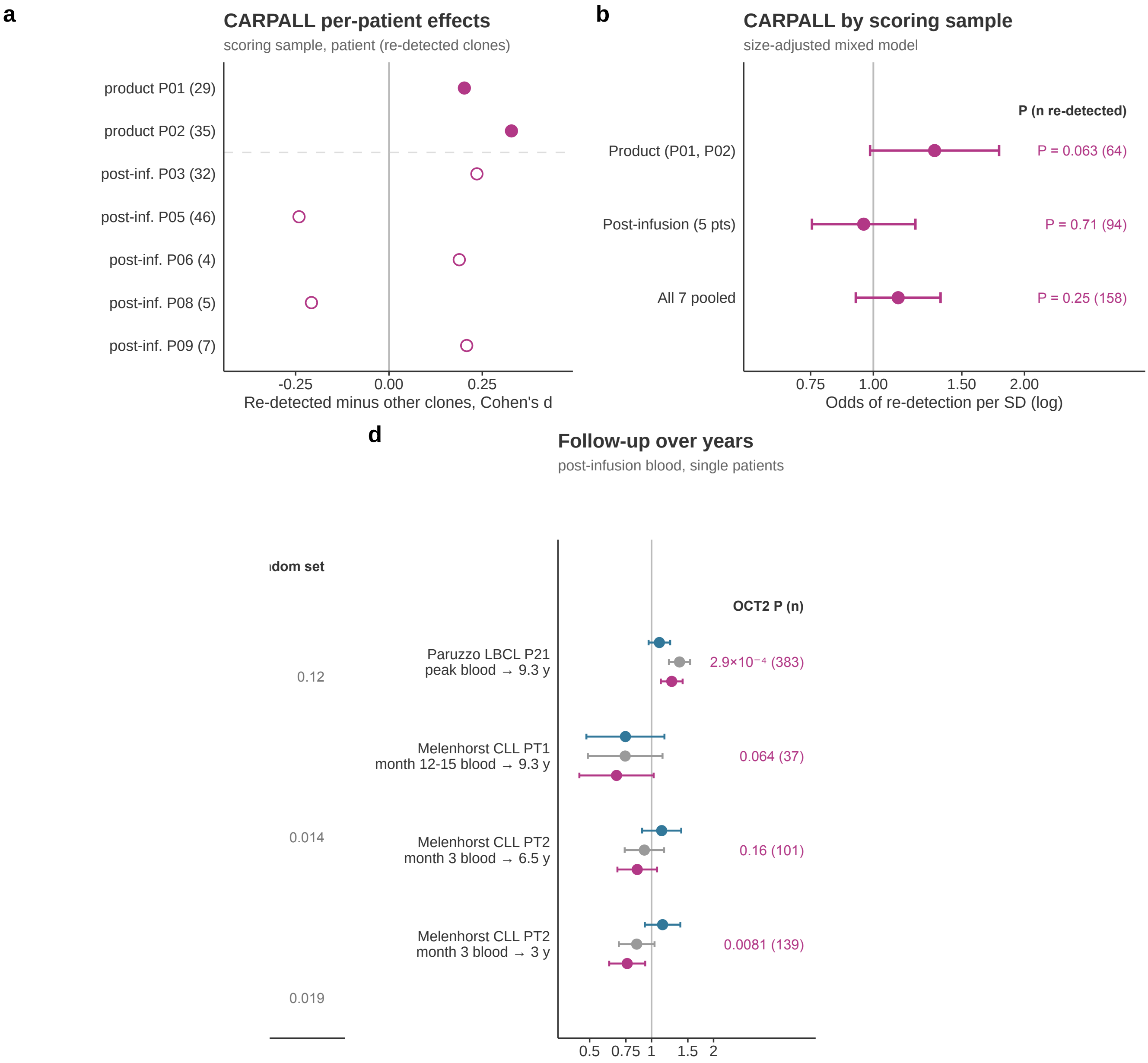

### S5a.2 Follow-up windows

**a**

**Clone re-detection across follow-up windows**

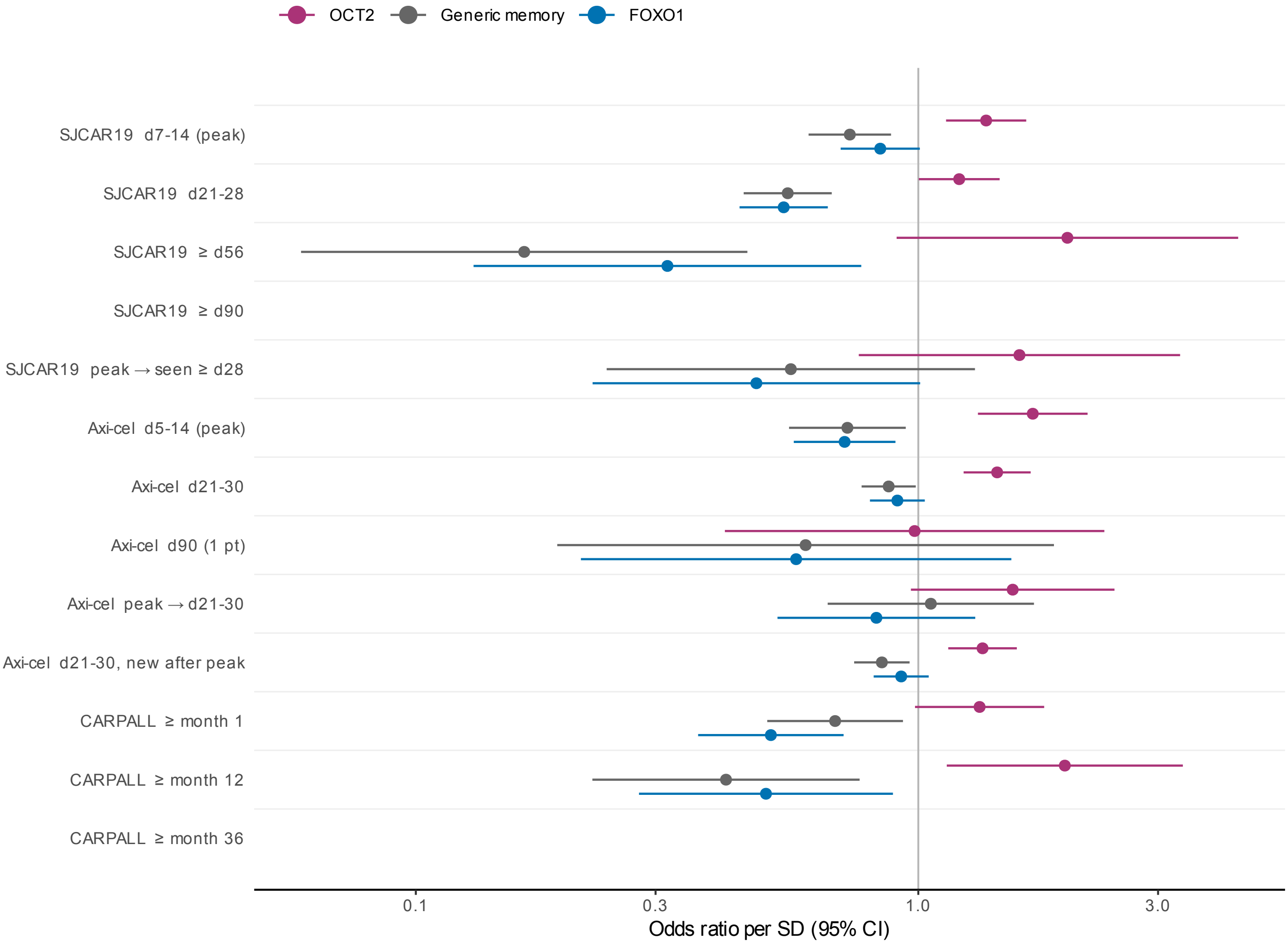

### S5b CHOP apheresis

**b**

#### CHOP apheresis subsets

B-cell aplasia lasting ≥6 months (33 patients) vs earlier recovery (27 patients)

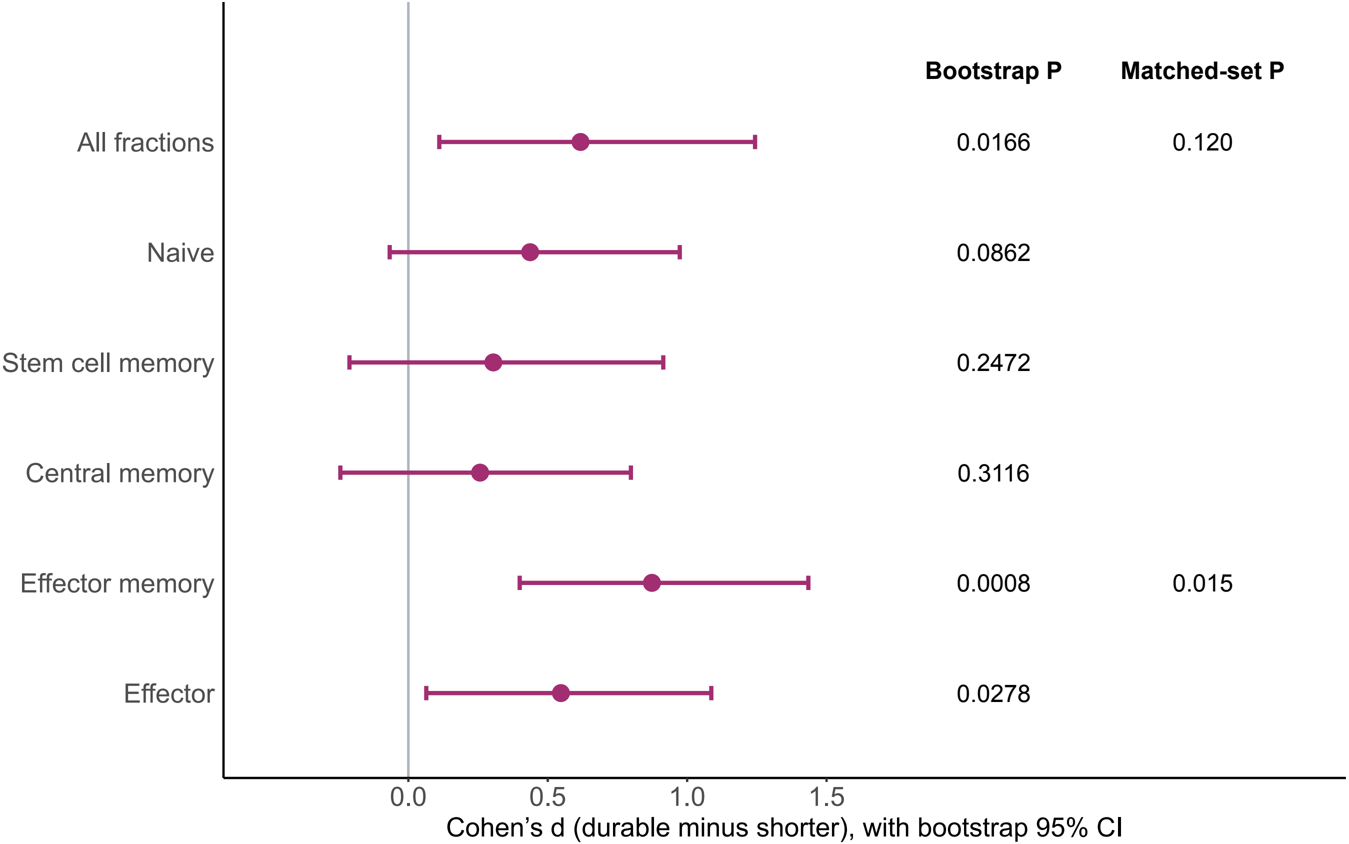


Subset comparisons are exploratory. P values are nominal.
